# Recalibrating expectations for GWAS and genomic prediction of heat tolerance in corals

**DOI:** 10.64898/2026.12.13.773648

**Authors:** Hugo Denis, Gaël Lecellier, Melissa S. Naugle, Lorenzo V. Bertola, Kathryn E. Kemper, Line K. Bay, Magali Boussion, Olivier Chateau, Annie S. Guillaume, Clarisse Majorel, Véronique J.L. Mocellin, Ombeline Sue, Cynthia Riginos, Véronique Berteaux-Lecellier, Emily J. Howells

## Abstract

Recurrent marine heatwaves have driven severe declines in coral populations, sparking interest in the genetic basis of heat-adaptive traits. Yet, the discovery of causal variants and genomic prediction of heat tolerance remain limited by scarce large-scale genotype-phenotype datasets. Here, we combine genome-wide association studies (GWAS) of heat tolerance phenotypes measured through *ex situ* controlled assays and *in situ* observations during a natural marine heatwave, with genotype-environment associations (GEAs) with reef thermal histories, across ∼1,000 *Acropora* cf. s*pathulata* colonies from four western Pacific populations. Despite large sample sizes for a non-model organism, we detect few significant GWAS signals, indicating an absence of large-effect variants and a polygenic basis of heat tolerance. Yet, several intragenic variants show concordant associations with heat tolerance traits and reef thermal histories, representing promising candidates for functional validation. Across populations, heat-adaptation signals are largely non-parallel, suggesting limited marker transferability. The polygenic architectures and large effective population sizes (*N_e_*) limit genomic prediction accuracy, although prioritising GEA candidates improves bleaching prediction in the wild. In broadcast spawners with large populations, sample sizes of tens to hundreds of thousands and functional variant prioritisation will thus be necessary to realise the promise of genomic prediction for coral conservation and restoration.

## Introduction

Coral reefs are experiencing a global crisis due to mass bleaching and mortality of reef-building corals caused by intense and frequent marine heatwaves^1^. The impacts of these events have led to the functional extinction of certain coral populations^2^ and placed several species at risk of global extinction^3,4^. Increases in the upper thermal limits of coral species and populations through natural selection of tolerant individuals are thus critical for their future persistence^5,6^. However, where and how fast this adaptation can occur remains largely unknown due to our limited understanding of the genetic underpinnings of heat-adaptive traits in corals^7^.

There is considerable standing phenotypic variation in heat tolerance traits (e.g., resistance to bleaching and survival) among and within coral populations^8^, and quantitative genetic studies have shown that these traits are partly heritable^9–11^. Phenotypic variation occurs across distinct thermal environments^12^ as well as among individuals from the same microhabitat^13^. Consequently, local selection and interbreeding of tolerant individuals could foster evolutionary adaptation to climate warming, and the dispersal of heat-adapted offspring may benefit heat-sensitive populations facing demographic collapse (i.e., evolutionary rescue)^14^. Many conservation and restoration strategies are under development to preserve and enhance this natural adaptive potential^15–18^. Yet, for these approaches to be effective, it is essential to know the distribution and evolvability of heat-adaptive traits, which depend on their genetic architecture including the number, genomic distribution, and effect sizes of the contributing genetic variants^7^.

Previous studies have shown that coral heat tolerance traits are polygenic, meaning that they are controlled by numerous genetic variants each exerting a small effect^19–21^. The polygenic nature of these traits may benefit corals by enabling rapid adaptation through adaptive tracking, whereby small allele frequency shifts occur across many loci in response to rising temperatures^22,23^. However, the small effect sizes of causal variants complicate the detection of genes and molecular pathways underlying heat adaptation, requiring large sample sizes to achieve sufficient statistical power^21^. The large effective population sizes of many broadcast-spawning corals^24^ also pose an additional challenge by reducing linkage disequilibrium (LD), the non-random association of alleles at different loci due to limited recombination. Reduced LD decreases the correlation between genotyped markers and nearby causal variants, necessitating high marker density along the genome to detect these variants^25,26^. Various methods based on genome-wide molecular information are increasingly used in corals, including genome-wide association studies (GWAS) and genotype-by-environment association studies (GEAs)^27^. These approaches identify candidate loci involved in heat tolerance by testing for statistical associations between genotypes and phenotypes (GWAS)^25^, and between allele frequencies and thermal gradients (GEAs)^28^ across thousands to millions of loci throughout the genome. Although they hold great promise, GWAS and GEA application in corals are still emerging, with studies to date applying these approaches separately and often being constrained by limited genomic resolution, geographic coverage, or sample size^27^. In addition, functional roles of candidate loci are rarely validated, which restricts their use as biomarkers to identify individuals and populations with elevated tolerance (but see^29^). Combining GWAS and GEAs could help address these limitations by providing stronger support for the role of genetic variants in heat adaptation, for instance if alleles associated with higher heat tolerance are also more frequent in warmer reef environments. ^28,30^.

Given the limited attainable sample sizes in coral studies, detected markers of heat adaptation are likely biased toward loci with the largest effects, which may account for only a small fraction of the heritable genetic variance underlying heat tolerance^21,31^. Genomic prediction provides an alternative to identify corals with greater adaptive potential to future warming by incorporating effect sizes across all loci tagged by common single nucleotide polymorphisms (SNPs), thereby bypassing the issue of significance thresholds^32,33^. These models can also assess whether prioritizing GWAS- or GEA-identified loci improves prediction of heat tolerance, providing further evidence of their potential functional relevance^34,35^. Only two genomic prediction studies of heat tolerance in corals have been conducted to date, both with limited samples sizes (*n* = 170–210)^21,31^. Further assessment is thus needed to determine the predictive accuracy that can realistically be achieved, and its potential to advance coral conservation and restoration efforts.

Beyond predictive accuracy, the transferability of biomarkers and genomic prediction models across conservation and restoration contexts will depend on the extent to which the genetic architecture of heat tolerance traits is conserved among coral populations and species. While several molecular functions and pathways involved in heat-stress response have been identified across multiple independent studies^27,36^, the diversity of methods and omics data prevents testing whether they rely on shared genomic variation. The repeatability of adaptation across the tree of life is highly variable and depends on many factors including demographic history, pleiotropy, functional redundancy, and epistasis^30,37–39^. Therefore, testing for repeated selection across populations could reveal key genomic regions involved in heat adaptation, and/or clarify the prevalence of parallel adaptation in corals^40^. Finally, a wide range of traits, metrics and types of heat stress assays have been used to quantify coral heat tolerance^41^, yet it remains unclear which of these capture heritable variation relevant to long-term evolutionary adaptation^42,43^. Understanding the applicability of markers associated with heat tolerance in specific assays therefore requires investigating whether adaptive genetic variation is conserved across different intensities and durations of thermal stress.

Here, we use a comprehensive whole genome resequencing dataset from *Acropora* cf*. spathulata*, a common broadcast-spawning reef-building coral from the western Pacific, to identify genetic architectures underlying heat tolerance traits and local adaptation to variable thermal exposures. *A.* cf. *spathulata* is a branching, fast-growing species with a shallow depth distribution making it vulnerable to high temperature and light exposure during marine heatwaves and therefore a useful model for investigating coral evolutionary adaptation to climate warming. Applying association studies and genomic prediction models, we investigate the repeatability of these genetic architectures across populations and types of heat-stress, and evaluate the potential of genomic prediction to identify heat tolerant individuals in reef-building corals (Figure 1).

**Figure 1.**
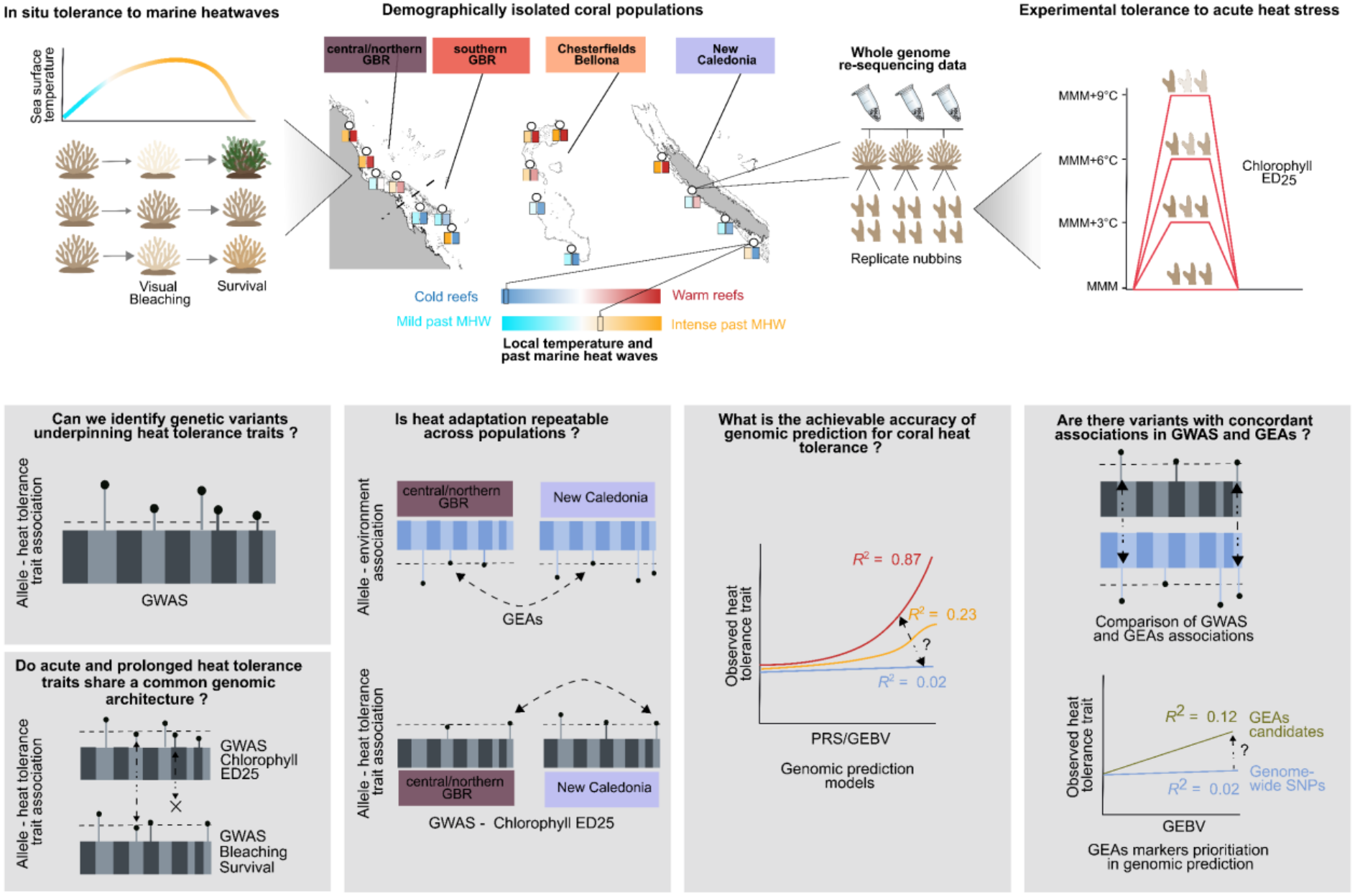
Summary of experimental design, datasets and analyses to investigate the genetic architecture of heat tolerance traits in the reef-building coral *Acropora* cf. *spathulata* from the south-western Pacific. Whole-genome resequencing data were obtained from 981 unique colony genotypes sampled across 29 reef sites representing four distinct populations: the central/northern Great Barrier Reef (GBR), the southern GBR, the Chesterfields-Bellona reefs (CB) and New Caledonia (NC). Chlorophyll retention traits were measured during standardized acute heat stress assays (*n* = 770 individual colonies) in the two GBR populations and NC, while visual bleaching and survival were recorded during a natural marine heatwave event in the central/northern GBR (*n* = 211). These phenotypes were used in genome-wide association studies (GWAS) to investigate the genomic basis of heat tolerance under acute and prolonged heat stress, respectively. Satellite-derived long-term thermal predictors were estimated for each sampling site and used as proxies for local thermal conditions and marine heatwaves history to conduct genotype-by-environment association analyses (GEAs). Conceptual Manhattan plots illustrate how complementary GWAS and GEAs were used to investigate the genetic architecture and repeatability of heat adaptation across populations and types of thermal stress. Dots represent hypothetical loci exceeding the genome-wide significance threshold. Conceptual accuracy plot show how different approaches were used to evaluate the potential of genomic prediction to identify heat tolerant individuals in reef-building corals.

## Results and Discussion

### Genomic data processing and population structure

Using whole genome re-sequencing data from 1,124 coral colonies sampled across 29 reefs, our previous work identified four genetically and geographically distinct *A.* cf. *spathulata* populations across the central/northern Great Barrier Reef (GBR), the southern GBR, New Caledonia (NC) and Chesterfields-Bellona (CB)^44^. These populations span 10° of latitude and 20° of longitude, and diverse environmental conditions, notably across shelf positions (Figure 2A,B). Using these genomic data, we also characterized microalgal symbiont diversity associated with each coral colony, allowing us to account for any influence of symbiont composition on heat tolerance in GWAS (Figure 2B). After filtering each population’s genomic dataset independently, removing low-quality samples, mis-identified taxa, clones and related individuals, we obtained SNPs for 981 unique colony genotypes. Following imputation and MAF/genotype-frequency filtering, 2,070,076–3,784,696 high-quality SNPs were retrieved per population (∼11× coverage, Supplementary Table 1). We then used these datasets to investigate population genetic structure patterns along the genome and the genetic architecture of heat tolerance traits within each population.

**Figure 2.**
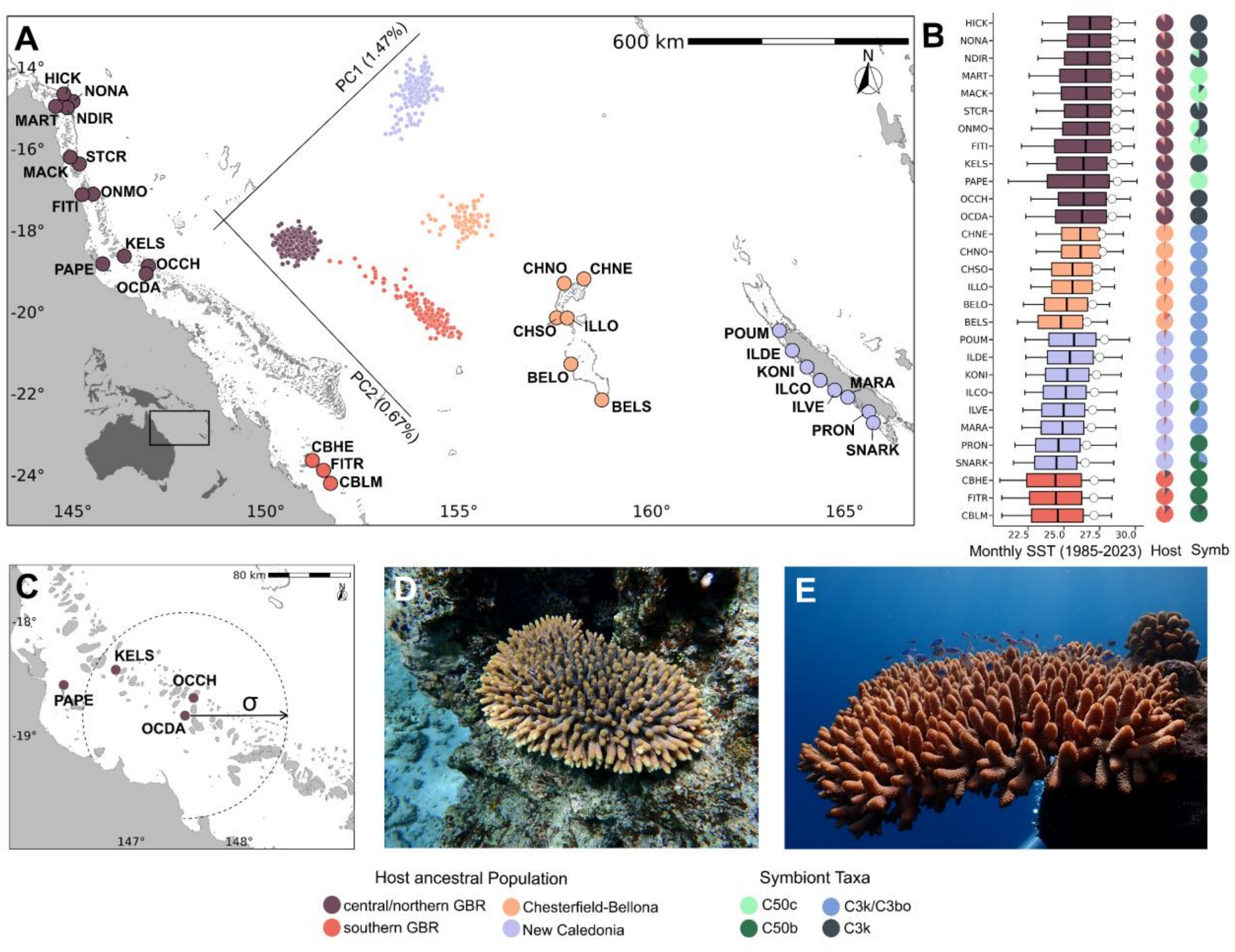
Sampling sites, host population structure, reef environmental conditions and algal symbioses in the reef-building coral *Acropora* cf. *spathulata* from the south-western Pacific. (A) Map of the study area with dots representing sampling sites, coloured by major host populations delineated from genomic clusters in the global principal component analysis (PCA). A global PCA based on genome-wide SNPs showing the four genetically and geographically distinct populations is overlaid on the map. PC1 and PC2 are shown with the proportion of variance explained by each component in percentage (reproduced from ^44^). (B) Distribution of average monthly sea surface temperatures (SST) at sampling sites. White dots indicate the climatological maximum monthly mean (MMM) of SST at each site. Pie charts indicate the average coral host ancestry proportions at each site from ADMIXTURE analysis (K=4), and the proportion of colonies harbouring each symbiont taxa inferred from genome-wide *k*-mer profiles and coloured by major ITS2 sequence^44^. (C) Combining all populations, the mean axial generational dispersal distance (σ) was estimated at approximately 100km^44^ and is visualized on a map of the central Great Barrier Reef. (GBR; D,E) Representative photographs of *A.* cf. *spathulata* in New Caledonia (NC) and in the southern GBR (credit: H. Denis and M. Grinblat).

Principal component analysis (PCA) showed little genetic differentiation among reefs within each population, reflecting high connectivity across hundreds of kilometres (Supplementary Fig. 1). This pattern is consistent with our previous estimate of a mean dispersal distance of approximately 100 km per generation (Figure 2C)^44^. We then estimated the decay of pairwise linkage-disequilibrium (LD, *r*^2^) and observed a rapid decrease of LD as a function of physical distance, with *r*^2^ < 0.2 and *r*^2^ < 0.1 after 1.1–2.6 kb and 5.1–16.2 kb respectively among populations (Supplementary Fig. 2). This rapid decay is consistent with the large effective population sizes (*N_e_*) of this widespread species, with contemporary *N_e_* estimated at ∼2,900 individuals at the genetic neighbourhood scale using LD-based methods^44^, and long-term *N_e_* estimated at 100k–1M using coalescent methods (Byrne, personal communication).

Given the importance of large structural variants, particularly inversions, in adaptation^45^ and recent evidence for their presence in reef-building corals^46^, we sought to identify potential inversions in *A.* cf. *spathulata*. Using multiple local genomic structure approaches, we identified a region of approximately 117 kb on chromosome 9 that strongly deviated from the genome-wide background in both GBR populations but not elsewhere (Supplementary Fig. 3,4). Individuals clustered into three (or nine) major haplotypes in this region, consistent with an inversion polymorphism (Supplementary Fig. 5)^47^. However, heterozygosity (*H*_O_) and LD patterns within this region did not align with common expectations for an inversion, with one putative homozygous haplotype showing elevated *H*_O_ and LD relative to the putative heterozygous haplotype (Supplementary Fig. 6–7). This could reflect other genomic features underlying the segregating haplotypes, technical artefacts, another form of recombination suppression, or a recent inversion consistent with its absence in the other western Pacific populations. Given our data, we could not confirm whether this region constitutes an inversion, and higher-coverage and/or long-read sequencing will likely be required to do so. However, putative haplotypes were widely distributed across the GBR, providing no evidence for spatially varying selection (Supplementary Methods 1.1, Supplementary Fig. 8), and showed no clear associations with heat tolerance traits (Supplementary Fig. 9), providing limited support for a role of this genomic region in adaptation to thermal stress.

### Highly polygenic traits limit the identification of variants underlying heat tolerance

To quantify variation in heat tolerance among individual corals, we used acute heat stress assays (<24h)^48^ comprising published data from 622 GBR colonies^49^ and new data from 117 NC colonies (Supplementary Fig. 10). While previous coral GWAS for heat tolerance have used *in situ* phenotypes measured during natural marine heatwaves^21,31^, we reasoned that rapid assays would enable testing of large sample sizes under standardised conditions, thereby increasing power to detect genetic associations. Among several measured traits and metrics, we focused on chlorophyll content quantified from hyperspectral and standard images using two validated proxies, the normalized difference vegetation index (NDVI) for the Great Barrier Reef^49^ and red-channel intensity for NC (Supplementary Fig. 11). Chlorophyll content (i.e., bleaching) was preferred over commonly used symbiont-derived traits (e.g., the maximum quantum yield of photosystem II; *F_v_*/*F_m_*), because it showed greater consistency among replicate fragments (Supplementary Table 2), more stable colony rankings over time, and stronger predictive power for *in situ* traits^50^. We used these proxies to estimate acute chlorophyll ED25, the temperature at which chlorophyll content declines by 25% compared to ambient summer conditions (maximum monthly mean; MMM). Acute chlorophyll ED25 varied by 2.5–4.5 °C within each population (Figure 3A, Supplementary Fig. 10), with SNP-based heritability (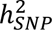) estimated at 0.13 ± 0.47 (estimate ± SE) in the central/northern GBR (*n* = 502; Supplementary Table 3). Although this estimate carries uncertainty, likely reflecting the sample size and limited LD^51^, it suggests that phenotypic variation in chlorophyll ED25 is partly heritable and could be selected under acute heat stress.

**Figure 3.**
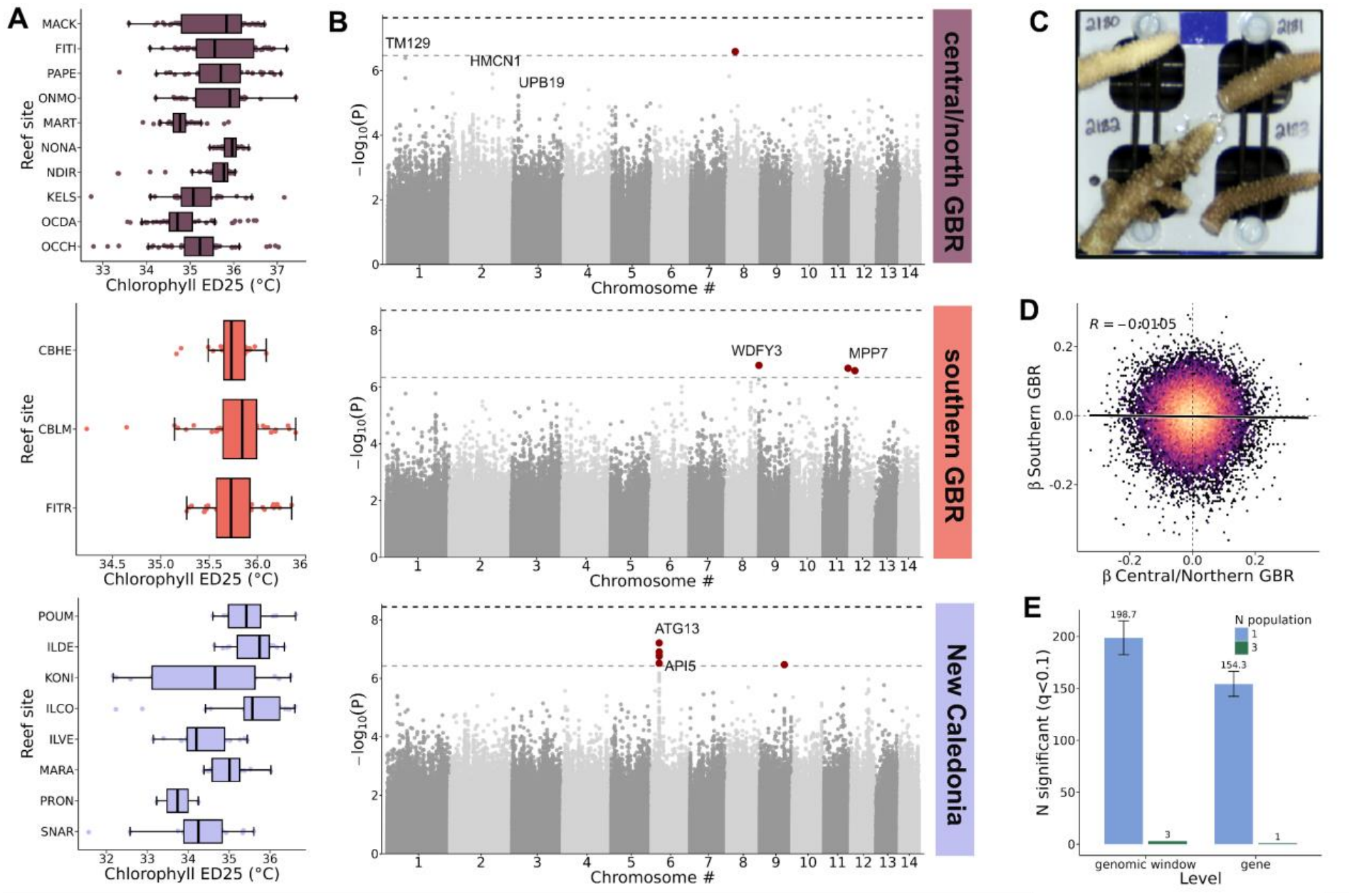
Polygenic architecture of acute heat tolerance in *Acropora* cf*. spathulata*. (A) Distribution of individual acute heat tolerance thresholds used in Genome Wide Association studies are shown for the central/northern GBR (top), the southern GBR (middle) and New Caledonia (bottom). Proxies of chlorophyll content (GBR: NDVI; NC: Red channel intensity) were used to compute effective dose 25 (ED25), the temperature leading to a 25% decline in chlorophyll content compared to baseline levels. Boxplots show the median (solid line), interquartile range (box), and 1.5 × IQR (whiskers) for each reef site. (B) Manhattan plots of −log_10_ P values obtained from testing associations between genotypes and ED25 at each SNP using linear mixed models. The horizontal grey line indicates the Bonferroni significance threshold (α = 0.05, adjusted for the number of independent SNPs), whereas the black line indicates the genome-wide significance threshold derived from permutations SNPs with *P* values below the Bonferroni significance threshold are coloured in dark red. For intragenic SNPs, orthologous gene names of known protein function are shown. (C) Example of different bleaching responses to acute heat stress among coral genotypes. (D) Correlation between SNP effect sizes (β) estimated by GWAS in the central/northern and southern GBR populations. Pearson’s correlation coefficient is shown. No significant correlation was detected for any other pairwise population comparison. (E) Number of 10-kb genomic windows and genes significantly associated with acute chlorophyll ED25 in individual populations (WZA Z*_P_* _values_, FDR < 0.1) and across all three populations (PicMin, FDR < 0.1). Blue bars indicate the mean and s.d. across populations.

To further identify genetic variants, genes and pathways underlying differences in heat tolerance among individuals, separate GWAS were performed for each regional population (*n*_central/northern GBR_ = 502, *n*_southern GBR_ = 120, *n*_NC_ = 117), accounting for population structure, symbiont composition and experimental assay run. These analyses identified only a small number of significant SNPs clusters (significant SNPs within ∼10 kb of each other) after correcting for the number of independent tests (FWER at α = 0.05; Supplementary Table 4,5), some of which were located within genes also reported to be differentially expressed under heat stress in a meta-analysis of *Acropora* transcriptomes^36^. In the central/northern GBR population GWAS, one significant SNP cluster was identified on chromosome eight near a ‘dark gene’ of unknown function (Figure 3B). In the southern GBR GWAS, two significant SNP clusters were detected, one on chromosome nine within a gene orthologous to *WDFY3* which is involved in the regulation of Wnt signalling and autophagy^52^, and another on chromosome twelve within *MPP7* gene belonging to the MAGUK p55 protein family (upregulated under heat stress^36^). In the NC GWAS, three significant SNP clusters were identified: two on chromosome six within a gene orthologous to *ATG13* which encodes an autophagy-related factor^53^, and a *API5* ortholog which encodes an apoptosis inhibitor^54^ (downregulated), and one on chromosome nine within a gene of unknown function. In the central/northern GBR GWAS, several SNP clusters approached the FWER significance threshold and overlapped genes previously implicated in coral heat-stress responses, including *TM129,* an E3 ubiquitin ligase involved in protein degradation (downregulated), and *Rab9* effector protein^55^, involved in exocytosis (upregulated).

Despite these suggestive associations, no loci passed the more conservative permutation-base significance threshold (Figure 3B, Supplementary Fig. 12). This absence of genome-wide significant associations included the central/northern GBR GWAS with a nearly twofold larger sample size than previous studies and standardized phenotypes. Power analyses indicate that this GWAS was sufficiently powered to detect variants explaining ≥ 2–5% of phenotypic variance (Supplementary Fig. 13), consistent with 3.5–4.5% variance explained by SNPs passing the FWER threshold. In addition, GWAS pooling either the two GBR populations or all three populations (*n* = 739) did not increase the number of significant associations (Supplementary Fig. 14). Together these results support the highly polygenic nature of coral heat tolerance traits^21,31^, and further suggest a lack of large effect variants underlying the tested traits and/or distinct genetic architectures among populations. Substantial sample sizes will therefore be required to detect the small effect variants underlying these traits and even higher marker density is likely needed to tag all causal variants given the rapid LD decay in these populations. For example, approximately 3,500 and 35,000 individuals would be needed to achieve 80% power to detect causal variants explaining 1% and 0.1% of the phenotypic variance in acute chlorophyll ED25, respectively (Supplementary Fig. 13).

### Low parallelism in the genetic architecture of heat tolerance across populations

To further investigate whether acute heat-tolerance traits share parallel genetic architectures across populations, we examined the repeatability of acute chlorophyll ED25 associations across four levels of biological organisation: nucleotide polymorphisms, 10-kb genomic regions, genes (including paralogs of the same gene found in different genomic regions) and biological processes (using Gene Ontology). SNP effect sizes showed no correlation across any pair of populations (Pearson’s |*R*| < 0.01; Figure 3D), with no SNP consistently ranking among the top associations across populations (SNPs with *P* < 1 × 10⁻⁵). Because distinct SNPs may affect the same loci, we used the weighted-Z analysis (WZA)^56^ and PicMin^57^ to identify 10-kb genomic windows and genes showing recurrent associations with acute heat tolerance across the three populations (*Q* < 0.1; Supplementary Table 4). Three adjacent windows and one gene were outliers in the three geographic regions. The windows contained only ‘dark genes’^58^ without annotated functions and represented 1.5% of the average number of significant windows identified per population, while the single gene, an ortholog of *BLOC1S6* potentially involved in biogenesis of lysosome-related organelles complex^59^, represented only 0.7% of the significant genes identified per population (Figure 3E). Finally, overlap in enriched GO biological processes among populations was minimal, with the most consistently enriched processes identified by GO-Compass being “protein phosphorylation,” “synaptic vesicle endocytosis,” and “activation of adenylate cyclase activity”. Together, these results could reflect the limited power of GWAS to detect genetic variants and/or redundancy in the genetic basis of acute heat tolerance, with different genes and biological pathways contributing to similar phenotypes across populations^37^. On the other hand, under a scenario of conserved genetic architecture and low genetic redundancy (i.e., similar causal variant effects), distinct associations may arise across populations due to differences in LD around causal variants, allele frequencies, or genotype-by-environment (G×E) interactions (e.g., with thermal regimes and microbial communities). For example, recent studies have shown that apparent heterogeneity in causal effects across human populations can arise from ancestry-specific LD between causal variants and genotyped markers, with causal effects remaining highly correlated after accounting for differences in LD structure^60^.

The degree of parallelism in genetic architecture is expected to increase with the strength of natural selection acting on a trait^61^, yet, whether past thermal exposures have imposed selection on coral acute heat tolerance remains unclear. To complement our GWAS analyses, we therefore investigated the repeatability of GEAs with mean sea surface temperature (SST_mean_) and maximum marine heatwave past exposure (DHW_max_) across populations, using redundancy analyses (RDA)^62^. Given *Acropora* cf. *spathulata* shows some degree of local adaptation^49,63^, these variables serve as proxies for tolerance to natural chronic and extreme thermal conditions experienced by these populations. Because this species exhibits high gene flow (Figure 2C), allele-frequency shifts along thermal gradients maintained by migration–selection balance may reflect variants with larger effects on adaptive traits^30^, which are also expected to exhibit greater parallelism across populations^61^. Although genome-wide population structure was low (Supplementary Fig. 1), 533–1590 SNPs were significantly correlated with thermal gradients per population (*Q* < 0.01, Figure 4B), resulting in 24–48 significant 10-kb genomic windows after pooling with WZA (*Q* < 0.05, Figure 4A; Supplementary Table 6). These associations are consistent with widespread evidence that balanced polymorphisms at specific loci may support local adaptation despite high gene flow^28,64–66^. Significant windows contained genes with functional annotations associated with canonical immune and heat-stress signalling pathways such as MAPK (*M3K7*, *M3K20*, *FGFR1*) and NF-κB (*TOLL7*) pathways^67^, and apoptotic pathways (*PIDD1*, *CASP8*)^67,68^. They also contained genes whose orthologs have characterised roles in redox homeostatis (*GLRX3*, *APEX1*, *MOXD1*, *S39A9*)^69,70^, protein folding and proteostasis such as the HSP70-associated co-chaperone *sacsin*^21,71^ and peptidyl-prolyl isomerase *PPIH*, as well as protein degradation (PRS7*,CUL5*)^72^ and DNA-damage response (*HUS1*, *MRNIP*)^73,74^.

**Figure 4.**
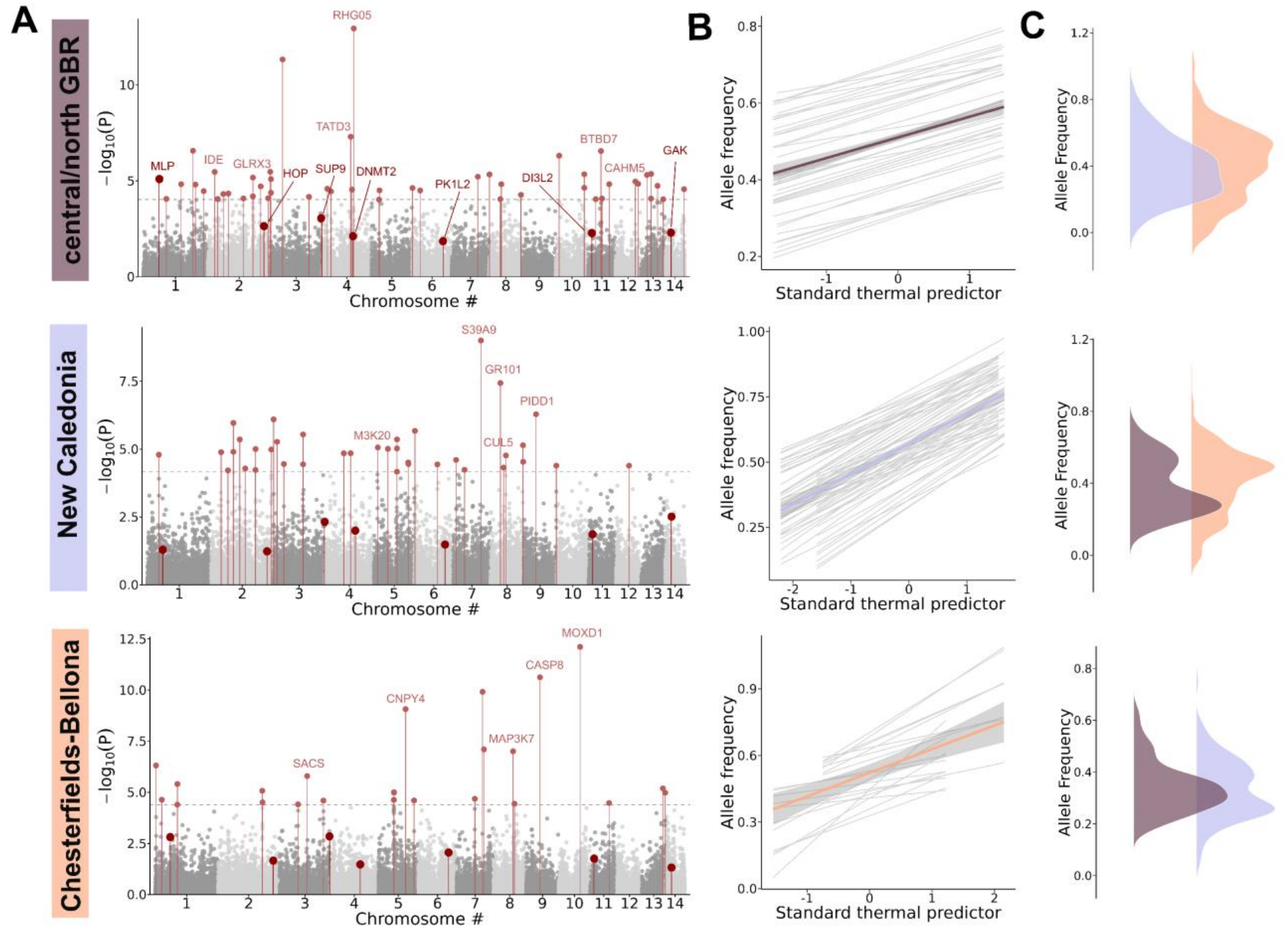
Local thermal adaptation is largely non-parallel among populations of *Acropora* cf. *spathulata*. (A) Manhattan plots of *P* values obtained from testing associations between allelic frequencies and thermal predictors (SST_mean,_ DHW_max_) at each SNP using redundancy analysis (RDA) with SNP-level *P* values aggregated into 10-kb genomic windows using the weighted Z-analysis (WZA). Significant windows after FDR correction (*Q* < 0.05) are shown by light red dots, while windows showing repeated signals of adaptation across the three populations based on PicMin (*Q* < 0.1) are shown by larger dark red dots. (B) Linear regression of changes in allele frequency along scaled and centred values of the thermal predictor with which each significant SNP showed the strongest association (grey lines; *P* < 0.05, Bonferroni correction). The coloured line represents the mean trend across SNPs. Allele frequencies were oriented so that the allele increasing with the thermal predictor is shown consistently for visualisation purposes. (C) Distribution of allele frequencies at the same significant SNPs shown in (B) in the two other populations. Some SNPs were not represented due to independent filtering of datasets.

Consistent with our GWAS results, we found limited evidence for parallel genetic adaptation to local thermal conditions, with no gene repeatedly associated across populations and seven 10-kb genomic windows in distinct chromosomes showing recurrent associations (*Q* < 0.1, Figure 4A). These windows included candidate genes including *HOP*, which encodes a co-chaperone that modulates HSP70/HSP90 activity^75^, and a mucin-like protein potentially involved in extracellular barrier function^76^. At the SNP-level, the most significant SNPs in one population (*P* < 0.05, Bonferroni correction; Figure 4B) had intermediate minor allelic frequencies (MAF) in other populations (0.2–0.6; Figure 3C), suggesting that the relatively low number of repeated signals was unlikely to reflect selection on population-specific mutations that arose after divergence. Non-parallel adaptation to heat stress in *Acropora* cf. *spathulata* could draw on shared standing genetic variation, favouring distinct allelic combinations across evolutionary pathways^37,77^, with occasional re-use of the same genes, as documented for parallel polygenic adaptation to freshwater habitats in stickleback fishesfishes^78–81^. Non-parallel adaptation may be common for polygenic traits because different combinations of alleles can produce similar phenotypes^30,82,83^, although partial parallelism can arise when a few genes have larger effects^78,84^, or through epistatic and pleiotropic interactions^85–87^. As for the GWAS, limited overlap in signals may also reflect differences in LD patterns and G×E interactions across populations. However, even when causal effects are correlated, these divergent marker associations will limit their transferability across populations to identify heat tolerant individuals. Power to detect parallelism also greatly depends on the number of studied populations^57,88^, and a study comparing genomic signals of thermal adaptation across six *Acropora* species identified a greater number of overlapping signals^40^. Broader sampling across reefs and populations may therefore reveal additional signals of parallel adaptation, helping to clarify its prevalence and geographic variation across coral species ranges.

### The architecture of heat tolerance may differ among thermal stress exposures

Natural marine heatwaves are unlikely to expose corals to temperature increases as rapid and intense as those imposed in acute heat-stress assays^89^. Acute heat tolerance traits will therefore capture heritable variation relevant to climate adaptation only to the extent that they covary genetically with tolerance to the milder but more prolonged heat stress that corals experience in nature during marine heatwaves^7^. To test for genetic variants with pleiotropic effects across tolerance to distinct heat-stress exposures, we performed GWAS for visual bleaching severity, measured as mean intensity grey (MIG), and survival in two partially overlapping subsets of ∼210 colonies from the larger central/northern GBR population dataset, which were tagged in 2022 and re-surveyed during the 2023–2024 global bleaching event^50^. Across our reef sites, this event was characterised by maximum SSTs of 30–30.6 °C and 5.8–8.3 DHW (Supplementary Fig. 15). This marine heatwave resulted in the complete mortality of 52% of re-surveyed colonies, with substantial variation among reefs (<25% mortality at five reefs versus >95% at three reefs, Supplementary Fig. 15,16). Although, no individual locus reached genome-wide significance in GWAS for *in situ* bleaching or mortality (Supplementary Fig. 17), SNP effect sizes were moderately correlated between the two *in situ* traits (Pearson’s *R* = 0.36, Supplementary Fig. 18A). Conversely, effect-size correlations between *in situ* traits and acute chlorophyll ED25 were negligible (|*R*| < 0.05), despite moderate phenotypic correlations among these traits (Supplementary Fig. 19,20). Consistent with this pattern, the number of significantly associated SNPs and genomic windows (aggregated scores using the weighted-Z analysis^56^) shared between acute chlorophyll ED25 and *in situ* traits did not exceed random expectations (empirical *P* values > 0.1; Supplementary Fig. 18B,C). In contrast, *in situ* bleaching and mortality shared more significant SNPs and genomic windows than expected by chance (empirical *P* values < 0.05).

Although limited sample sizes precluded reliable estimation of SNP-based genetic correlations and reduced power to detect causal loci, we found little evidence that the genetic basis of acute heat tolerance is shared with tolerance to prolonged *in situ* heat stress through large-effect pleiotropic variants. This is consistent with coral selective-breeding experiments showing distinct heritability estimates for survival under short-term (1 week) versus long-term (1 month) heat stress^43^, and no genetic correlation between acute and medium- to long-term thermal tolerance^42^. Similarly, genetic correlations for heat tolerance in *Drosophila* decrease with increasing differences in thermal exposure^90^. Given the recent and widespread use of acute heat stress assays to identify tolerant coral genotypes and populations^91^, quantifying the genetic correlation between tolerance to acute and milder prolonged heat stress is a key priority for assessing their reliability in guiding conservation and restoration. Without such evidence, the benefits of selecting individuals for acute thermal tolerance to enhance population persistence under climate warming remain uncertain.

### Genomic variation associated with heat tolerance traits and local thermal adaptation

Combining evidence from GWAS and GEAs has the potential to identify more robust associations with local thermal adaptation, provided that measured phenotypes affect fitness in the focal environments^28,92^. Acute chlorophyll ED25 was significantly positively associated with SST_mean_ in both the central/northern GBR and New Caledonia populations (Pearson’s *R* > 0.19, *P* < 1 × 10^-4^; Figure 5A), and we hypothesised that higher bleaching and mortality thresholds would be selected in warmer reefs or those that have been exposed to more intense marine heatwaves in the past. We therefore tested for overlaps among 10-kb genomic windows significantly associated with thermal gradients in RDA, and with at least one heat tolerance phenotype in GWAS (empirical *P* values < 0.05). We found that 7.5–10% of the windows associated with heat tolerance traits also exhibited associations with the environment, exceeding random expectations (*P* < 0.001, hypergeometric tests, Figure 5B) and supporting the ability of GEAs to identify genetic variation underlying adaptive traits^93^. However, the remaining 90–92.5% of the genetic variation associated with heat tolerance traits did not exhibit clinal associations with thermal environments, which may be common for polygenic traits due to interactions among pleiotropy, demographic processes, environmental variation^94^ and rapid allelic turnover^30^. Beyond false-positives, another potential explanation for this pattern is that high gene flow in *A*. cf *spathulata* rapidly spreads heat-adaptive variants across large spatial scales, reducing allelic frequency clines and their detectability by linear GEA approaches. High gene flow may also favour genotypes with greater phenotypic plasticity, allowing them to respond to environmental variation within a single generation and thereby reducing divergent selection among populations^95^. Finally, GWAS and GEAs capture different components of the genetic basis of adaptation^30^ and genetic responses to environmental conditions may differ across timescales, such that long-term adaptation to chronic climatic conditions and rapid adaptation to episodic extreme events such as acute heat stress or natural marine heatwaves may partly rely on distinct genetic variation, as suggested by experiments of rapid evolution in *Arabidopsis thaliana*^23^.

**Figure 5.**
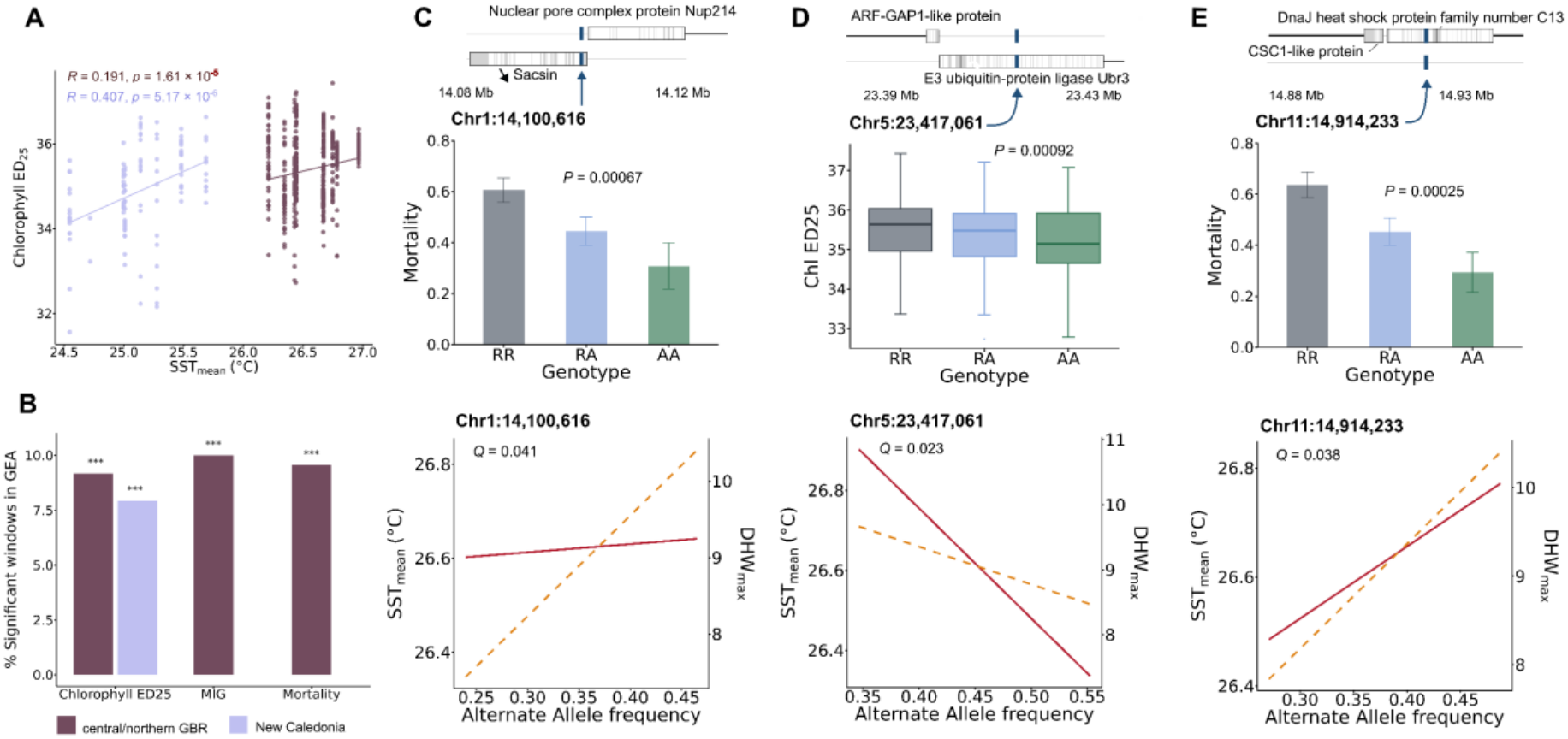
Congruent signals between GWAS and GEAs highlight candidate genetic variants underlying heat adaptation. (A) Correlation of chlorophyll ED25 with mean sea surface temperature at each reef (SST_mean_) in New Caledonia and the central/northern GBR. Pearson’s *R* correlation and *P* values are shown. (B) Percentage of 10-kb genomic windows significantly associated with heat tolerance traits that also showed evidence of association with thermal predictors in RDA (WZA, empirical *P* value < 0.05). Asterisks indicate significance of the overlap based on hypergeometric tests (***, *P* <0.001). (C,D,E) Examples of genetic variants associated with heat tolerance trait (C,E: mortality in the central/northern GBR, D: acute Chlorophyll ED25 in New Caledonia; GWAS; *P* < 0.001;) that also showed allele-frequency associations with thermal gradients in RDA. Variants are located in *sacsin* (C), *ubr3* (D), and *DNAJC13* (E). Top plot: Predicted gene structures showing the SNP (blue), transcripts (boxes) and exons (grey boxes). Gene expression responses from a meta-analysis of *Acropora* transcriptomic response under heat-stress^36^ are shown (↗: up-regulated, ↘: down-regulated, ?: unknown). Middle plot: Trait distribution by genotype (RR, reference homozygote; RA, heterozygote; AA, alternate homozygote), with GWAS *P* value indicated. Boxplots show the median (solid line), interquartile range (box), and 1.5 × IQR (whiskers) for each reef site. Barplots show the mean trait value with error bars representing ± 1 s.d. Bottom plot: Associations between alternate allele frequency and SST_mean_ (solid red line) and DHW_max_ (dashed orange line), with RDA *Q* values indicated.

Given the overlap between GWAS and GEA signals at the genomic-window level, we further investigated whether concordant signals were also evident at the SNP-level. We examined SNPs showing suggestive associations with heat-tolerance traits using a lenient *P* value threshold cutoff (*P* < 1 × 10^-3^) for concurrent evidence of selection across environmental gradients (*Q* < 0.05). Across these two populations and three heat tolerance traits, 41 SNPs met these criteria, including variants within genes with predicted protein functions relevant to coral heat adaptation such as *sacsin*^21,71,96^, *UBR3,* an E3 ubiquitin ligase involved in ubiquitination and ubiquitin-dependent protein degradation^97^, previously found to be associated with coral adaptation to distinct thermal reef microhabitats^98^, and a DnaJ/HSP40 family co-chaperone of HSP70^99^ (Figure 5C–E). For these variants, allele effects were consistent with environmental associations, with colonies carrying one or two copies of the allele enriched in warmer environments exhibiting reduced mortality or higher acute chlorophyll ED25, respectively These loci therefore represent compelling candidates for future functional validation using additional lines of evidence, including reverse genetics^92,100^, common garden experiments^101^ and eventually temporal shifts in allelic frequencies^102^.

### Large effective population sizes limit the accuracy of genomic prediction

The small effect sizes of genes and genetic variants with suggestive evidence of a functional role in coral heat tolerance limit the use of individual markers for identifying tolerant individuals and populations for conservation and restoration efforts. We therefore investigated the utility of multiple genomic prediction approaches that integrate effects across genome-wide markers to predict acute chlorophyll ED25, *in situ* bleaching and mortality. First, polygenic risk scores (PRS)^74^ derived from population- and trait-specific GWAS effect sizes were computed across *P* value thresholds ranging from 10^⁻6^ to 10⁻¹, corresponding to 1 to 130k significant SNPs. PRS predictive performance was evaluated using 20 × 5-fold cross-validation, with GWAS conducted on 80% of the data and PRS accuracy assessed against observed phenotypes in the remaining 20%. PRS substantially overfit the training data, resulting in low predictive performance in held-out test datasets (*R*^2^ < 0.025, AUC < 0.6; Supplementary Fig. 21A–C) and no improvement in predictive accuracy beyond long-term thermal conditions, recently experienced thermal stress, colony depth and symbiont covariates alone (Supplementary Fig. 21D–F). The predictive variance was comparable in magnitude to previous PRS analyses in corals, which showed limited^21^ or no predictive power^31^. Given the noise in locus-effect-size estimates from small GWAS datasets^26,103^, we also evaluated genomic estimated breeding values (GEBV) models, which jointly estimate loci effects while applying shrinkage analogous to ridge regression^26,104^. These models also achieved limited predictive performance (*R* < 0.05, AUC < 0.6; Figure 6B) and did not improve predictive accuracy beyond other covariates (Supplementary Fig. 22). Predictive performance was lower than that reported for other wild species with similarly sized datasets, likely due to the large *N_e_* in *A*. cf. *spathulata*, which increases the effective number of independent effects (*M*) that need to be estimated^26,104^.

**Figure 6.**
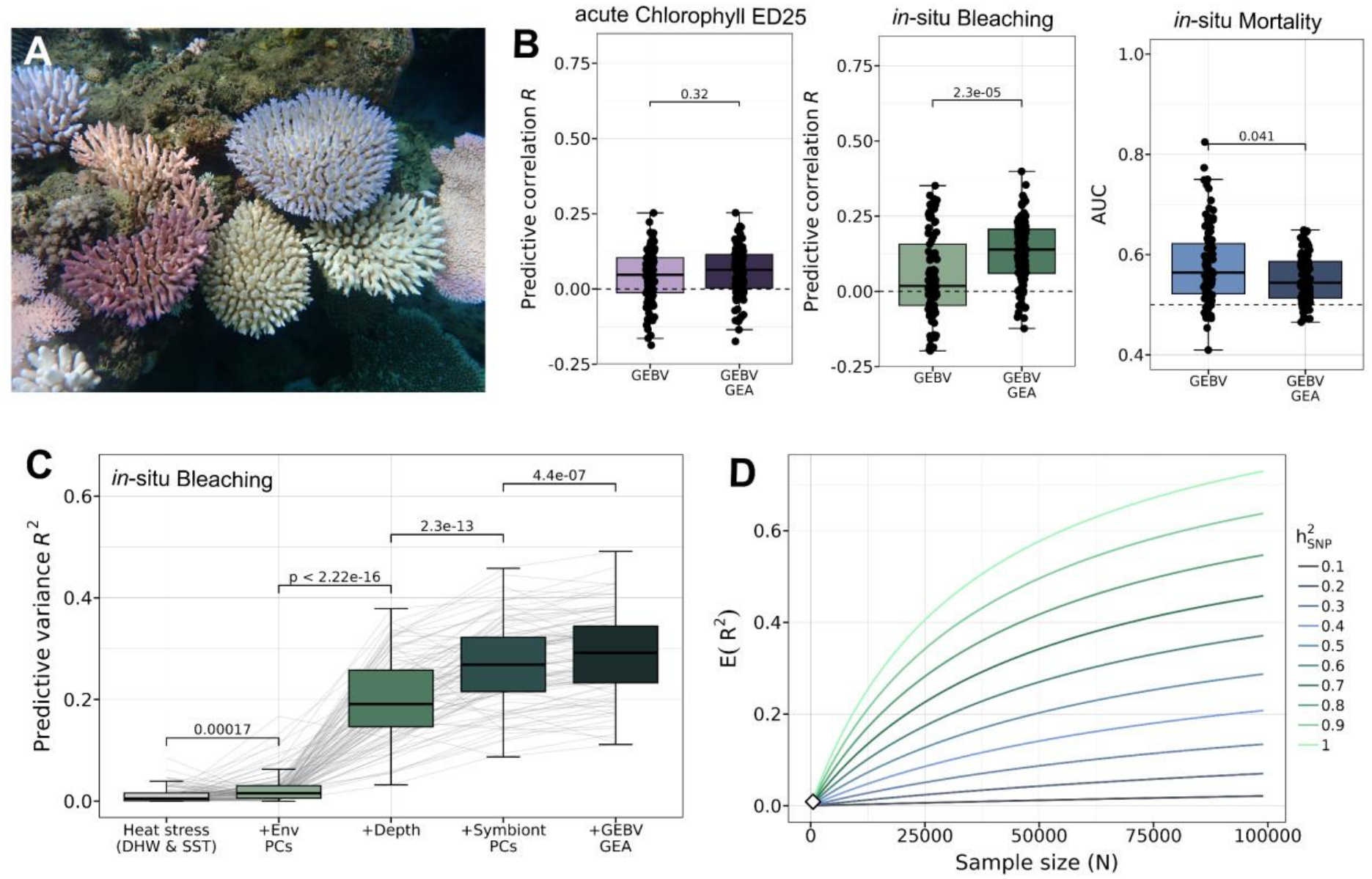
Genomic prediction of heat tolerance traits in the central/northern GBR population. (A) Heterogeneity of coral bleaching responses among coral colonies at fine spatial scales on the GBR (credit: E.J. Howells). (B) Predictive performance of genomic estimated breeding values (GEBV) for heat tolerance traits. Boxplots show the predictive performance measured as predictive correlation for continuous traits and area under the curve (AUC) for the binary trait across 20 × 5-fold cross-validation iterations. The thick horizontal line indicates the median, boxes indicate the first and third quartile, and whiskers extend to 1.5 × IQR. The predictive performance of models based on genome-wide SNPs (GEBV) was compared with that of models using GEA-prioritised SNPs (GEBV–GEA) using Wilcoxon rank-sum tests, with corresponding *P* values reported above. (C) Increase in predictive performance of GEBV-GEA for *in situ* bleaching beyond environmental and symbiont covariates. Nested models were fitted with increasing sets of fixed effects and genomic random effects, and boxplots show predictive performance (*R*²) across cross-validation iterations. Differences in predictive performance between models were assessed using paired Wilcoxon signed-rank tests, with corresponding *P* values shown. (D) Theoretical predictive accuracy of genomic prediction using genome-wide SNPs for *Acropora* cf. *spathulata* based on the estimated number of effective independent markers in the central/northern GBR population. The expected increase in predictive variance as a function of sample size is shown for traits with different levels of SNP-based heritability (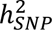). The diamond indicates the observed predictive variance for genomic prediction of acute chlorophyll ED25 based on *n* = 502 samples.

To estimate the sample sizes that would be needed to achieve different levels of predictive accuracy, we used theoretical expectations from a predictive variance model^26^ parametrized with *M* = 37,000 estimated from LD scores in the central/northern GBR population (Supplementary Methods 1.2). The model estimated that approximately 15,000 individuals would be required to achieve *R*^2^ > 0.1 for a trait with 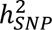 = 0.5, and > 60,000 individuals for 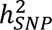 = 0.3. Achieving the theoretical maximum predictive variance (i.e., 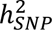) would require approximately 500,000–750,000 individuals (Figure 6D). For comparison, genomic prediction accuracy for complex traits such as height in humans only approached 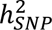 for training datasets of ∼2.5M individuals^105^. Beyond the sample size and low LD challenges, genetic redundancy and limited parallelism among the genetic architectures underlying heat tolerance may reduce the transferability of genomic prediction models across coral populations and species^106–108^. Prediction accuracy may also decline when sampling individuals across contrasting environments because of G×E interactions^109–111^. Together, these limitations may constrain the application of genomic prediction in coral conservation and restoration, with its utility depending on the balance between implementation costs and predictive benefits. Crucially, genomic prediction accuracy is expected to increase as *N_e_* decreases, potentially increasing its utility in brooding species with smaller *N_e_*^112,113^. Because these populations are also more vulnerable, improvement in the identification of heat-tolerant individuals will provide the greatest conservation benefit relative to the costs of genomic prediction.

### Prioritisation of GEA candidates improves genomic prediction of coral bleaching during natural marine heatwaves

To improve the accuracy of genomic prediction without increasing sample sizes, markers can be prioritised to reduce the number of independent effects that need to be estimated while retaining most of the SNP-based heritability^26^. Such prioritisation can be based on additional evidence including gene expression data^114^, genomic annotation^115^ or association with environmental conditions suggesting a role in local adaptation^93^. We therefore tested whether prioritizing GEA candidates in GEBV (GEBV-GEA) improved prediction of heat-tolerance traits, by restricting the genotype data used for training of genomic prediction models to 39 SNPs showing significant associations with thermal gradients (FDR < 0.01 across all 12 leave-one-reef out GEA models). For *in situ* bleaching, GEBV based on variants showing robust associations with SST_mean_ and DHW_max_ showed a fourfold higher predictive correlation than genome-wide GEBV (Wilcoxon rank-sum test, *P* < 10^-4^; Figure 6B) suggesting that GEA successfully detected functional adaptive variation for this trait. In addition, GEBV-GEA significantly increased the variance explained for bleaching compared to models based on environmental and symbiont covariates (Wilcoxon signed-rank tests, *P* < 10^-6^, Figure 6D), with predicted deciles showing a clear relationship with observed bleaching phenotypes (Supplementary Fig. 23). In contrast GEBV-GEA did not improve predictive correlation compared to genome-wide GEBV for acute chlorophyll ED25 (*P* = 0.32; Figure 6B) and slightly decreased predictive correlation for *in situ* mortality (*P* = 0.041; Figure 6B). For acute chlorophyll ED25, the lack of improvement may reflect distinct genetic architectures underlying acute thermal tolerance and adaptation to long-term climatic conditions^23^. For *in situ* mortality, the absence of improved prediction may instead result from the extreme mortality observed at some sites (Supplementary Fig. 24), lowering the predictive advantage of adaptive alleles when marine heatwaves exceed the tolerance of even the most heat-adapted genotypes, overwhelming the capacity for evolutionary adaptation^23^. The improvement in predictive performance of GEBV-GEA for *in situ* bleaching was also restricted to variation among reefs, with no significant difference in predictive correlation from genome-wide GEBV when including reef site as a fixed effect (Supplementary Fig. 25). Overall, a substantial proportion of variation in heat-stress responses remains unexplained, particularly within reefs, potentially reflecting noise in phenotypic measurements, uncertainty in estimated genetic variant effect sizes, and unaccounted factors such as microhabitat conditions and associated microbial communities^116,117^. Nevertheless, these results are encouraging and suggest that prioritizing variants associated with historical thermal conditions may help partly mitigate the challenges of estimating millions of SNP effects in coral datasets with rapid LD decay and limited sample sizes.

## Conclusion

Our results reinforce the view that coral heat tolerance is polygenic, and further indicate a lack of large-effect variants on emergent phenotypes such as chlorophyll loss, visual bleaching and mortality that depend on the interaction between a myriad of molecular processes^37^. We show that polygenic heat adaptation may vary with the duration and intensity of heat stress exposure, and proceed through largely non-parallel evolutionary pathways across populations. While this genetic redundancy complicates genomic prediction of corals heat tolerance, it may confer an adaptive advantage if gene flow recombines the diverse genetic solutions evolved across the seascape^7^. Interestingly, we identified a small number of variants and genomic regions repeatedly associated with local thermal adaptation across populations. Additionally, variants in *sacsin*, *DNaJ* heat shock protein co-chaperone, and *UBR3* E3 ubiquitin-ligase genes showed concordant associations between local thermal adaptation and heat tolerance, where heat-tolerance-associated genotypes increased in prevalence in warmer environments. As coral phenotypic and genomic resources expand, longitudinal analyses across populations, species and complementary sources of evidence may help identify markers with broad relevance for coral adaptation. Such repeated targets of selection are priorities for functional validation, as they are also more likely to experience strong temporal selection and promote rapid adaptation^118^. However, the large effective population sizes of many *Acropora* species in the Indo-Pacific and small effects of most variants mean that a substantial fraction of adaptive genetic variation remains difficult to estimate reliably, limiting genomic prediction accuracy in such taxa. Coral genomic vulnerability assessments and interventions should therefore integrate a broad range of traits relevant to coral persistence to climate warming^119^ to safeguard adaptive genetic diversity and enhance the robustness of coral communities to environmental fluctuations.

## Methods

### Genomic dataset acquisition

We initiated our analysis from a global VCF file generated in a previous study^44^. This unfiltered dataset, generated from whole-genome sequencing data (target coverage of 10X) and variant calling using the standard GATK v4.5.0.0 pipeline, comprised 92,885,427 SNPs for 1,088 individual *Acropora* cf. *spathulata* colonies sampled across 29 reefs in the southwestern Pacific, after removal of low-quality samples and mis-identified taxa (*n* = 36). Although our specimens bore strong morphological similarity to the nominal species, we retain the *cf.* qualifier to acknowledge residual taxonomic uncertainty. A recent study reported that a Category 2 topotype (sensu Crosbie et al.) from the northern GBR was morphologically consistent with the holotype, supporting the identification of colonies sampled in our study as *A. spathulata*^120^. However, the absence of genomic data from topotypes at the type locality in the Solomon Islands precludes direct genomic confirmation of this assignment.

### Variant filtering and imputation

#### Variant filtering

The global VCF file was preliminarily filtered using GATK VariantFiltration tool^121^ following stringent filtering best practices (QD > 2, FS < 50, MQ > 40, MQRankSum > - 12.5, ReadPosRankSum > -8, SOR < 3) resulting in 47,438,630 SNPs. The global VCF file was then divided in four VCF files corresponding to previously identified coral host populations (central/northern GBR, southern GBR, Chesterfield-Bellona atolls and New Caledonia, Figure 2)^44^. These population-VCF files were filtered using vcftools v0.1.17^122^ to remove high-missingness samples (>40%; *n* = 45) and retain high quality SNPs (--remove-indels --remove-filtered-all --minGQ 15 --mac 1 --minDP 3 --minQ 30 --max-missing 0.7 --min-meanDP 5 --max-meanDP 30 --min-alleles 2 --max-alleles 2) resulting in population datasets comprising 79–634 individuals and 4,443,149–10,050,181 SNPs (Supplementary Table 1). A second set of population-VCF files was generated using the same filtering criteria but with a --minGQ 20 filter, prioritizing genotype accuracy over marker resolution, yielding 837,554–2,875,140 SNPs per population.

#### Variant imputation

We initially assessed the impact of variant filtration choices and imputation strategies on the accuracy of imputed genotypes using *in-silico* down-sampling of individuals and retained the most accurate method, which achieved an accuracy of *R*^2^ = 0.90 [0.88–0.92], non-reference concordance = 0.82 [0.80–0.85] and heterozygote concordance = 0.85 [0.85–0.87] (Supplementary Fig. 26, see Supplementary Methods 1.3 for a justification of the method). Genotypes were phased separately for each of the 14 chromosomes using Shapeit5^123^, then concatenated, and missing genotypes were imputed using Beagle v5.5 (gp = true; ap = true; ne = 10000; iterations = 12) in “no haplotype panel” mode^124^. This method leverages linkage disequilibrium patterns within the dataset and uses hidden Markov model (HMM) to infer missing genotypes by reconstructing the most likely haplotype path from observed genotypes. Although small imputation error levels persisted, the accuracy obtained here without a haplotype panel is relatively high, especially compared to the alternative approach of setting all missing genotypes as the modal genotype, as commonly done in many association studies.

#### Filtration of rare variants and related individuals

Following imputation, rare variants were filtered from the datasets by retaining only SNPs with a minor allele frequency (MAF) > 0.05 and a major genotype frequency < 0.95 using *vcftools* (Supplementary Table 1; Supplementary Fig. 27). This was done to remove any spurious variants resulting from sequencing or variant calling errors. Individuals’ relatedness was computed using the method of Yang et al. ^125^ in *vcftools*. For each group of related individuals (relatedness (*r*) > 0.2; corresponding to 2^nd^–3^rd^ degree relatives) only one individual with the lowest pre-imputation missingness was kept. The relatedness threshold was selected based on breakpoints in the distribution of pairwise relatedness estimates, and PCA results suggesting that individuals with relatedness below this threshold had limited influence on the inferred population structure. The resulting population-VCF files contained 67–624 individuals (981 in total) with 2,070,076–3,784,696 SNPs (Supplementary Table 1).

### Population structure

#### Genome-wide population structure

Results of joint principal component analysis (PCA), isolation-by-distance, and ADMIXTURE analyses across the four populations were obtained from a previous study^44^ and used here for visualization purposes (Figure 2). To confirm the absence of strong genetic structure within each population, pre-imputation population-VCF files were pruned to remove SNPs in linkage disequilibrium using *PLINK* v1.90b7.2^126^ with a sliding window of 200 SNPs, a step size of 20 SNPs, and an *r*² threshold of 0.2. These unlinked datasets (Supplementary Table 1) were used to perform a PCA using the glPca function from the R package adegenet v2.1.10^127^ (Supplementary Fig. 1).

#### LD decay

The rate of linkage disequilibrium (LD) decay was estimated from imputed population-VCF files using *PLINK*, retaining only SNPs with a minor allele frequency (MAF) > 0.1. Pairwise LD was calculated as the squared Pearson correlation coefficient (*r*^2^) between alleles, using randomly selected subset of 10% of SNPs within 100 kb of each other to reduce computational load. LD decay across genomic distance was visualized by averaging *r*^2^ values within non-overlapping 100 bp distance bins for each population (Supplementary Fig. 2).

#### Populations structure along the genome

To identify genomic regions with population structure that deviate from the genome-wide background, we performed two complementary local analyses on the pre-imputation population-VCF files filtered for GQ > 20, missingness < 20% and MAF > 0.05. First, we conducted a genome scan for loci with unusually strong association with genome-wide population structure using the R package pcadapt v4.4.1^128^ (Supplementary Fig. 4). Outlier SNPs were identified based on their extreme loadings on the first principal component (*K* = 1), with significance assessed using a Mahalanobis distance statistic converted into *P* value. Second, the R package lostruct v0.0.0.9000^129^ was used to compare local patterns of genetic relatedness among non-overlapping genomic windows of 500 SNPs by calculating pairwise dissimilarities on their principal component coordinates and summarizing relationships among windows using multidimensional scaling (MDS, Supplementary Fig. 3).

#### LD and Heterozygosity in genomic regions showing unusual population structure

To further investigate genomic regions exhibiting unusual patterns of population structure and assess whether they were consistent with putative chromosomal inversions, we adapted the approach of Zhang et al. ^46^ for hard called variants. First, the approximate boundaries of candidate regions were delineated based on clusters of SNPs identified as significant by pcadapt (Bonferroni-corrected α = 0.005). Local principal component analysis (PCA) was then performed within each candidate region to determine whether samples formed the three clusters expected under an inversion model (corresponding to the two homokaryotypes and the heterokaryotype, Supplementary Fig. 4). Where this pattern was observed, colonies were assigned to one of the three inferred haplotype groups using *k*-means clustering (*K* = 3, Supplementary Fig. 5). Finally, individual heterozygosity within each candidate region and linkage disequilibrium (LD) across the region and its 0.2 Mb flanking intervals were calculated using *PLINK*. Patterns of heterozygosity and LD were then compared among the inferred haplotype groups to evaluate whether they were consistent with expectations for an inversion (Supplementary Fig. 6,7).

### Genome-wide association studies (GWAS)

#### Acute stress assays data

To investigate the genetic architecture underlying acute heat tolerance traits, we used individual colony trait data obtained from standardized acute heat stress assays in a prior study on the GBR (*n* = 637)^49^, supplemented with new data from additional experiments conducted in NC (*n* = 133, see Supplementary Methods 1.4 for details on the experimental system used in NC). Although some differences are expected between studies due to slight variations in experimental protocols, similar baselines, heat-stress temperature treatments and profiles (maximum monthly mean MMM, MMM+3°C, MMM+6°C and MMM+9°C; Supplementary Table 7) and traits were assessed in each study, and datasets were analysed separately within each population to avoid batch effects. We focused our analyses on proxies of chlorophyll content (the Normalized Difference Vegetation Index, NDVI, for the two GBR populations and red channel intensity for the NC population), both validated in a subset of coral fragments against conventional spectrometric measurements of chlorophyll content (Supplementary Fig. 11)^49^. Throughout the manuscript, we refer to these proxies collectively as “chlorophyll”. We chose chlorophyll retention as our target trait over the maximum quantum yield of photosystem II, *F_v_/F_m_*, commonly used as a proxy for heat tolerance in acute stress assays, as this trait was more predictive of *in situ* bleaching and survival during a natural marine heatwave^50^, showed greater consistency of colonies rankings over time^50^, and exhibited higher repeatability among replicate fragments suggesting higher heritability (see Supplementary Methods 1.5 for a detailed justification of the trait choice).

#### Natural bleaching and mortality data

A marine heatwave (peak SST ranging 30.1–30.6 °C) during the austral summer of 2023–2024 provided an opportunity to compare the genetic architecture of acute heat tolerance traits with that of traits measured under milder and prolonged natural heat stress. Colony-level bleaching and mortality were recorded at 12 reefs from the central/northern GBR over the course of four surveys, spanning 405 previously genotyped and tagged *A.* cf. *spathulata* colonies^50^. Two surveys were conducted during the bleaching event (February and March 2024) when accumulated heat stress ranged from 3.2 to 7.5 Degree Heating Weeks (DHW; Supplementary Fig. 15). Two additional surveys were conducted approximately 6 months later, after the conclusion of the marine heatwave (September and November 2024). For each colony, an underwater photograph was taken during the bleaching and mortality surveys, including the coral health chart as a colour reference^50^.

Colony pigmentation (i.e., visual bleaching) was estimated from underwater photographs analysed using a custom workflow in ImageJ including a white balance correction, manual selection of three areas of interest on the coral tissue surface of each colony and computation of their mean intensity grey (MIG; SOP available at https://github.com/as-guillaume/coral-phenotyping-bleaching). MIG values (27–98 range) were inverted to facilitate interpretation. For a subset of colonies surveyed twice at different time points (*n* = 26), only the second time point showing the highest bleaching extent was retained in the dataset. Percentage colony mortality was estimated *in situ* or from photographs when *in situ* data were unavailable, using 5% intervals. To avoid underestimating colony mortality, records collected during the marine heatwave (i.e., the first two surveys) were excluded, except for colonies that already showed 100% mortality and were therefore not resurveyed at later time points. In addition, records at Mackay and Fitzroy Island reefs were removed as bleaching and mortality were hypothesized to have been partly caused by freshwater plumes during Cyclone Kirrily^50^.

#### Phenotypic data filtration & standardization

To measure coral acute heat tolerance, dose-response models were fitted to chlorophyll measurements across temperature treatments following previously described methodologies, and used to estimate the effective dose causing a 25% reduction in chlorophyll (ED25) for each colony^49^. In addition to ED25, we also investigated the best linear unbiased estimates (BLUEs) of chlorophyll content in the MMM+6°C treatment as an alternative metric of heat tolerance in our downstream analyses (see Supplementary Methods 1.6 for details on metrics computations and justification). ED25 estimates were filtered to exclude values outside the treatment temperature range (i.e., extrapolated estimates), as well as estimates that were both extreme outliers within their population distribution (ED25 < Q1 − 1.5 × IQR or ED25 > Q3 + 1.5 × IQR) and associated with high uncertainty (95% CI > 20 °C or a confidence interval could not be estimated because of poor model fit). After filtering we retained 770 Chlorophyll BLUE_+6C_ estimates (133–505 per population, Supplementary Table 3) and 741 Chlorophyll ED25 estimates (117–502 per population, Supplementary Table 3). Both metrics were approximately normally distributed, and no transformation or standardization was applied, following recent GWAS practices in model systems (Supplementary Fig. 10, 28).

To measure coral tolerance to the natural marine heatwave (milder but prolonged heat stress) we used MIG and mortality estimates. MIG estimates exhibited an approximately bell-shaped distribution with a slight deviation from normality (Shapiro-Wilk test, *W* = 0.98455, *P* = 0.017, Supplementary Fig. 16A), thus untransformed MIG values were used in downstream analyses. Percentage mortality estimates followed a near-bimodal distribution with most colonies showing complete or an absence of mortality (Supplementary Fig. 16B). Mortality was therefore treated as a binary trait, categorizing colonies as alive (<5% mortality) or dead (>95% mortality). The final datasets included MIG estimates for 211 colonies across 10 reef sites and 211 mortality estimates across 9 reef sites (107 dead and 104 alive).

#### GWAS covariates

To account for non-genetic factors influencing heat tolerance and reduce confounding in the genome-wide association analyses, we first assessed the relationship between potential covariates and each trait. These covariates were selected based on the literature or evidence from our prior work showing a correlation with heat tolerance traits.

For the acute heat tolerance traits, covariates included Reef site, to account for assay-specific effects, and variation in algal symbiont communities. Symbiont genetic composition was characterized using a principal coordinate analysis (PCoA) performed on a matrix of *D_2_^s^*-derived distance based on genome-wide symbiont *k*-mer content, following the method described in our previous study^44^. We used the two principal coordinates (PCs) showing the best separation of symbiont taxa as covariates (Supplementary Fig. 29). As DHW at the time of sampling showed a weak negative correlation with the acute heat tolerance traits possibly due to stress pre-sensitization^49^, it was considered as a covariate in GWAS models, except for the NC population where 0 DHW were measured at the time of sampling.

For *in situ* bleaching, covariates included the two symbiont PCs and colony depth (Supplementary Fig. 24). For *in situ* mortality the same covariates were used together with the maximum SST experienced at each Reef Site during the marine heatwave (Supplementary Fig. 30B).

While some covariates represent clear confounding factors (e.g., coral host population structure), others, such as symbiont genetic composition, are more challenging to interpret because they may both influence holobiont heat tolerance and interact with host genotype and environmental conditions. We therefore assessed the impact of including or excluding each covariate on GWAS results (see Supplementary Methods 1.7, Supplementary Fig. 31−39).

#### SNP-based heritability

SNP-based heritability (*h^2^_SNP_*) was estimated separately for Chlorophyll ED25 and BLUE_+6C_ within each population (central/northern GBR, southern GBR and NC) using the GREML approach implemented in GCTA v1.95.0^125^. We also estimated *h^2^_SNP_* for *in situ* MIG and Mortality in the central/northern GBR population. Pre-imputation population-VCF files were used to avoid biasing genomic relationship matrices (GRMs) with imputation errors. Preliminary analyses indicated that SNP missingness and genotype quality filters substantially affected heritability estimates and their standard errors. We therefore computed GRMs and *h^2^_SNP_* using different filters for genotype quality (GQ > 15, GQ > 20) and missingness thresholds (MISS < 5%, 10%, or 20%), excluding SNPs with a MAF < 0.05 or showing strong deviation from Hardy–Weinberg equilibrium (HWE; *P* < 1 × 10⁻¹⁰, Supplementary Table 1), as well as genomic regions showing strong deviation of population structure from the genome-wide background (see *Populations structure along the genome;* Supplementary Fig. 4). We also tested the effect of more stringent relatedness filters (*r* < 0.05 and *r* < 0.025) on heritability estimates, which yielded comparable results. Filtered VCF files were converted to plink format and used to construct the GRMs (gcta64 --make-grm). *h^2^_SNP_* was then estimated using restricted maximum likelihood (gcta64 --reml). We also assessed the impact of including different sets of covariates: reef site and symbiont principal components (PCs) for acute traits, and the same covariates with the addition of peak SST for *in situ* traits. Covariates were retained when their inclusion accounted for known sources of phenotypic variation and resulted in meaningful changes to the *h^2^_SNP_* estimates while reducing their standard errors (Supplementary Table 3). Final models included Reef Site as covariate for acute traits and *in situ* bleaching, and peak SST for *in situ* mortality.

#### GWAS models

GWAS were performed using post-imputation filtered populations-VCF files with a GQ > 15, with the addition of a filter to exclude SNPs showing strong deviation from Hardy–Weinberg equilibrium (HWE; *P* < 1 × 10⁻¹⁰, Supplementary Table 1). Separate GWAS were conducted for each population and trait in GEMMA v0.98^130^ (Supplementary Table 8). For the acute traits, we focused our analyses on Chlorophyll ED25 phenotype, as it showed higher *h^2^_SNP_* than the BLUE_+6C_ phenotype (Supplementary Table 3) and stronger correlation with *in situ* traits (Supplementary Fig. 19). We first ran preliminary sensitivity analyses to assess the impact of model choice and covariates on the results (see Supplementary Methods 1.7 for details on model choice). Following these tests, a linear mixed effect model including the genomic relationship matrix (GRM) to account for small population structure and covariates as fixed effects was used for each trait. To confirm the absence of unusual patterns of genetic structure among individuals, a PCA was performed by eigen-decomposition of the GRM and two individuals from a group of related individuals (*r* > 0.18) in the southern GBR population were subsequently removed. The final model equation is

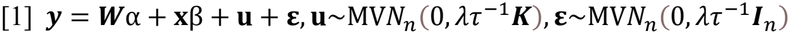

where ***y*** is a phenotype vector for n individuals; **x** is an n-vector of SNPs and β additive effect size for each SNP. ***W*** is an *n x c* matrix of covariates including a column of 1s (intercept), α is the c-vector of the corresponding coefficients including the intercept. **u** is an n-vector of random effects, **ε** is an n-vector of errors, *τ* −1 is the variance of the residual errors and *λ* the ratio between the two variance components. ***K*** is a *n x n* relatedness matrix and ***I****_n_* a *n x n* identity matrix. MV*N_n_* denotes the n-dimensional multivariate normal distribution. Model results reported in the main manuscript included the following covariates: Reef site and Symbiont PCs for the GWAS with Chlorophyll ED25, Symbiont PCs and Depth for GWAS with the *in situ* bleaching (MIG) and Symbiont PCs, Depth and maximum SST reached during the marine heatwave (peak SST) for *in situ* Mortality. For *in situ* Mortality, the same models were used as for continuous variables, as justified in GEMMA manual with dead colonies encoded as 2 and alive colonies encoded as 1. As a sanity check, a GWAS was also conducted in PLINK using a logistic regression on this binary trait which produced highly similar results (Pearson’s *R* = 0.998 between GEMMA *β* and PLINK odd ratio).

For each GWAS model, we assessed locus significance using two approaches: Bonferroni FWER correction for the number of independent SNPs (SNPs with *r*^2^ < 0.1, α=0.05) and a permutation-based threshold. The permutation-based threshold was derived from 100 GWAS with permuted phenotypes, using the 5^th^ percentile of the minimum *P* value distribution as the significance cutoff. Finally, we performed additional GWAS analyses combining multiple populations to assess whether this would improve power to detect markers (see Supplementary Methods 1.8) and performed a power analysis (see Supplementary Methods 1.9; Supplementary Fig. 13; Supplementary Fig. 40).

### Genotype-environment association analyses (GEAs)

#### Environmental data

We retrieved daily sea surface temperature (SST) time-series spanning 1985 to each site sampling date from Coral Watch v3.1 (NOAA; 1985–present; 5 km)^131^. This source was preferred over other higher-resolution SST satellite products as it was shown to more accurately predict *in situ* coral bleaching^132^, and over numerical models available in restricted regions of the study domain to ensure consistency of derived metrics across datasets. We used SST time-series to derive multiple predictors characterizing reef thermal regimes, including mean temperatures, thermal variability, decadal warming rates, and the intensity and frequency of past marine heatwaves quantified as Degree Heating Weeks (DHW; Supplementary Table 9). DHW represent the accumulation of thermal stress above a standard temperature threshold (+1 °C above the climatological maximum monthly mean) over rolling-period of 12 weeks, and are widely used to predict coral bleaching and mortality^133^. We assessed collinearity among thermal predictors using Pearson’s pairwise correlation (Supplementary Fig. 41). We then restricted our analysis to global mean SST (SST_mean_) and maximum Degree Heating Weeks (DHW_max_), as these metrics capture complementary aspects of thermal adaptation to past chronic and extreme temperatures, respectively, exhibit limited covariance within each population (|*R*| < 0.6), and have been identified as key drivers of coral local adaptation through their predominant effects on growth, survival, and reproduction (Supplementary Fig. 42,43)^40,134^. Although our exploratory analyses included secondary variables expected to influence coral heat stress responses (e.g., irradiance, seawater current velocity, and turbidity), these metrics were not retained in the final analysis as their resolution, combined with the limited number of sampling sites per population (6–12), resulted in strong collinearity (Pearson’s *R* > 0.8) with SST-derived metrics.

#### Genomic signatures of local thermal adaptation

We tested for associations between allelic frequencies and thermal gradients using separate redundancy analysis (RDA)^135^ within each *A.* cf*. spathulata* population, except the southern GBR population, which comprised only three reefs (Supplementary Table 10). Among GEA approaches, RDA is often reported to have high power to detect the genetic basis of local adaptation^62,136^, although, like most GEA methods, it can exhibit substantial false-positive rates.^94^ Reefs with < 5 individuals were excluded (*n* = 1) and genotype datasets were pruned to remove highly correlated SNPs (*r*^2^ > 0.9). RDA were performed in package vegan v2.6.8 ^137^ using individual-level genotype matrix as the response and mean-centred and scaled SST_mean_ and DHW_max_ as predictors. We did not include population structure correction because genome-wide population structure was low (Supplementary Fig. 1) and to maximize statistical power.^94^ Outlier loci were identified following Capblancq and Forester ^62^ by calculating the Mahalanobis distance of each locus to the centre of the RDA space using *K* = 2 axes. Distances were corrected for genomic inflation (GIF)^138^ by dividing by the median of a χ² distribution with 2 degrees of freedom, converted to *P* values and adjusted using Bonferroni family-wise error rate (FEWR) and Benjamini-Hochberg false discovery rate (FDR).

### Functional analysis

#### Functional annotation of candidate regions

First, we investigated genes in the proximity of candidate SNPs identified by GEAs and GWAS respectively. For each dataset and candidate SNP, we used the *Acropora millepora* v3 reference genome annotation to identify genes located within ± 10 kb and their predicted protein function. We chose this distance because it is approximately the minimum linkage disequilibrium threshold (*r*^2^ < 0.1) across the four *A.* cf. *spathulata* populations (Supplementary Fig. 2).

#### Expression data of candidate genes

We retrieved gene expression data from the meta-analysis of Dixon et al. ^36^ which compiled transcriptomic data from 18 studies of *Acropora* corals under heat stress. We used this dataset to categorize genes of interest within four categories following Selmoni et al. ^40^. Genes were classified as “up-regulated” under heat stress if the meta-analysis adjusted *P* values were < 0.01 and log-Fold change in expression was positive, “down-regulated” if *P* values were < 0.01 and log-Fold was negative, “no change” if *P* values were >0.01 and “no data” if the gene was absent from the meta-analysis.

#### GO enrichment analyses

Coding sequences from the reference genome annotation were functionally annotated for Gene Ontology (GO) Biological Process terms using INTERPROSCAN v109.0^139^. The GO hierarchy was obtained using the R package GO.db v3.18^140^ and GO annotations were propagated to all ancestral terms. Genes located within ±10 kb of SNPs represented in each population-specific dataset were used to define the background gene set for enrichment analyses. Enrichment analyses were performed for each GEAs and GWAS results using the R package setRank v1.1 ^141^, retaining significantly enriched GO terms with *P* < 0.01 and adjusted *P <* 0.05. This approach leverages gene annotations ranked by significance, enabling us to assess enrichment for specific molecular functions even when individual loci do not reach genome-wide significance.

### Comparison of heat adaptation signals across populations and thermal exposures

#### Repeated GWAS and GEAs signals across populations

To compare genetic variants putatively involved in local adaptation (GEAs) or underlying heat tolerance traits (GWAS) among populations, individual SNP-level *P* values from each analysis were aggregated within 10-kb windows using the weighted-Z Analysis (WZA)^56^. This method leverages LD among SNPs to increase statistical power and reduce noise arising from sampling variation and genotyping errors. The window size was selected based on the rate of LD decay within each population (Supplementary Fig. 2) following the author’s recommendation, and we also ran the analysis using windows of 5 and 20 kb for comparison (see Supplementary Methods 1.10 for a detailed description of the WZA method). Prior to calculating WZA Z-scores (Z_WZA_), the 5% of windows with the highest SNP densities were down sampled to the 95^th^ percentile of the genome-wide SNP density distribution to account for extreme variation in SNP density. We then tested for repeated signals across populations in both the GEA and GWAS of acute chlorophyll ED25 using PicMin^57^, a method based on order statistics that tests whether genomic windows show a non-random shift towards stronger signals across multiple populations. PicMin was ran using 100,000 replicate draws and resulting *P* values were corrected for FDR (Benjamini-Hochberg correction). Windows were considered significant if they had *Q* < 0.1 and showed overlapping signals across all three populations. Next, to identify potential repeated signals across populations occurring within the same genes but distinct genomic regions (e.g., paralogs or separate genomic windows within genes larger than 10 kb), we repeated the analysis at the gene level. For this analysis, SNP *P* values were aggregated using the WZA method for each gene sequence ±500 bp. After conversion of genes Z_WZA_ to empirical *P* values, the minimum empirical *P* value among putative paralogs was retained for each gene and corrected for the number of paralogs using a Dunn-Sidak correction, following^57,86^. We then applied the same PicMin analysis to test for genes showing repeated signals across populations. Finally, we investigated functional parallelism by comparing enriched sets of Gene Ontology (GO) biological processes across populations using GO-Compass^142^.

#### Comparison of the genetic architecture across heat tolerance traits

To investigate whether the same genetic variants or genomic regions underlie distinct heat tolerance traits, we compared GWAS results for acute chlorophyll ED25, *in situ* bleaching and *in situ* mortality in the central/northern population. First, we assessed correlations between SNP effect sizes for each pair of traits. We then assessed the overlap among the most strongly associated SNPs using different *P* values thresholds (1 × 10^-3^, 1 × 10^-4^, 1 × 10^-5^). For each threshold, the observed number of SNPs shared between trait pairs was compared with a null distribution generated from 100 GWAS models in which phenotypic values were randomly permuted, and empirical *P* values were calculated to assess whether the observed overlap exceeded that expected by chance. We applied the same approach at the genomic-window level using WZA results, comparing the number of shared significant 10-kb windows after FDR correction (α = 0.05 and 0.01) with the corresponding null distributions.

#### Congruent GEA and GWAS signals within populations

We looked for genomic regions and variants showing congruent associations with both heat tolerance phenotypes and thermal gradients in the central/northern GBR and New Caledonia populations were both GEA and GWAS analyses were performed. First, we converted 10-kb genomic windows Z_WZA_-scores into empirical *P* values and tested for significant overlap between the most strongly associated windows in the GEA and GWAS analyses (empirical *P* values < 0.05) using hypergeometric tests. Second, among SNPs showing moderate associations with one heat tolerance trait (GWAS, *P* value < 1 × 10^-3^) we tested if they were also identified as outliers in the GEA (FDR < 0.05).

### Genomic prediction of heat tolerance

We evaluated the accuracy of genomic prediction for heat-tolerance traits in *A*. cf. *spathulata* using several approaches. First, following previous coral studies^21,31^ we calculated polygenic risk scores (PRS) from GWAS effect sizes (Supplementary Methods 1.11). PRS provided limited predictive variance and did not improve prediction beyond environmental and symbiont covariates (Supplementary Fig. 21). Because GWAS effect size estimates from small sample sizes can be inflated, reducing their transferability to independent datasets^103^, we also tested genomic prediction methods based on the infinitesimal model. These methods, analogous to ridge regression, jointly estimate the effects of all SNPs under the assumption that they share a common variance, shrinking effect estimates toward zero and thereby reducing overfitting and prioritizing predictive accuracy^104^. These methods are widely used in agriculture to produce genomic estimated breeding values (GEBV)^26^ and increasingly applied to wild populations^104^ but have not previously been applied to corals.

First, we evaluated the predictive accuracy of genome-wide markers alone. Genomic prediction models were fitted for the continuous traits acute Chlorophyll ED25 and *in situ* Bleaching (MIG) using the mixed.solve function implemented in the R package rrBLUP v4.6.3^143^, with the following model:

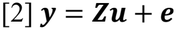

***y*** is the vector of phenotypic observations, ***Z*** is the *n* × *m* matrix of genotypes (where *n* = number of individuals, *m* = number of markers), ***u*** is a vector of random marker effects with 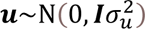 where ***I*** is an *n* × *n* identity matrix, and ***e*** is the vector of residuals error with 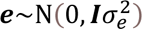. The ridge penalty term 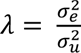 controls the degree of shrinkage applied to marker-effect estimates, constraining their magnitude towards zero to reduce overfitting and account for linkage disequilibrium among markers.

For the binary trait *in situ* mortality, we used the R package BGLR v1.1.4^144^ to fit ordinal Bayesian ridge regressions (‘BRR’ model). The model was run for 12000 iterations with a burn-in of 2,000 iterations and a thinning interval of 5 to sample from the posterior distribution of marker effects. For each model, predictive accuracy was evaluated using 20 × 5-fold cross-validation. In each of 20 replicates, individuals were randomly partitioned into five folds, with four folds used for training and the remaining fold for testing and this was repeated across all five folds. Predictive performance was assessed in the test sets using Pearson’s correlation (*R*) and predictive variance (*R*²) between GEBV and observed values for Chlorophyll ED25 and bleaching (MIG). For mortality, predictions were obtained on the latent liability scale and used to calculate the area under the receiver operating characteristic curve (AUC).

Second, we assessed the additional predictive accuracy provided by GEBV beyond that of environmental and symbiont covariates associated with heat tolerance traits (Supplementary Table 11). These covariates were progressively added as fixed effects to the in four rrBLUP or BGLR models, as appropriate for each trait, with one covariate added at a time. The fifth model included all covariates as fixed effect, and GEBV estimated from markers random effects:

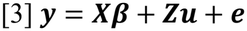

***X*** is a matrix of covariates and ***β*** a vector of fixed effects with other terms as defined in model [2]. Predictive accuracy between observed phenotypes and GEBV and was evaluated using the same cross-validation framework. Differences in predictive variance (*R*²) between nested models were tested using paired Wilcoxon signed-rank test. For acute Chlorophyll ED25 the five nested models, progressively included (1): First two environmental PCs, (2) Colony Depth, (3) DHW at time of sampling, (4) Two Symbiont PCs, and (5) GEBV. For *in situ* bleaching the nested models included (1) Maximum DHW and SST prior survey, (2) First two environmental PCs, (3) Colony Depth, (4) Two Symbiont PCs, and (5) GEBV. For *in situ* mortality the nested models included (1) Maximum DHW and SST during the MHW, (2) First two environmental PCs, (3) Colony Depth, (4) Two Symbiont PCs, and (5) GEBV.

Finally, we evaluated whether prioritizing GEA candidates improve genomic prediction for heat-tolerance traits in the central/northern population (GEBV-GEA). We first identified SNPs showing robust associations independent of sampling design by repeating the RDA using a leave-one-reef-out and retaining only the union of SNPs detected as outliers (FDR < 0.01) in all 12 models in the genotype matrix used for genomic prediction (*m* = 46). We then performed LD clumping in plink (*r*² > 0.5 within 25 kb), retaining the SNP with the lowest mean *P* value across models as the index SNP for each LD block (*m* = 39). Predictive accuracy was then evaluated for genetic effects alone using model [2], with ***Z*** restricted to this set of 39 markers, and in combination with fixed environmental and symbiont covariates using model [3], following the cross-validation procedure described above. To assess whether these markers improved predictive accuracy within reefs, we repeated the same approach, including reef site as a fixed effect in model [3] (thereby accounting for any between-reef phenotypic variation).

## Data availability

Raw sequence data for the whole genome sequencing (WGS) are available through NCBI (BioProject PRJNA1390968 and BioProject PRJNA1357023) and associated sample metadata and pictures can be accessed on GEOME (https://n2t.net/ark:/21547/R2658 and https://n2t.net/ark:/21547/R2650). VCF files will be deposited in the European Variation Archive (EVA) at EMBL-EBI and made publicly available upon publication. Environmental and phenotypic data, including raw measurements and re-analysed heat tolerance metrics, are available on GitHub and will be archived on Zenodo upon publication.

## Code availability

All original code and scripts to reproduce the analysis are available on GitHub (https://github.com/hde08/Aspat_Assoc_studies) and will be archived on Zenodo upon publication.

## Acknowledgements

Work undertaken in Australia was supported by the Reef Restoration and Adaptation Program funded by the partnership between the Australian Government’s Reef Trust and the Great Barrier Reef Foundation. Work in New Caledonia was supported by CNRS and IRD fundings and was part of the WINREEF (Reef Resilient Initiative/Neo Caledonia Biodiversity Agency funding) and ReCoVer (Pacific Funds) projects. Sampling at CB was conducted with the support of the French Navy aboard the vessel *D’Entrecasteaux*. H.D. was supported by a PhD scholarship from ED129 at Sorbonne University. We thank the Traditional Owners of the Great Barrier Reef and New Caledonia reefs for their free prior and informed consent to undertake coral sampling in their Sea Country. We thank the government of New Caledonia for granting permission to conduct coral sampling within the Natural Park of the Coral Sea, as well as the South Province and North Province. We thank Samantha Goyen, Riverside Marine Cruise crew members and numerous AIMS staff and volunteers for their support while collecting on the GBR. We thank the French National Navy, Mahé Dumas, Bertrand Bourgeois, William Roman, Jordi Giraud and Martin Nguyen for their help while collecting in Chesterfield-Bellona atolls and New Caledonia Grande Terre. We thank the staff of the Noumea Aquarium des Lagons, and in particular Hugues Gossuin for their assistance with the design and construction of the experimental system. We thank Molly Przeworski and Arjun Sai Krishnan for providing the reference genome assembly.

## Authors contributions

E.J.H., G.L., H.D., L.K.B. and V.B.L. conceived the research. G.L., H.D., O.C. and V.B.L conceived and built the experimental system in New Caledonia. E.J.H., G.L., H.D., L.K.B., M.S.N., O.S., V.B.L. and V.M. performed the DNA sampling and acquired the acute stress phenotypic data. A.S.G., E.J.H., H.D., M.N. and V.M acquired the *in situ* phenotypic data during the natural marine heatwave. H.D. analysed the data supported by C.R., E.J.H., L.B., G.L. and V.B.L. H.D. wrote the first draft version of the manuscript which was critically revised by all co-authors. All authors read and approved the final manuscript.

## References

1 Souter, D. et al. Status of coral reefs of the world: 2020. Global Coral Reef Monitoring Network (GCRMN) and International Coral Reef Initiative (ICRI) (2021). 10.59387/WOTJ9184

2 Riegl, B. et al. Population collapse dynamics in *Acropora downingi*, an Arabian/Persian Gulf ecosystem-engineering coral, linked to rising temperature. Global change biology 24, 2447–2462 (2018).

3 Manzello, D. P. et al. Heat-driven functional extinction of Caribbean *Acropora* corals from Florida’s Coral Reef. Science 390, 361–366 (2025).

4 Thompson, A. M. et al. Acute heat stress and the extirpation of a threatened coral species from a remote, subtropical reef system. Coral Reefs, 1–8 (2025).

5 Lachs, L. et al. Natural selection could determine whether *Acropora* corals persist under expected climate change. Science, eadl6480 (2024).

6 Bozec, Y.-M. et al. A rapidly closing window for coral persistence under global warming. Nature Communications 16, 9704 (2025).

7 Richards, T. J. et al. Moving beyond heritability in the search for coral adaptive potential. Global Change Biology 29, 3869–3882 (2023).

8 van Woesik, R. et al. Coral-bleaching responses to climate change across biological scales. Global Change Biology 28, 4229–4250 (2022).

9 Bairos-Novak, K. A.-O., Hoogenboom, M. A.-O., van Oppen, M. A.-O. & Connolly, S. A.-O. Coral adaptation to climate change: Meta-analysis reveals high heritability across multiple traits. Global Change Biology 27, 5694–5710 (2021).

10 Howells, E. J., Bay, L. K. & Bay, R. A. Identifying, Monitoring, and Managing Adaptive Genetic Variation in Reef-Building Corals under Rapid Climate Warming. in Coral Reef Conservation and Restoration in the Omics Age (eds Madeleine J. H. van Oppen & Manuel Aranda Lastra) 55–70 (Springer International Publishing, 2022).

11 Howells, E. J. et al. Marine heatwaves select for thermal tolerance in a reef-building coral. Nature Climate Change (2025). 10.1038/s41558-025-02381-3

12 Thomas, L. et al. Mechanisms of thermal tolerance in reef-building corals across a fine-grained environmental mosaic: lessons from Ofu, American Samoa. Frontiers in Marine Science 4, 434 (2018).

13 Humanes, A. et al. Within-population variability in coral heat tolerance indicates climate adaptation potential. Proceedings of the Royal Society B 289, 20220872 (2022).

14 Carlson, S. M., Cunningham, C. J. & Westley, P. A. Evolutionary rescue in a changing world. Trends in ecology & evolution 29, 521–530 (2014).

15 Grottoli, A. G. et al. Future of coral bleaching research. BioScience, biaf066 (2025).

16 McClanahan, T. et al. Diversification of refugia types needed to secure the future of coral reefs subject to climate change. Conservation Biology (2023).

17 Howe-Kerr, L. & Quigley, K. Integrating an Eco-Evolutionary Perspective for Coral Reef Resistance Into Global Conservation Planning and Policy. Conservation Letters 18, e13108 (2025).

18 Bay, L. K., et al. CORDAP R&D Technology Roadmap for Understanding the Natural Adaptation and Assisted Evolution of Corals to Climate Change. CORDAP, 44 pp. (2023).

19 Dixon, G. B. et al. Genomic determinants of coral heat tolerance across latitudes. Science 348, 1460–1462 (2015).

20 Bay, R. A. & Palumbi, S. R. Multilocus adaptation associated with heat resistance in reef-building corals. Current Biology 24, 2952–2956 (2014).

21 Fuller, Z. L. et al. Population genetics of the coral *Acropora millepora*: Toward genomic prediction of bleaching. Science 369 (2020).

22 Metheringham, C. L. et al. Rapid polygenic adaptation in a wild population of ash trees under a novel fungal epidemic. Science 388, 1422–1425 (2025).

23 Wu, X. et al. Rapid adaptation and extinction in synchronized outdoor evolution experiments of *Arabidopsis*. Science 391, eadz0777 (2026). 10.1126/science.adz0777

24 Prata, K. E., Crandall, E. D., Gilmour, J. P., Treml, E. A. & Riginos, C. Reproductive mode predicts generational dispersal distances and local effective population sizes in corals. bioRxiv Preprint at 10.64898/62026.64812.64802.770094 (2026).

25 Tam, V. et al. Benefits and limitations of genome-wide association studies. Nature Reviews Genetics 20, 467–484 (2019).

26 Wray, N. R., Kemper, K. E., Hayes, B. J., Goddard, M. E. & Visscher, P. M. Complex trait prediction from genome data: contrasting EBV in livestock to PRS in humans: genomic prediction. Genetics 211, 1131–1141 (2019).

27 Selmoni, O., Bay, L. K., Exposito-Alonso, M. & Cleves, P. A. Finding genes and pathways that underlie coral adaptation. Trends in Genetics 40, 213–227 (2024).

28 Lasky, J. R., Josephs, E. B. & Morris, G. P. Genotype–environment associations to reveal the molecular basis of environmental adaptation. The Plant Cell 35, 125–138 (2023).

29 Jin, Y. K. et al. Genetic markers for antioxidant capacity in a reef-building coral. Science Advances 2, e1500842 (2016).

30 Yeaman, S. Evolution of polygenic traits under global vs local adaptation. Genetics 220, iyab134 (2022).

31 Fifer, J. E. et al. Rapid Evolution in a Coral Population Following a Mass Mortality Event. Evolutionary Applications 19, e70198 (2026).

32 Bay, R. A. & Guerrero, L. Can genomes predict coral bleaching? Science 369, 249–250 (2020).

33 Westbrook, J. W. et al. Genomic approaches to accelerate American chestnut restoration. Science 391, 730–735 (2026).

34 Cheruiyot, E. K. et al. Functionally prioritised whole-genome sequence variants improve the accuracy of genomic prediction for heat tolerance. Genetics Selection Evolution 54, 17 (2022).

35 Schmidt, T. L., Thia, J. A. & Hoffmann, A. A. How can genomics help or hinder wildlife conservation? Annual Review of Animal Biosciences 12, 45–68 (2024).

36 Dixon, G., Abbott, E. & Matz, M. Meta-analysis of the coral environmental stress response: *Acropora* corals show opposing responses depending on stress intensity. Molecular Ecology 29, 2855–2870 (2020).

37 Barghi, N., Hermisson, J. & Schlötterer, C. Polygenic adaptation: a unifying framework to understand positive selection. Nature Reviews Genetics 21, 769–781 (2020).

38 Stern, D. L. The genetic causes of convergent evolution. Nature Reviews Genetics 14, 751–764 (2013).

39 Conte, G. L., Arnegard, M. E., Peichel, C. L. & Schluter, D. The probability of genetic parallelism and convergence in natural populations. Proceedings of the Royal Society B: Biological Sciences 279, 5039–5047 (2012).

40 Selmoni, O., Cleves, P. A. & Exposito-Alonso, M. Global coral genomic vulnerability explains recent reef losses. Nature Communications (2025).

41 McLachlan, R. H., Price, J. T., Solomon, S. L. & Grottoli, A. G. Thirty years of coral heat-stress experiments: A review of methods. Coral Reefs 39, 885–902 (2020).

42 Lachs, L. et al. Choice of traits defines the scope for assisted evolution of corals under climate change. Current Biology (2026). 10.1016/j.cub.2026.03.055

43 Humanes, A. et al. Selective breeding enhances coral heat tolerance to marine heatwaves. Nature Communications 15, 8703 (2024).

44 Denis, H. et al. Contrasting population structures of reef-building corals and their algal symbionts inform adaptive potential across the western Pacific. Current Biology (2026).

45 Wellenreuther, M. & Bernatchez, L. Eco-evolutionary genomics of chromosomal inversions. Trends in ecology & evolution 33, 427–440 (2018).

46 Zhang, J. et al. Chromosomal inversions harbour excess mutational load in the coral, *Acropora kenti*, on the Great Barrier Reef. Molecular Ecology 33, e17468 (2024).

47 Schneller, N. M., Strugnell, J. M., Field, M. A., Johannesson, K. & Cooke, I. Putting Structural Variants Into Practice: The Role of Chromosomal Inversions in the Management of Marine Environments. Molecular ecology, e17776 (2025).

48 Evensen, N. R. et al. The Coral Bleaching Automated Stress System (CBASS): A low-cost, portable system for standardized empirical assessments of coral thermal limits. Limnology and Oceanography: Methods (2023).

49 Denis, H. et al. Thermal tolerance traits of individual corals are widely distributed across the Great Barrier Reef. Proceedings B 291, 20240587 (2024).

50. Naugle, M., et al. Rapid heat stress assays predict survivors of coral bleaching. Research Square, Preprint at 10.21203/rs.21203.rs-7863661/v7863661 (2025).

51 Visscher, P. M. et al. Statistical power to detect genetic (co) variance of complex traits using SNP data in unrelated samples. PLoS genetics 10, e1004269 (2014).

52 Napoli, E. et al. Wdfy3 regulates glycophagy, mitophagy, and synaptic plasticity. Journal of Cerebral Blood Flow & Metabolism 41, 3213–3231 (2021).

53 Stephan, J. S., Yeh, Y.-Y., Ramachandran, V., Deminoff, S. J. & Herman, P. K. The Tor and PKA signaling pathways independently target the Atg1/Atg13 protein kinase complex to control autophagy. Proceedings of the National Academy of Sciences 106, 17049–17054 (2009).

54 Morris, E. J. et al. Functional identification of Api5 as a suppressor of E2F-dependent apoptosis in vivo. PLoS genetics 2, e196 (2006).

55 Elder, H. et al. Genetic variation in heat tolerance of the coral Platygyra daedalea indicates potential for adaptation to ocean warming. Frontiers in Marine Science 9, 925845 (2022).

56 Booker, T. R., Yeaman, S., Whiting, J. R. & Whitlock, M. C. The WZA: A window-based method for characterizing genotype–environment associations. Molecular Ecology Resources 24, e13768 (2024).

57 Booker, T. R., Yeaman, S. & Whitlock, M. C. Using genome scans to identify genes used repeatedly for adaptation. Evolution 77, 801–811 (2023).

58 Stephens, T. G., Kulczyk, A. W. & Bhattacharya, D. Cosmopolitan gene families with known functions are hotspots for the evolution of novel genes in stony corals. Genome biology and evolution 18, evag072 (2026).

59 Moriyama, K. & Bonifacino, J. S. Pallidin is a component of a multi-protein complex involved in the biogenesis of lysosome-related organelles. Traffic 3, 666–677 (2002).

60 Hou, K. et al. Causal effects on complex traits are similar for common variants across segments of different continental ancestries within admixed individuals. Nature genetics 55, 549–558 (2023).

61 MacPherson, A. & Nuismer, S. L. The probability of parallel genetic evolution from standing genetic variation. Journal of evolutionary biology 30, 326–337 (2017).

62 Capblancq, T. & Forester, B. R. Redundancy analysis: A Swiss Army Knife for landscape genomics. Methods in Ecology and Evolution 12, 2298–2309 (2021).

63 Woolsey, E., Keith, S., Byrne, M., Schmidt-Roach, S. & Baird, A. Latitudinal variation in thermal tolerance thresholds of early life stages of corals. Coral Reefs 34, 471–478 (2015).

64 Forester, B. R., Jones, M. R., Joost, S., Landguth, E. L. & Lasky, J. R. Detecting spatial genetic signatures of local adaptation in heterogeneous landscapes. Molecular ecology 25, 104–120 (2016).

65 Hoban, S. et al. Finding the genomic basis of local adaptation: pitfalls, practical solutions, and future directions. The American Naturalist 188, 379–397 (2016).

66 Rumberger, C. et al. Selection Over Small and Large Spatial Scales in the Face of High Gene Flow. Molecular Ecology 34, e17700 (2025).

67 Helgoe, J., Davy, S. K., Weis, V. M. & Rodriguez-Lanetty, M. Triggers, cascades, and endpoints: connecting the dots of coral bleaching mechanisms. Biological Reviews 99, 715–752 (2024).

68 Grau-Bové, X. et al. Cell-resolved transcriptional responses during heat-induced coral bleaching and recovery. bioRxiv, Preprint at 10.64898/62026.64807.64818.739195 (2026).

69 Pham, K. et al. Nuclear glutaredoxin 3 is critical for protection against oxidative stress-induced cell death. Free Radical Biology and Medicine 85, 197–206 (2015).

70 Lukosz, M. et al. Nuclear redox signaling. Antioxidants & redox signaling 12, 713–742 (2010).

71 Mayfield, A. B., Chen, Y.-J., Lu, C.-Y. & Chen, C.-S. The proteomic response of the reef coral *Pocillopora acuta* to experimentally elevated temperatures. Plos one 13, e0192001 (2018).

72 Muniz, J. R. et al. Molecular architecture of the ankyrin SOCS box family of Cul5-dependent E3 ubiquitin ligases. Journal of molecular biology 425, 3166–3177 (2013).

73 Staples, C. J. et al. MRNIP/C5orf45 interacts with the MRN complex and contributes to the DNA damage response. Cell reports 16, 2565–2575 (2016).

74 Cotta-Ramusino, C. et al. A DNA damage response screen identifies RHINO, a 9-1-1 and TopBP1 interacting protein required for ATR signaling. Science 332, 1313–1317 (2011).

75 Johnson, B. D., Schumacher, R. J., Ross, E. D. & Toft, D. O. Hop modulates Hsp70/Hsp90 interactions in protein folding. Journal of Biological Chemistry 273, 3679–3686 (1998).

76 Wagner, C. E., Wheeler, K. M. & Ribbeck, K. Mucins and their role in shaping the functions of mucus barriers. Annual review of cell and developmental biology 34, 189–215 (2018).

77 Barrett, R. D. & Schluter, D. Adaptation from standing genetic variation. Trends in ecology & evolution 23, 38–44 (2008).

78 Hohenlohe, P. A. & Magalhaes, I. S. The population genomics of parallel adaptation: lessons from threespine stickleback. in Population genomics: Marine organisms 249–276 (Springer, 2019).

79 Fang, B., Kemppainen, P., Momigliano, P., Feng, X. & Merilä, J. On the causes of geographically heterogeneous parallel evolution in sticklebacks. Nature ecology & evolution 4, 1105–1115 (2020).

80 Poore, H. A. et al. Repeated genetic divergence plays a minor role in repeated phenotypic divergence of lake-stream stickleback. Evolution 77, 110–122 (2023).

81 Schluter, D. & Conte, G. L. Genetics and ecological speciation. Proceedings of the National Academy of Sciences 106, 9955–9962 (2009).

82 Ravinet, M. et al. Shared and nonshared genomic divergence in parallel ecotypes of *Littorina saxatilis* at a local scale. Molecular ecology 25, 287–305 (2016).

83 Salmón, P. et al. Continent-wide genomic signatures of adaptation to urbanisation in a songbird across Europe. Nature Communications 12, 2983 (2021).

84 Orr, H. A. The genetic theory of adaptation: a brief history. Nature reviews genetics 6, 119–127 (2005).

85 Stern, D. B., Anderson, N. W., Diaz, J. A. & Lee, C. E. Genome-wide signatures of synergistic epistasis during parallel adaptation in a Baltic Sea copepod. Nature Communications 13, 4024 (2022).

86 Whiting, J. R. et al. The genetic architecture of repeated local adaptation to climate in distantly related plants. Nature ecology & evolution, 1–15 (2024).

87 Rennison, D. J. & Peichel, C. L. Pleiotropy facilitates parallel adaptation in sticklebacks. Molecular ecology 31, 1476–1486 (2022).

88 James, M. E. et al. Phenotypic and genotypic parallel evolution in parapatric ecotypes of Senecio. Evolution 75, 3115–3131 (2021).

89 Mellin, C. et al. Cumulative risk of future bleaching for the world’s coral reefs. Science Advances 10, eadn9660 (2024).

90 Soto, J., Pinilla, F., Olguín, P. & Castañeda, L. E. Genetic Architecture of the Thermal Tolerance Landscape in *Drosophila melanogaster*. Molecular Ecology 34, e17697 (2025).

91 Bubb, I. E., Watty, K., Johnston, L. & Schoepf, V. Acute heat-stress testing in coral bleaching research: a review of research using the Coral Bleaching Automated Stress System (CBASS). Coral Reefs, 1–23 (2026).

92 Luo, Y., Lorts, C. M., Lawrence-Paul, E. H. & Lasky, J. R. Experimental Validation of Genome-Environment Associations in *Arabidopsis*. Molecular ecology 34, e70129 (2025).

93 Lasky, J. R. et al. Genome-environment associations in sorghum landraces predict adaptive traits. Science advances 1, e1400218 (2015).

94 Lotterhos, K. E. The paradox of adaptive trait clines with nonclinal patterns in the underlying genes. Proceedings of the National Academy of Sciences 120, e2220313120 (2023).

95 Crispo, E. Modifying effects of phenotypic plasticity on interactions among natural selection, adaptation and gene flow. Journal of evolutionary biology 21, 1460–1469 (2008).

96 Guillaume, A. S. et al. Coral Genetic Structure in the Western Indian Ocean Mirrors Ocean Circulation and Thermal Stress History. Evolutionary Applications 19 (2026).

97 Meisenberg, C. et al. Ubiquitin ligase UBR3 regulates cellular levels of the essential DNA repair protein APE1 and is required for genome stability. Nucleic acids research 40, 701–711 (2012).

98 van Oppen, M. J. et al. Adaptation to reef habitats through selection on the coral animal and its associated microbiome. Molecular ecology 27, 2956–2971 (2018).

99 Kampinga, H. H. & Craig, E. A. The HSP70 chaperone machinery: J proteins as drivers of functional specificity. Nature reviews Molecular cell biology 11, 579–592 (2010).

100 Cleves, P. A., Strader, M. E., Bay, L. K., Pringle, J. R. & Matz, M. V. CRISPR/Cas9-mediated genome editing in a reef-building coral. Proc Natl Acad Sci U S A 115, 5235–5240 (2018). 10.1073/pnas.1722151115

101 Rellstab, C. & Keller, S. R. Can We Use Genomic Data to Predict Maladaptation to Environmental Change? Molecular Ecology Resources, e14059 (2024).

102 Turbek, S. P. et al. Historical DNA reveals climate adaptation in an endangered songbird. Nature climate change 13, 735–741 (2023).

103 Xiao, R. & Boehnke, M. Quantifying and correcting for the winner’s curse in genetic association studies. Genetic Epidemiology: The Official Publication of the International Genetic Epidemiology Society 33, 453–462 (2009).

104 McGaugh, S. E., Lorenz, A. J. & Flagel, L. E. The utility of genomic prediction models in evolutionary genetics. Proceedings of the Royal Society B 288, 20210693 (2021).

105 Yengo, L. et al. A saturated map of common genetic variants associated with human height. Nature 610, 704–712 (2022).

106 Abdellaoui, A., Yengo, L., Verweij, K. J. & Visscher, P. M. 15 years of GWAS discovery: realizing the promise. The American Journal of Human Genetics 110, 179–194 (2023).

107 Slavov, G. T., Macaya-Sanz, D., DiFazio, S. P. & Howe, G. T. Population structure limits the use of genomic data for predicting phenotypes and managing genetic resources in forest trees. Proceedings of the National Academy of Sciences 122, e2425691122 (2025).

108 Aase, K., Burnett, H. A., Jensen, H. & Muff, S. How accurate is genomic prediction across wild populations? Evolution 79, 2612–2628 (2025).

109 Drury, C. & Lirman, D. Genotype by environment interactions in coral bleaching. Proceedings of the Royal Society B 288, 20210177 (2021).

110 Pallares, L. F. et al. Dietary stress remodels the genetic architecture of lifespan variation in outbred *Drosophila*. Nature genetics 55, 123–129 (2023).

111 Exposito-Alonso, M., Burbano, H. A., Bossdorf, O., Nielsen, R. & Weigel, D. Natural selection on the *Arabidopsis thaliana* genome in present and future climates. Nature 573, 126–129 (2019).

112 Meziere, Z. et al. Connectivity differs by orders of magnitude among co-distributed corals, affecting spatial scales of eco-evolutionary processes. Science Advances 11, eadt2066 (2025).

113 Prata, K. E. et al. Some reef-building corals only disperse metres per generation. Proceedings B 291, 20231988 (2024).

114 Alemu, S. W. et al. Comparison of genomic prediction accuracies in dairy cattle lactation traits using five classes of functional variants versus generic SNP. Genetics Selection Evolution 57, 20 (2025).

115 Márquez-Luna, C. et al. Incorporating functional priors improves polygenic prediction accuracy in UK Biobank and 23andMe data sets. Nature Communications 12, 6052 (2021).

116 Ainsworth, T. D. et al. Rebuilding relationships on coral reefs: Coral bleaching knowledge-sharing to aid adaptation planning for reef users: Bleaching emergence on reefs demonstrates the need to consider reef scale and accessibility when preparing for, and responding to, coral bleaching. BioEssays, 2100048 (2021).

117 Bourne, D. G., Morrow, K. M. & Webster, N. S. Insights into the coral microbiome: underpinning the health and resilience of reef ecosystems. Annual Review of Microbiology 70, 317–340 (2016).

118 Roberts Kingman, G. A., et al. Predicting future from past: The genomic basis of recurrent and rapid stickleback evolution. Science Advances 7, eabg5285 (2021).

119 Baums, I. B. et al. Managing expectations for breeding “super corals”. OSFPreprints (2024). 10.31219/osf.io/vu45p

120 Crosbie, A., et al. On the nominal species of *Acropora* (Scleractinia: Acroporidae) described from eastern Australia. Invertebrate Systematics, IS26023 (2026).

121 Van der Auwera, G. A. & O’Connor, B. D. Genomics in the cloud: using Docker, GATK, and WDL in Terra. (O’Reilly Media, 2020).

122 Danecek, P. et al. The variant call format and VCFtools. Bioinformatics 27, 2156–2158 (2011).

123 Hofmeister, R. J., Ribeiro, D. M., Rubinacci, S. & Delaneau, O. Accurate rare variant phasing of whole-genome and whole-exome sequencing data in the UK Biobank. Nature genetics 55, 1243–1249 (2023).

124 Browning, B. L., Zhou, Y. & Browning, S. R. A one-penny imputed genome from next-generation reference panels. The American Journal of Human Genetics 103, 338–348 (2018).

125 Yang, J. et al. Common SNPs explain a large proportion of the heritability for human height. Nature genetics 42, 565–569 (2010).

126 Purcell, S. et al. PLINK: a tool set for whole-genome association and population-based linkage analyses. The American journal of human genetics 81, 559–575 (2007).

127 Jombart, T. adegenet: a R package for the multivariate analysis of genetic markers. Bioinformatics 24, 1403–1405 (2008).

128 Luu, K., Bazin, E. & Blum, M. G. pcadapt: an R package to perform genome scans for selection based on principal component analysis. Molecular ecology resources 17, 67–77 (2017).

129 Li, H. & Ralph, P. Local PCA shows how the effect of population structure differs along the genome. Genetics 211, 289–304 (2019).

130 Zhou, X. & Stephens, M. Efficient multivariate linear mixed model algorithms for genome-wide association studies. Nature methods 11, 407–409 (2014).

131 Liu, G., Strong, A. E. & Skirving, W. Remote sensing of sea surface temperatures during 2002 Barrier Reef coral bleaching. *Eos*, Transactions American Geophysical Union 84, 137–141 (2003).

132 Lachs, L., Donner, S., Edwards, A. J., Golbuu, Y. & Guest, J. Higher spatial resolution is not always better: evaluating satellite-sensed sea surface temperature products for a west Pacific coral reef system. (2024).

133 Hughes, T. P. et al. Global warming and recurrent mass bleaching of corals. Nature 543, 373–377 (2017).

134 Meziere, Z. et al. Genomic repeatability and predictability of local (mal)adaptation in a reef-building coral. bioRxiv, Preprint at 10.64898/62026.64801.64817.700041 (2026).

135 Legendre, P. & Anderson, M. J. Distance-based redundancy analysis: testing multispecies responses in multifactorial ecological experiments. Ecological monographs 69, 1–24 (1999).

136 Forester, B. R., Lasky, J. R., Wagner, H. H. & Urban, D. L. Comparing methods for detecting multilocus adaptation with multivariate genotype–environment associations. Molecular ecology 27, 2215–2233 (2018).

137 Oksanen, J. et al. Package ‘vegan’. Community ecology package, version 2, 1–295 (2013).

138 François, O., Martins, H., Caye, K. & Schoville, S. D. Controlling false discoveries in genome scans for selection. Molecular ecology 25, 454–469 (2016).

139 Jones, P. et al. InterProScan 5: genome-scale protein function classification. Bioinformatics 30, 1236–1240 (2014).

140 Carlson, M., Falcon, S., Pages, H. & Li, N. GO. db: A set of annotation maps describing the entire Gene Ontology. R package version 3, 10.18129 (2019).

141 Simillion, C., Liechti, R., Lischer, H. E., Ioannidis, V. & Bruggmann, R. Avoiding the pitfalls of gene set enrichment analysis with SetRank. BMC bioinformatics 18, 151 (2017).

142 Harbig, T., Paz, M. W. & Nieselt, K. GO-Compass: Visual Navigation of Multiple Lists of GO terms. in Computer Graphics Forum. 271–281 (Wiley Online Library).

143 Endelman, J. B. Ridge regression and other kernels for genomic selection with R package rrBLUP. The plant genome 4 (2011).

144 Pérez, P. & de Los Campos, G. Genome-wide regression and prediction with the BGLR statistical package. Genetics 198, 483–495 (2014).

