## Supplemental materials for "Recalibrating expectations for GWAS and genomic prediction of heat tolerance in corals"

Correspondence denis.hugo08@gmail.com


**This PDF file includes :**

Supplementary Methods 1 to 11

Supplementary Figures 1 to 43

Supplementary Tables 1 to 11

**1. Supplementary Methods ... 3**

- 1.1 Effect of haplotypes clusters on heat tolerance traits ... 3
- 1.2 Estimation of expected accuracy of genomic prediction ... 3
- 1.3 Imputation accuracy ... 3
- 1.4 Acute heat stress assays system in New Caledonia ... 5
- 1.5 Justification of acute heat tolerance phenotypic traits ... 6
- 1.6 Computation and choice of acute heat tolerance metrics ... 7
- 1.7 Sensitivity of GWAS results to models and covariates choice ... 7
- 1.8 GWAS with multiple populations ... 9
- 1.9 GWAS power analysis ... 9
- 1.10 WZA method ... 10
- 1.11 Genomic prediction based on polygenic risk scores ... 11

**2. Supplementary Figures ... 12**

**3. Supplementary Tables ... 52**

### 1. Supplementary Methods

#### 1.1 Effect of haplotypes clusters on heat tolerance traits

Given the potential role of inversions and other structural variants in adaptation, we investigated whether haplotypes in the R9 outlier region, which exhibited strong clustering into three haplotype groups in the GBR populations, were associated with variation in heat tolerance. We tested for differences in acute Chlorophyll ED25 and in situ bleaching (MIG) among the three ($k = 3$) haplotype groups using one-way ANOVA, with haplotype group included as a categorical predictor. For mortality, a binomial generalized linear model (GLM) was used to test for differences in mortality among the three haplotype groups. Across all analyses, we found no significant association between haplotype group and any of the measured heat-tolerance traits (Supplementary Fig. 9). We repeated the analyses using $k = 9$ haplotype groups, which similarly revealed no significant differences among haplotypes.

#### 1.2 Estimation of expected accuracy of genomic prediction

To assess whether the genomic prediction accuracy obtained across traits was consistent with expectations given the genetic structure of the central/northern population (with the largest sample size), and to estimate the sample sizes required to achieve a given predictive accuracy, we calculated the expected predictive variance, $E(R^2)$, under different SNP-based heritability ($h^2_{SNP}$, to account for uncertainty in our estimates), sample sizes ($N$), and numbers of independent SNPs ($M$) following Wray et al. [1]:

$$\mathrm{E}(R^2) \approx \frac{h^2_{SNP}}{1 + M/(N \times h^2_{SNP})}$$

$M$ was estimated as the total number of SNPs divided by the mean LD score, calculated using 1-Mb windows in LDSC v1.0.1[2].

#### 1.3 Imputation accuracy

The detection of genomic regions underlying phenotypic traits and/or local adaptation generally relies on a trade-off between marker (SNP) resolution and genotype accuracy. We assessed the effect of different SNP missingness filters (MISS < 10%, 20%, 30%), genotype quality filters (GQ > 20 and GQ > 15 corresponding to a 1% and 3.16% expected error rate respectively)[3] and imputation methods (phasing and imputation with Beagle v5.5[4] in one step, or phasing with Shapeit5[5] followed by imputation with Beagle) on the accuracy of genotype imputation. Beagle was preferred over other existing imputation algorithms because no reference haplotype panel was available for this coral species, and other methods (e.g., STITCH[6]) are specifically designed for low coverage sequencing data. Because high-coverage sequencing data were unavailable for validating imputation accuracy, we performed an *in silico* down sampling approach. We selected 10–20 individuals per population with the lowest missingness and masked a random proportion of genotypes (10% up to the highest observed missingness across individuals). These down sampled individuals were then re-imputed alongside the remaining samples and compared to their original high-confidence genotypes. To minimize bias from errors in original genotype calling, only sites with GQ > 20 were masked. Imputation accuracy was assessed using dosage $R^2$, non-reference concordance[7], and concordance between called and imputed genotypes across genotype classes (homozygous reference, homozygous alternate, and heterozygous; Supplementary Fig. 26) across all sites, and stratified by MAF classes.

We observed substantially lower imputation accuracy under stricter genotype quality filtering (GQ > 20; $R^2$ = 0.80 [0.64–0.93], mean [range]) compared with more permissive filtering (GQ > 15; $R^2$ = 0.90 [0.82–0.94]; Supplementary Fig. 26A), likely reflecting higher marker density and improved inference of the most probable haplotype paths with more lenient filters. Phasing genotypes using Shapeit5 prior to imputation with Beagle also provided a small improvement in dosage $R^2$ and NRC for NC and CB populations and no significant changes for the two GBR populations (Supplementary Fig. 26A). With a GQ > 15 filter and Shapeit5+Beagle imputation, a pre-imputation SNP missingness threshold of 30% substantially improved dosage $R^2$ and non-reference concordance (NRC) in the two GBR populations compared with stricter 10% and 20% thresholds (Supplementary Fig. 26B). In contrast, the reduction in $R^2$ between the 20% and 30% missingness thresholds was modest in the NC and CB populations (<0.02), motivating the use of the 30% threshold for the final imputation. Finally, we observed no significant correlation between the proportion of masked sites per sample and dosage $R^2$, indicating accurate imputation of missing genotypes even in samples with the highest missingness (Supplementary Fig. 26C). As expected non reference concordance increased after filtering out rare variants (Supplementary Fig. 26D,E) and a MAF > 0.05 threshold was selected, as it approached the asymptote in minor homozygous and heterozygous concordance.

#### 1.4 Acute heat stress assays system in New Caledonia

The experimental system used to conduct acute heat stress assays consisted of replicate 30-L PVC tanks supplied with 0.5 $L.min^{-1}$ of unfiltered seawater (corresponding to a 22-fold daily turnover) directly pumped from the ocean using a 1260 2400$L.h^{-1}$ pump (EHEIM GmbH & Co.KG). The temperature of experimental tanks was controlled through upstream homogenization tanks heated using Eliwell EWDR983 controllers connected to thermal probes and heating resistors (HT300, Tetra and Pro Temp s300, JBL and PVLC 4500 W resistors) that filled experimental tanks with heated seawater using Hydor Seltz L pumps. Experimental tanks were equipped with white/blue LED lighting (Maxspect RSX 200) to supply ~ 250 µmol photons. $m^{-2}.s^{-1}$ with a diurnal light regime timed to *in situ* conditions (11:13). Current pumps (WP100, Tetra) maintained a 5–20 $cm.s^{-1}$ flow rate within tanks and temperatures were recorded at 5-min interval with Hobo loggers (Onset, US).

Of the 157 colonies collected in New Caledonia that passed genotype quality filters, 133 had 12 additional nubbins collected concurrently with DNA sampling that were used for subsequent acute heat tolerance phenotyping. Upon collection, nubbins were transported back to the experimental system set up at the Noumea Aquarium des Lagons in a cooler filled with sea water. Water was exchanged multiple times during the transport to avoid introducing additional stress and hypoxia. Upon arrival at the aquarium, fragments were mounted on racks and maintained overnight in ambient seawater conditions, and heat stress assays commenced the following day at 11:00 am, following the protocol used in the GBR experiments[8]. Similar temperature treatments of +0, +3, +6, and +9 °C above the local reef MMM were applied to induce increasing levels of heat stress (three replicate tanks per treatment, one replicate nubbin per tank). Experimental temperature profiles closely matched those of the GBR and target temperatures (mean $\Delta T$ = 0.26 °C; Supplementary Table 7). Due to the lack of available hyperspectral imaging camera in NC, the intensity of the red channel (RedInt) from conventional RGB images was used as a proxy for chlorophyll content. This proxy has been developed and validated in independent studies[9]. Photographs were taken of individual coral fragments 11h after the end of the temperature ramp-down using a Canon EOS700D camera with EF-S 18–200 mm f3.5/5.6 IS lens on a black background including a grey colour scale for exposure correction. Fragments were immediately frozen after taking photographs. Photographs exposure and colour was corrected in two steps using a custom MATLAB script modified from Winters et al. [9]. First, exposure was standardised along vertical and horizontal directions within images using the homogenous black background as a reference. Second, exposure was standardised across images using the grey reference scale and following the ‘Post hoc’ methods described in Winters et al. [9]. Pixels corresponding to the coral fragments were masked using a custom ImageJ script and the median red channel intensity of each fragment was extracted from standardised images.

As for the NDVI proxy, we validated the accuracy of the RedInt proxy against conventional spectrophotometric measurements of chlorophyll content. For this purpose, coral tissues from a subset of 60 nubbins from 5 colonies were separated from the skeleton using the air pick method[10]. Symbiodiniaceae cells were released in 0.1 µm filtered seawater through manual homogenization with a potter tissue grinder. Three 10mL replicates of the tissue homogenate were centrifuged (6000 g, 10 min) and the supernatant removed. The pellet containing pigments was extracted in 99% acetone (24 h, 4 °C). The total concentration of chlorophyll a (Chla), chlorophyll c2 (Chlc2) and total chlorophyll were calculated from absorbance measurements taken with a spectrophotometer (UV-Visible Evolution 201, THERMO, 2014) according to Jeffrey and Humphrey [11]. Chlorophyll content was normalised to seawater volume and nubbins’ surface area estimated with the paraffin method which is considered to match the accuracy of computer tomography (CT) for the *Acropora* genus[12]. We observed a strong inverse correlation between the median RedInt and chlorophyll-a content ($R = -0.92$, $P < 0.001$; Supplementary Fig. 11). To facilitate interpretation, red channel intensity was expressed as the invert value $255\text{-median}_{\text{Red}}$.

#### 1.5 Justification of acute heat tolerance phenotypic traits

To date, most studies using acute heat stress assays (<24 h) to conduct standardized, high-throughput phenotyping of corals have relied on the maximum photosynthetic efficiency of algal symbionts photosystem II ($F_v/F_m$) as a proxy for heat tolerance[13-15]. However, evidence supporting the heritability of this trait and its relevance for evolutionary adaptation to longer natural marine heatwaves remain scarce. A recent study suggested a low heritability of acute $F_v/F_m$ ($h^2 = 0.14$) in *Acropora* aff. *digitifera* and no genetic correlation with a composite index of bleaching and survival to short-term and long-term heatwaves[16]. In addition, a study on three *Acropora* species (including *Acropora* cf. *spathulata* acute heat stress assay data and *in situ* data from the present study) found no predictive power of acute $F_v/F_m$ for bleaching and mortality during the moderate 2023–2024 marine heatwave, and low consistency in colony rankings over time[17]. Conversely, acute NDVI provided a modest improvement in predicting *in situ* colony mortality and showed greater consistency in colony rankings across time points. Finally, to assess the suitability of each trait for GWAS, we quantified the proportion of variation in $F_v/F_m$ and NDVI measurements from the GBR[8], and RedInt measurements from NC attributable to differences among colonies using linear mixed effect models implemented in the *R* package lme4[18]. For each temperature treatment, variance in each trait was partitioned among reefs, colonies, and residual error using the following model.

$$Y_{ijk} = \beta_0 + b_i + b_{j(i)} + \varepsilon_{ijk}$$

Where $Y_{ijk}$ is the trait value measured on fragment $k$ from colony $j$ at reef $i$, $\beta_0$ is the intercept, $b_i$ the random effect of reef, $b_{j(i)}$ the random effect of colony nested within reef and $\varepsilon_{ijk}$ the residual error. Across all temperature treatments, residual variance exceeded variance attributable to differences among colonies for $F_v/F_m$, indicating low repeatability among replicate fragments from the same colony (Supplementary Table 2). In contrast, repeatability of NDVI and RedInt was high in treatments MMM, MMM+3 °C and MMM+6 °C. These results suggest that chlorophyll-based traits capture more stable colony-level differences and are therefore likely to provide greater power for GWAS. This is particularly relevant in coral species with horizontal acquisition of algal symbionts from the environment[19], where heritability of traits primarily reflecting stress response from the symbionts ($F_v/F_m$) might be low. Based on these observations, we focused our GWAS on the chlorophyll trait.

#### 1.6 Computation and choice of acute heat tolerance metrics

We conducted exploratory analyses to evaluate the suitability of different chlorophyll-derived metrics for GWAS. For single treatment traits, linear mixed effect models indicated a substantial reduction in trait repeatability in the +9°C treatment (extreme heat stress, Supplementary Table 4), where most fragments died due to rapid tissue necrosis rather than a gradual loss of algal symbionts. In contrast, measurements in the +6°C treatment showed higher repeatability and retained sufficient among-colony variance, reflecting differences in colony sensitivity to heat stress and this treatment was therefore selected for downstream analysis. For each colony, we computed a two-stage empirical best linear unbiased estimate (BLUE) of chlorophyll in the +6 °C treatment, adjusted for site effects and within-colony repeatability, as

$$\widehat{Y}_j^{BLUE} = \hat{\mu} + \widehat{S_{i(j)}} + \widehat{C}_j$$

Where $\widehat{Y}_j^{BLUE}$ is the BLUE-adjusted phenotype for colony $j$, $\hat{\mu}$ is the global mean, $\widehat{S_{i(j)}}$ is the estimated effect of Reef Site $i$ corresponding to this colony, and $\widehat{C}_j$ is the colony effect relative to a reference colony within Reef Site $i$. We also evaluated several composite metrics derived from dose-response models across temperature treatments[20]. Although ED50 is commonly used as a measure of heat tolerance, the limited decline in chlorophyll across treatments resulted in many ED50 estimates ($n = 190$) being extrapolated beyond the range of observed temperatures and associated with large standard errors. For the same reason, the response width (ED95–ED5)[20] could not be reliably estimated. We therefore used ED25 as a more robust proxy for heat tolerance, as it retained sufficient variance and was less sensitive to extrapolation.

#### 1.7 Sensitivity of GWAS results to models and covariates choice

We performed sensitivity analyses to assess the impact of model choice and covariates on GWAS results. For each *Acropora* cf. *spathulata* population (central/northern GBR, ssouthern GBR and New Caledonia) and heat tolerance trait (Chlorophyll ED25, *in situ* bleaching and mortality), separate GWAS were run with different models and covariates. Tested models included a simple linear model (equation

1; lm), a linear mixed model including a genomic relationship matrix as a random effect (equation 2; lmm) and a linear mixed model including fixed covariates effects (equation 3; lmm_covar).

$$(1)\ \boldsymbol{y} = \mathbf{x}\beta + \boldsymbol{\varepsilon}, \boldsymbol{\varepsilon} \sim \mathrm{MV}N_n(0, \lambda\tau^{-1} I_n)$$

$$(2)\ \boldsymbol{y} = \mathbf{x}\beta + \mathbf{u} + \boldsymbol{\varepsilon}, \mathbf{u} \sim \mathrm{MV}N_n(0, \lambda\tau^{-1} \boldsymbol{K}), \boldsymbol{\varepsilon} \sim \mathrm{MV}N_n(0, \lambda\tau^{-1} \boldsymbol{I}_n)$$

$$(3)\ \boldsymbol{y} = \boldsymbol{W}\alpha + \mathbf{x}\beta + \mathbf{u} + \boldsymbol{\varepsilon}, \mathbf{u} \sim \mathrm{MV}N_n(0, \lambda\tau^{-1} \boldsymbol{K}), \boldsymbol{\varepsilon} \sim \mathrm{MV}N_n(0, \lambda\tau^{-1} \boldsymbol{I}_n)$$

where $\boldsymbol{y}$ is a phenotype vector for n individuals; $\mathbf{x}$ is an n-vector of SNPs and $\beta$ additive effect size for each SNP. $\boldsymbol{W}$ is an $n \ x \ c$ matrix of covariates including a column of 1s (intercept), $\alpha$ is the c-vector of the corresponding coefficients including the intercept. $\mathbf{u}$ is an n-vector of random effects, $\boldsymbol{\varepsilon}$ is an n-vector of errors, $\tau \ {-1}$ is the variance of the residual errors and $\lambda$ the ratio between the two variance components. $\boldsymbol{K}$ is a $n \ x \ n$ relatedness matrix and $\boldsymbol{I}_n$ a $n \ x \ n$ identity matrix. $\mathrm{MV}Nn$ denotes the *n*-dimensional multivariate normal distribution. GEMMA tests the alternative hypothesis $H1: \beta \neq 0$ against the null hypothesis $H0: \beta = 0$ for each SNP using a Wald’s test.

Tested covariates for Chlorophyll ED25 were Reef site, Symbiont PCs and Degree Heating Weeks at the time of sampling. For *in situ* bleaching (MIG) covariates were Reef site, Symbiont PCs and Depth. For *in situ* mortality tested covariates were Symbiont PCs, Depth and maximum SST (Peak SST) reached during the marine heatwave. Covariates were included or excluded from specific GWAS models based on their correlation with the phenotypic traits (Supplementary Table 11, Supplementary Fig. 30, Supplementary Fig. 24, Supplementary Fig. 31). Of note, we tested models including Reef Site as a covariate to account for any experimental or environmental differences among independent assays. However, including reef site also eliminates among-site differences in heat tolerance that may arise from local adaptation (e.g., between inshore and offshore reefs).

We assessed results consistency across models using Spearman’s correlations between individual SNPs $-\log_{10}$(*P* values), Pearson’s correlations between SNPs $\beta$ and the percentage of shared top GWAS hits (top 1%) between models (Supplementary Fig. 37–36). In addition, Q-Q plots were visualized for each model to assess potential inflation in *P* values distributions (Supplementary Fig. 32–33). Overall, there was no substantial inflation in *P* values distributions across models ($\lambda$ = 0.99–1.037), except for the New Caledonia model including Reef Site as fixed-effect, which showed modest inflation ($\lambda = 1.148$; Supplementary Fig. 34). This suggests that population structure and other sources of confounding were generally well controlled. Model choice had little effect on GWAS results (Pearson’s $R = 1$, Spearman’s $\rho > 0.98$ and >95% of top 1% hits shared between linear models and linear mixed models; Supplementary Fig. 37–36), consistent with the limited structure observed within each population (Supplementary Fig. 1). In contrast, including or excluding fixed-effect covariates had the largest effect on GWAS results. For acute Chlorophyll ED25, controlling for associated symbionts had a relatively small effect (Spearman’s $\rho$ = 0.82–0.98), whereas accounting for Reef Site and/or accumulated heat stress at collection (DHW collection) had a stronger population-dependent effect (Spearman’s $\rho = 0.54–0.99$). To ensure consistency across populations and account for potential among-reef environmental- (e.g., DHW collection) and assay-related differences, we used linear mixed-effects models including Reef Site and symbionts for the main analyses. Models only including DHW collection and symbionts are presented in the supplementary figures (Supplementary Fig. 12). For *in situ* bleaching, controlling for symbionts and depth had a moderate effect on GWAS results (Spearman’s $\rho = 0.63–0.79$; Supplementary Fig. 38) while including Reef Site had a stronger effect (Spearman’s $\rho = 0.24–0.30$). However, *in situ* bleaching levels were not explained by differences in heat-stress exposure among sites (Supplementary Fig. 30) and may reflect intrinsic differences in heat tolerance. We therefore excluded Reef site from the final bleaching models and retained depth and symbiont as covariates. For mortality, models including Reef Site failed to converge, likely because mortality varied primarily among reefs (Supplementary Fig. 15). We therefore accounted for among-reef differences using maximum SST reached during the marine heatwave, which was correlated with mortality levels (Supplementary Fig. 30) in addition to depth and symbionts.

#### 1.8 GWAS with multiple populations

To assess whether pooling multiple populations would increase the detectability of variants underlying acute heat stress response, we repeated the GWAS by combining the two GBR populations and, separately, all three populations. The same filtering and imputation procedures described in the main methods were applied jointly across populations, except for the HWE filter. The combined GBR dataset comprised $n = 622$ samples and 1,741,053 SNPs, and the dataset including all populations comprised $n = 739$ samples and 1,699,912 SNPs. GWAS were conducted as described in the main methods, using linear mixed effect models to account for population structure, with reef site included as a fixed covariate to control for differences in environmental conditions and experimental procedures among sampling locations. We additionally fitted the same models including symbiont PCs as covariates. Despite the expected increase in statistical power from the larger sample sizes (Supplementary Fig. 13D,E), this did not translate into more significant associations after multiple-testing correction, with only one loci exceeding the Bonferroni threshold and no loci exceeding the permutation-based threshold (Supplementary Fig. 14).

#### 1.9 GWAS power analysis

We performed a simple power analysis to assess the approximate minimum effect sizes detectable by our GWAS of Chlorophyll ED25 given our sample size and patterns of LD decay in each population. Power was estimated across a range of proportions of phenotypic variance explained by a hypothetical causal variant and levels of LD ($r^2$) between the variant and a genotyped marker. For each population, the sample size was set to the number of individuals included in the corresponding GWAS. The significance threshold was defined as the upper-tail critical value of a $\chi^2$ distribution with one degree of freedom, $\alpha = 0.05$ divided by the approximate number of independent tests (SNPs with $r^2 < 0.1$, $n_{\text{C/N GBR}} = 146,232$, $n_{\text{S GBR}} = 108,043$, $n_{\text{NC}} = 132,615$). For each combination of marker effect size and LD, power was calculated as the probability of exceeding this threshold under a non-central $\chi^2$ distribution with one degree of freedom (Supplementary Fig. 13). We also estimated the expected LD between non-genotyped and genotyped markers by looking for each SNP at the distribution of the maximum pairwise correlation ($r^2$) with neighbouring SNPs within a 10 kb window (Supplementary Fig. 40). This analysis provides an approximate assessment of GWAS power, as it does not explicitly account for minor allele frequency, covariates, population structure, phenotypic measurement error, or variation in the effective number of independent tests.

#### 1.10 WZA method

Detecting genomic regions under selection or underlying phenotypic traits using SNPs presents some inherent bias due to non-homogenous missingness across the genome, because power at each locus is partly a function of linkage disequilibrium (LD; $r^2$) between the tested SNP and the causal variant. Individual SNP significance may also be noisy due to genotyping errors or other artifacts. When different SNPs are represented across datasets this also complicates testing for overlapping signals of selection [21]. To partly overcome these limitations, we applied the weighted-Z Analysis (WZA)[21] to each GEAs and GWAS results. This method leverages LD among SNPs to increase the statistical power of genome scans or association studies by aggregating individual SNPs significance into windows scores.

Briefly, the different steps of the method are 1) transforming loci *P* values (from the GEAs or GWAS tests) into empirical *P* values using a rank-transformation, 2) converting empirical *P* values into Z-scores from a standard normal distribution, 3) selecting a window size L (in bp), 4) Computing window $Z_w$ score using the equation below, 5) Correcting $Z_w$ scores for uneven SNP density along the genome and 6) Converting back $Z_w$ scores to WZA *P* values. $Z_w$ scores are computed from SNPs $i = 1 \ldots n$ within each window $w$ using:

$$Z_w = \frac{\sum_{i=1}^{n} p_i q_i z_i}{\sqrt{\sum_{i=1}^{n} (p_i q_i)^2}}$$

Where $p_i$ and $q_i$ are the major and minor alleles frequencies at locus $i$ and $z_i$ its corresponding z-score. Following authors recommendations, we chose a window size larger than the expected rate of LD decay. Across all *A.* cf. *spathulata* populations, LD declined sharply within 2kb and pairwise $r^2$ was below 0.1 for all populations at 20 kb (Supplementary Fig. 2). Therefore, we chose a window size (L) of 10 kb. We also performed the analyses with sizes of 5 and 20 kb for comparison. To account for uneven SNP density, most SNP-rich regions were downsampled to the $95^{\text{th}}$ percentile of genome-wide SNP density distribution, with 100 random resamplings used to estimate the mean $Z_w$ score. After downsampling, no association was observed between WZA $P$ values and the number of SNPs per window. Finally, WZA $P$ values were adjusted to control for FDR (BH correction, $\alpha=0.01$).

#### 1.11 Genomic prediction based on polygenic risk scores

To compare our genomic prediction results with those of previous coral studies[22,23], we calculated polygenic risk scores (PRS) for Chlorophyll ED25, *in situ* bleaching and *in situ* mortality in the central/northern GBR population using within-population GWAS-derived effect sizes, following Fuller et al. [22]. We assessed PRS predictive ability using the same 20 × 5-fold cross-validation framework as for the GEBV. In each of 20 replicates, individuals were randomly partitioned into five folds, with four folds used for training and the remaining fold for testing and this was repeated across all five folds. For each training set, we performed a GWAS using the same linear mixed model and covariates described as in the main text, followed by LD clumping in plink ($r^2 > 0.5$ within 25 kb), retaining the lowest $P$ value variant as the index SNP for each LD block. Additive PRS were then computed from index SNPs effect sizes in plink, using index SNPs with $P$ values below increasingly stringent thresholds ($10^{-1}$, $10^{-2}$, $10^{-3}$, $10^{-4}$, $10^{-5}$, and $10^{-6}$). PRS predictive performance was assessed in the test sets using Pearson’s correlation ($R$) and predictive variance ($R^2$) for Chlorophyll ED25 and bleaching (MIG), and logistic regression with area under the receiver operating characteristic curve (AUC) for mortality. Finally, we evaluated whether PRS improved prediction beyond environmental and biological covariates by fitting multivariate models of increasing complexity, as described in the main text, and comparing predictive performance with Wilcoxon rank-sum tests. Similar to the GEBV approach, the predictive performance of PRS in the test datasets were low with median $R^2 < 0.01$ across iterations for both Chlorophyll ED25 and in situ Bleaching, and median AUC < 0.6 across all $P$ value thresholds (Supplementary Fig. 21A–C). This contrasted sharply with predictive performance in the training datasets ($R^2 > 0.9$, AUC > 0.95), indicating substantial overfitting and upwardly biased SNP effect-sizes, known as the winner’s curse[24]. In addition, PRS did not improve predictive performance beyond other environmental and symbiont covariates ($P$ values > 0.1, Wilcoxon rank-sum test; Supplementary Fig. 21D–F).

#### 2. Supplementary Figures

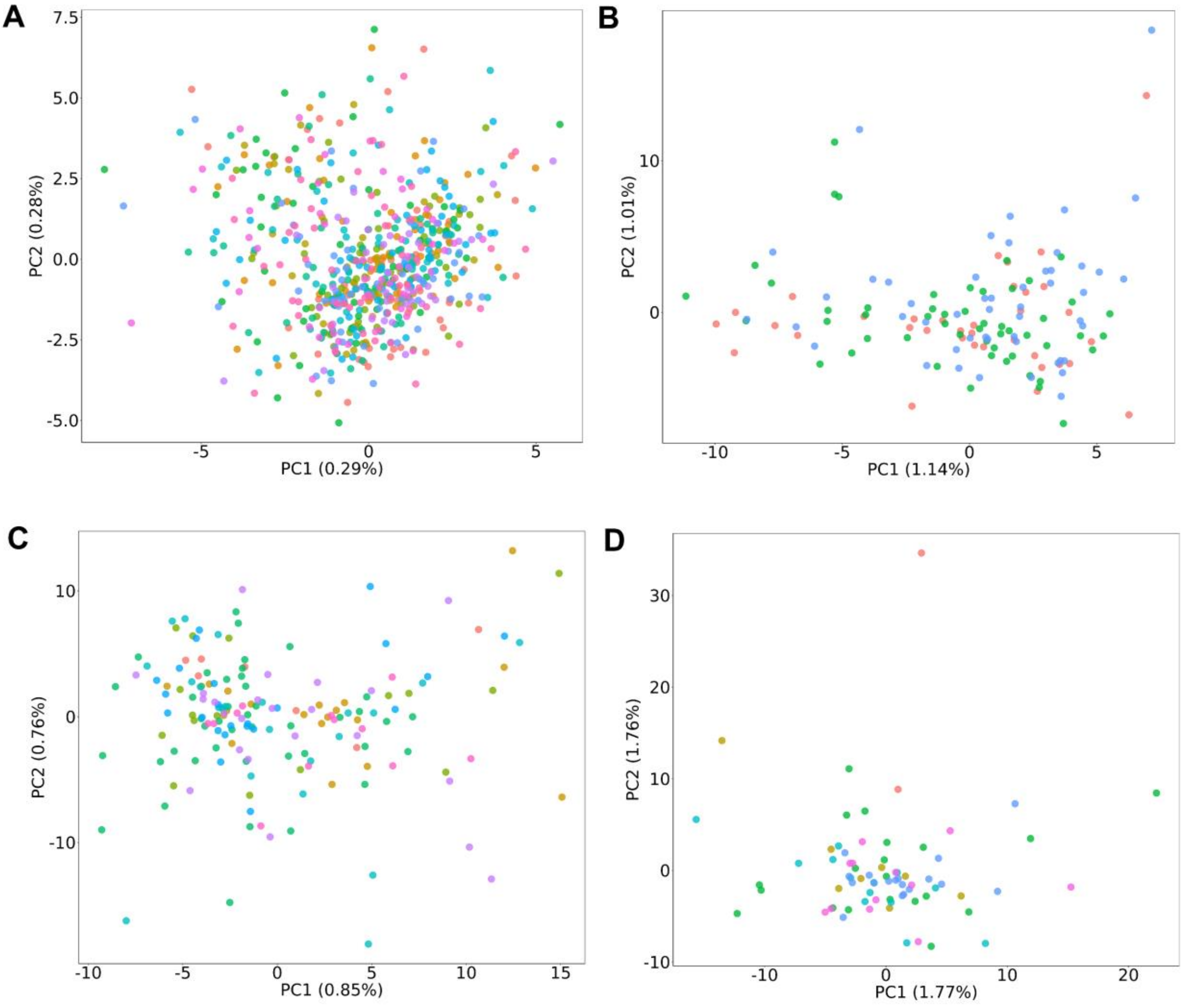



**Supplementary Fig. 1.** Principal component analysis (PCA) within each *Acropora* cf. *spathulata* population: (A) central/northern GBR, (B) southern GBR, (C) New Caledonia and (D) Chesterfields-Bellona. For each PCA, the first two PCs are shown with number in parenthesis representing the % of total variance explained by that component. Each point represents an individual colony coloured by its reef site. Results of ADMIXTURE analyses within each population can be found in [25].

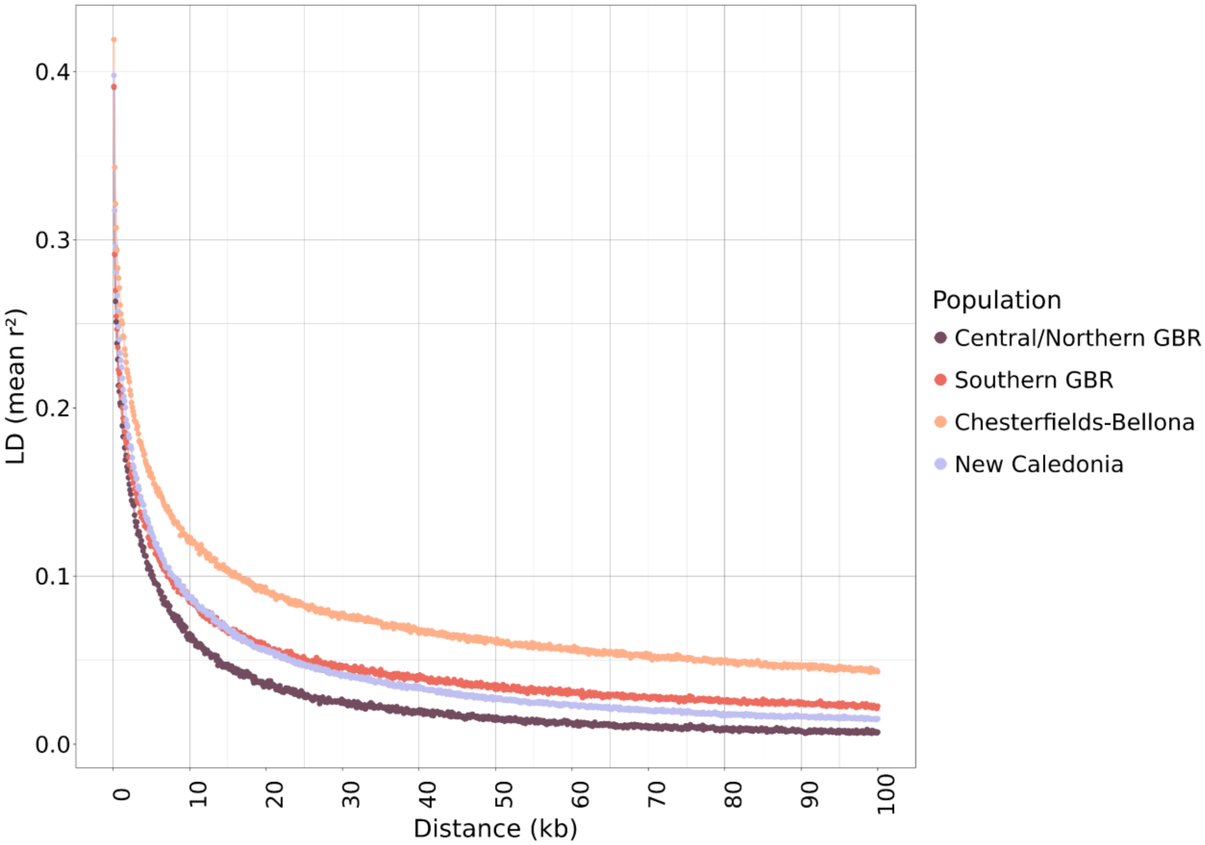


**Supplementary Fig. 2.** Rate of linkage disequilibrium (LD) decay within each *Acropora* cf. *spathulata* population. Each point represents the average pairwise squared Pearson correlation coefficient ($r^2$) between alleles, calculated for 10% of all possible SNP pairs within 100 kb. Values were averaged within non-overlapping 100 bp distance windows to visualize the decay of LD with increasing physical distance. Note sample sizes differ among populations ($n_{central/northern\ GBR} = 624$, $n_{southern\ GBR} = 156$, $n_{New\ Caledonia} = 163$, $n_{Chesterfields\text{-}Bellona} = 67$).

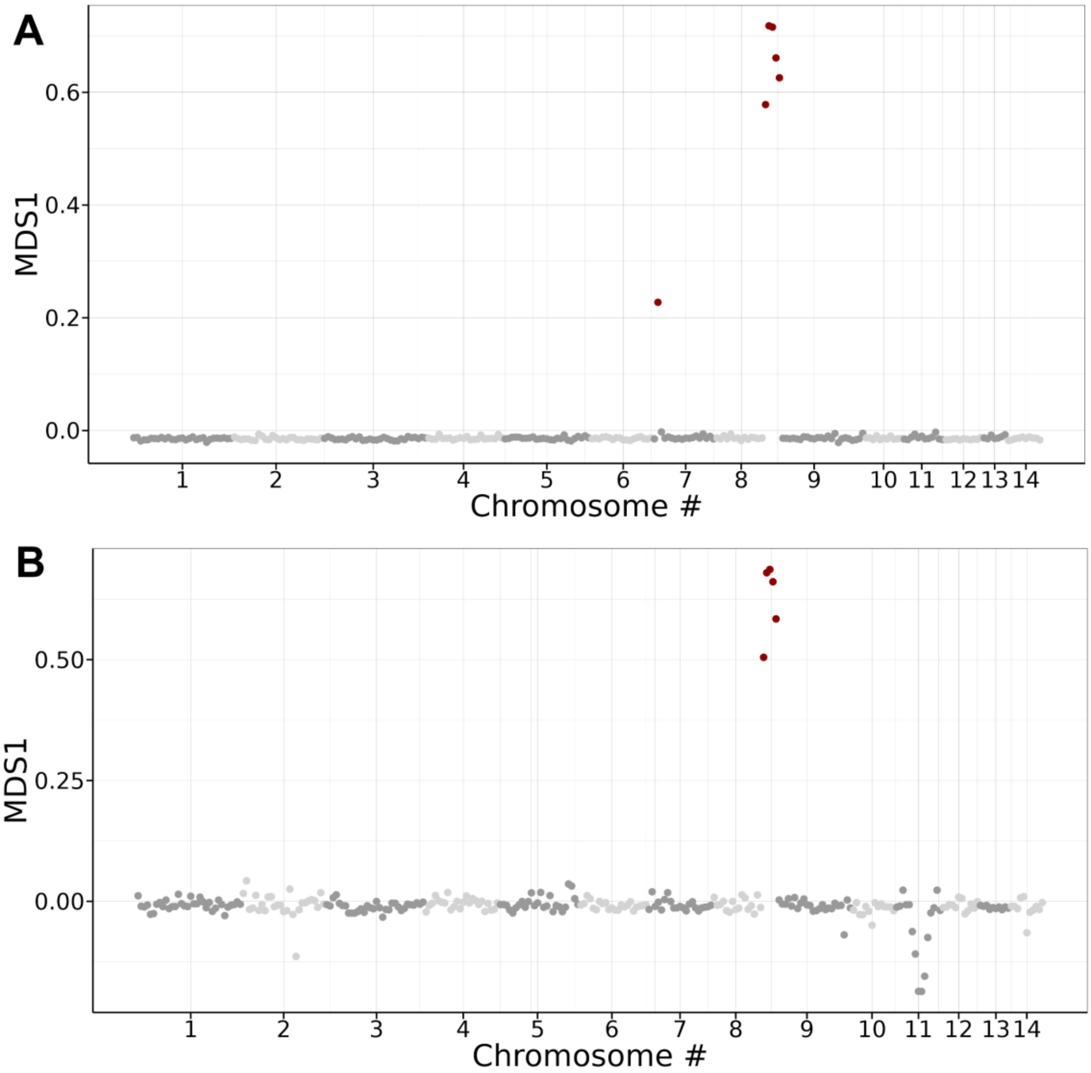



**Supplementary Fig. 3.** Genome-wide scan for genomic regions exhibiting atypical local population structure using local PCA implemented in lostruct in (A) the central/northern GBR population and (B) the southern GBR population. For each population, the first multidimensional scaling (MDS) coordinate is plotted against the genomic position of 500-SNP windows, with points coloured by chromosome.

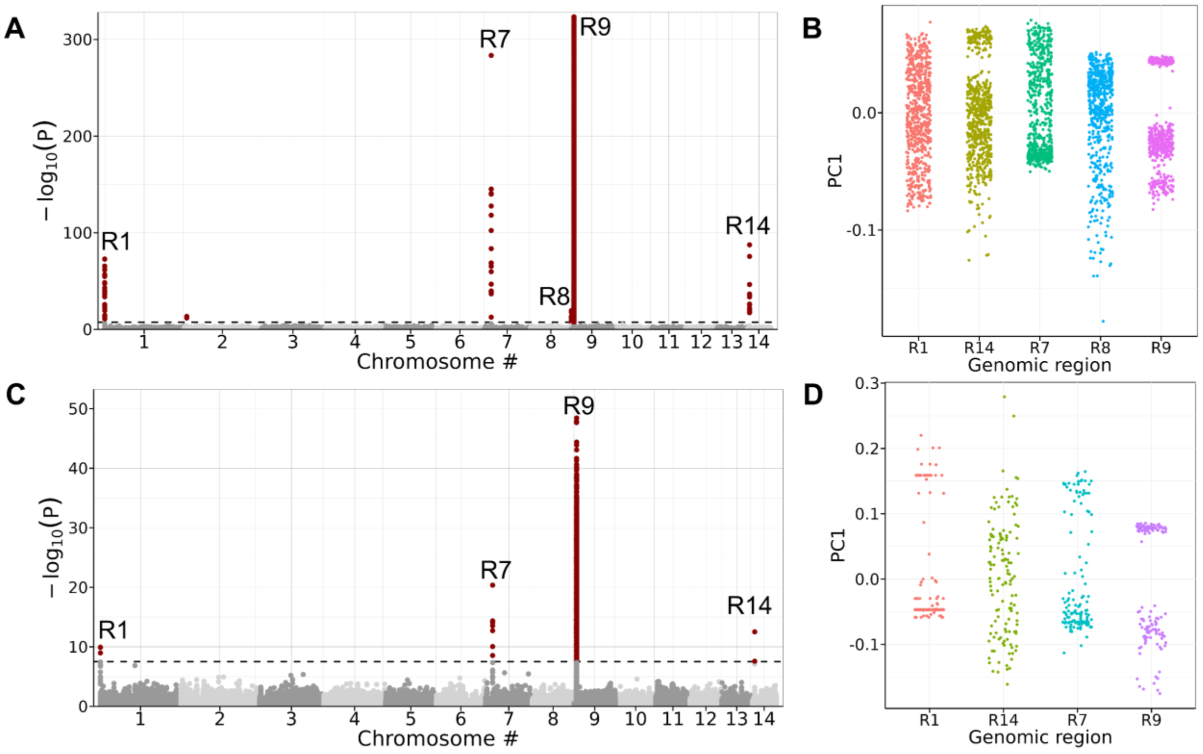


**Supplementary Fig. 4.** Genome-wide scan for genomic regions exhibiting atypical population structure using pcadapt in (A) the central/northern GBR population and (C) the southern GBR population. Left panels show the strength of association between each SNP and the global population structure, measured using the Mahalanobis distance. The horizontal line indicates the Bonferroni-corrected significance threshold ($\alpha = 0.005$), and SNPs exceeding this threshold are highlighted in red. Local principal component analyses (PCA) were then performed within each significant region, and the right panels show the distribution of individual colonies along the first principal component. Among the candidate regions, only region R9 exhibited three distinct clusters consistent with the expected pattern for a chromosomal inversion.

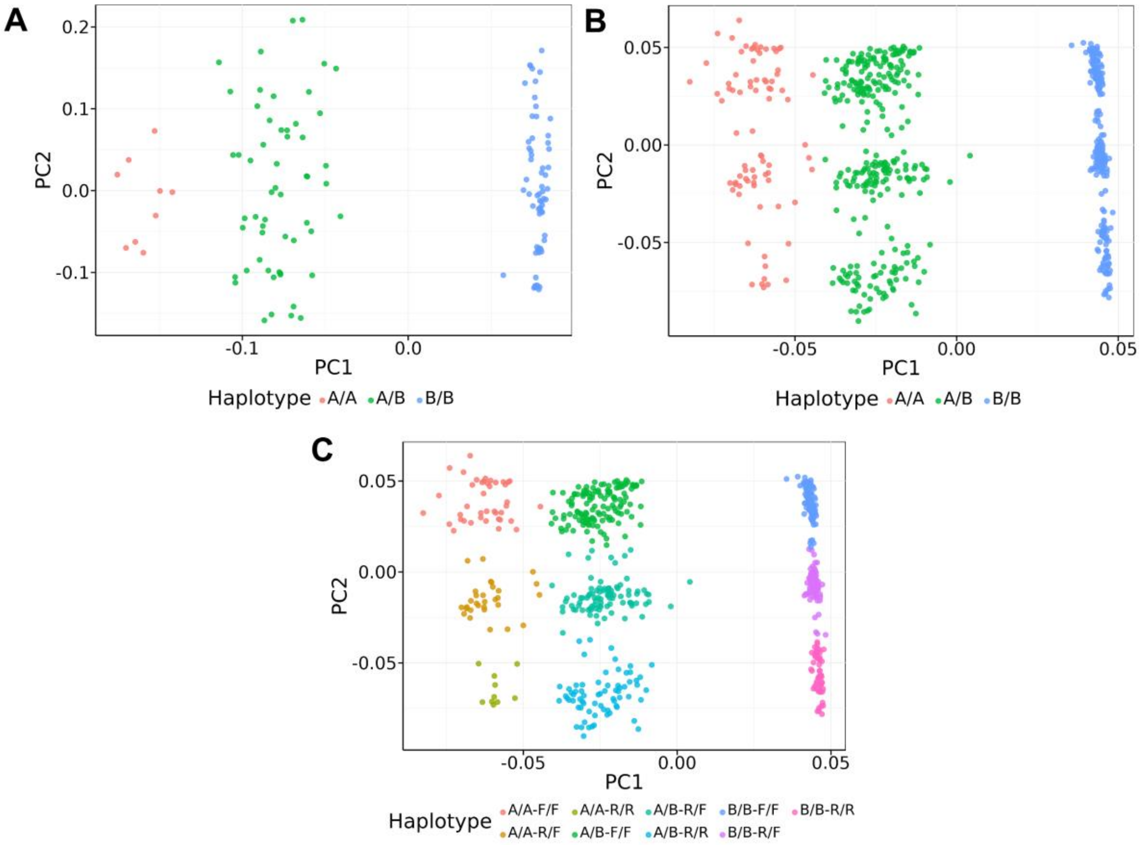


**Supplementary Fig. 5.** Genotyping of the putative inversion on chromosome 9 using $k$-means clustering of local PCA scores. (A) southern GBR population with three clusters ($K = 3$). (B) central/northern GBR population with three clusters ($K = 3$). (C) central/northern GBR population with three clusters ($K = 9$).

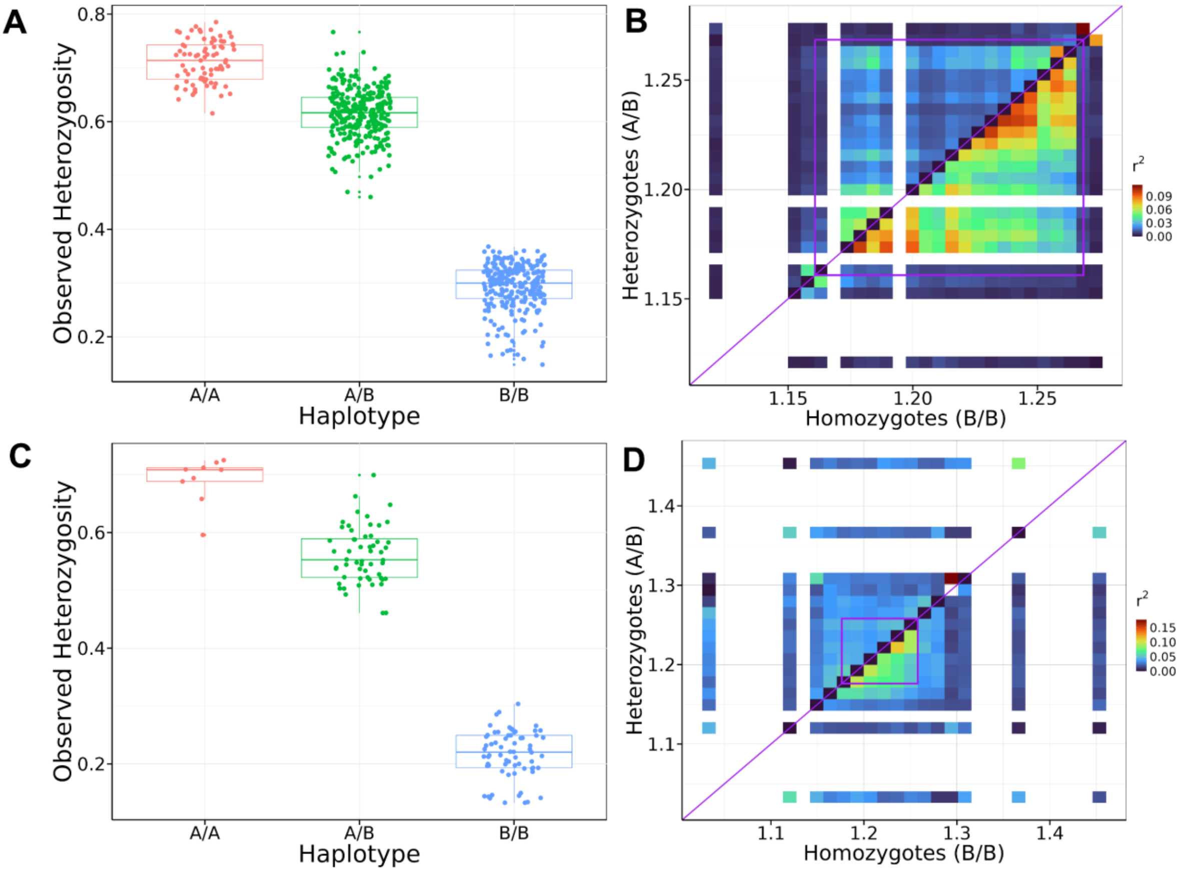


**Supplementary Fig. 6.** Heterozygosity and linkage disequilibrium within the putative inversion region R9 for each haplotype. (A) $H_o$ within the approximate inversion region per haplotype class for the central/northern GBR population. (B) Linkage disequilibrium within and around the putative inversion region (purple box). Values in each pixel represent the average $r^2$ for all SNPs within the interval. Diagonal lines divide the plot into LD for homozygotes of the most common haplotype (bottom right) and heterozygotes (top left). (C,D) Same for the southern GBR population.

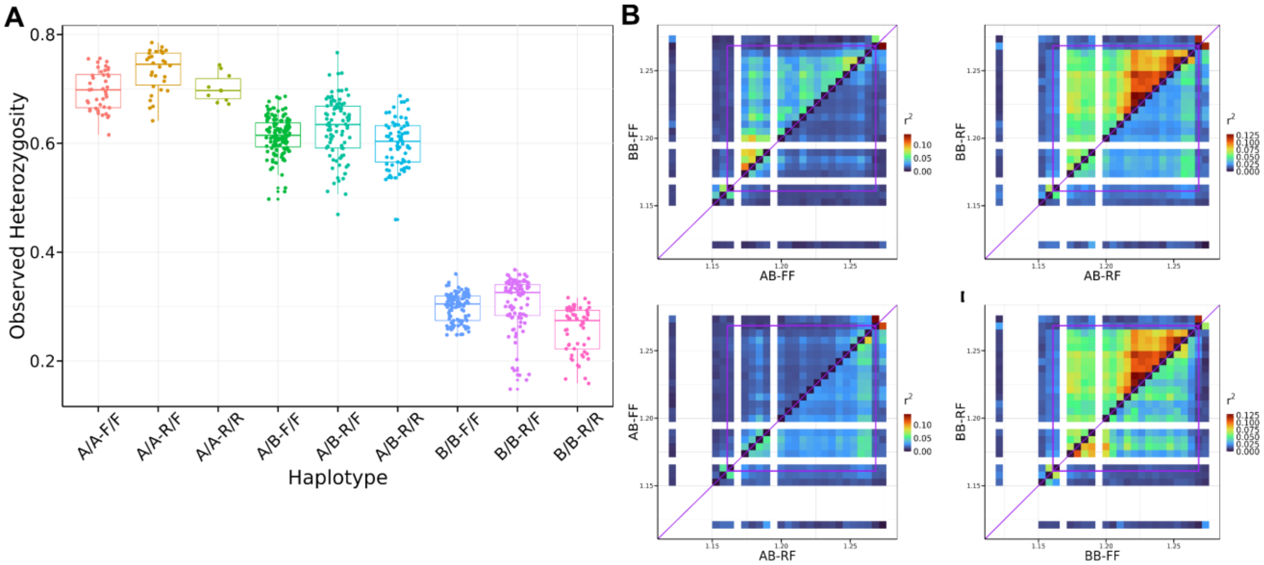



**Supplementary Fig. 7.** Same as previous figure assigning individuals to 9 haplotypes for the central/northern population.

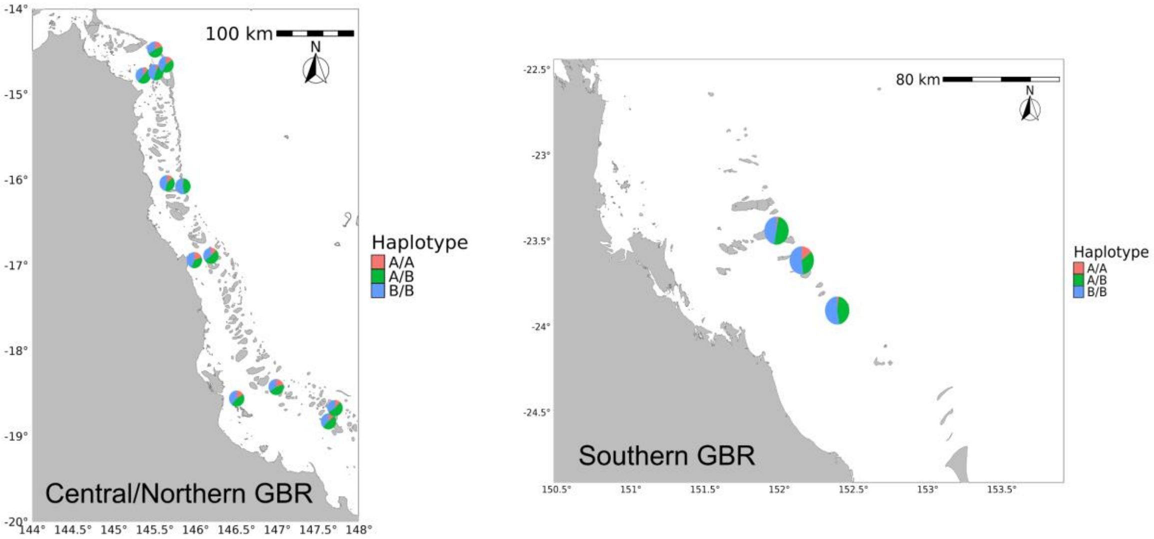



**Supplementary Fig. 8.** Geographic distribution of the three haplotypes for the putative inversion region R9 on the Great Barrier Reef. Pie charts represent the proportion of individuals assigned to each of the haplotype using $k$-means clustering on local PCA scores (K=3) at each reef site.

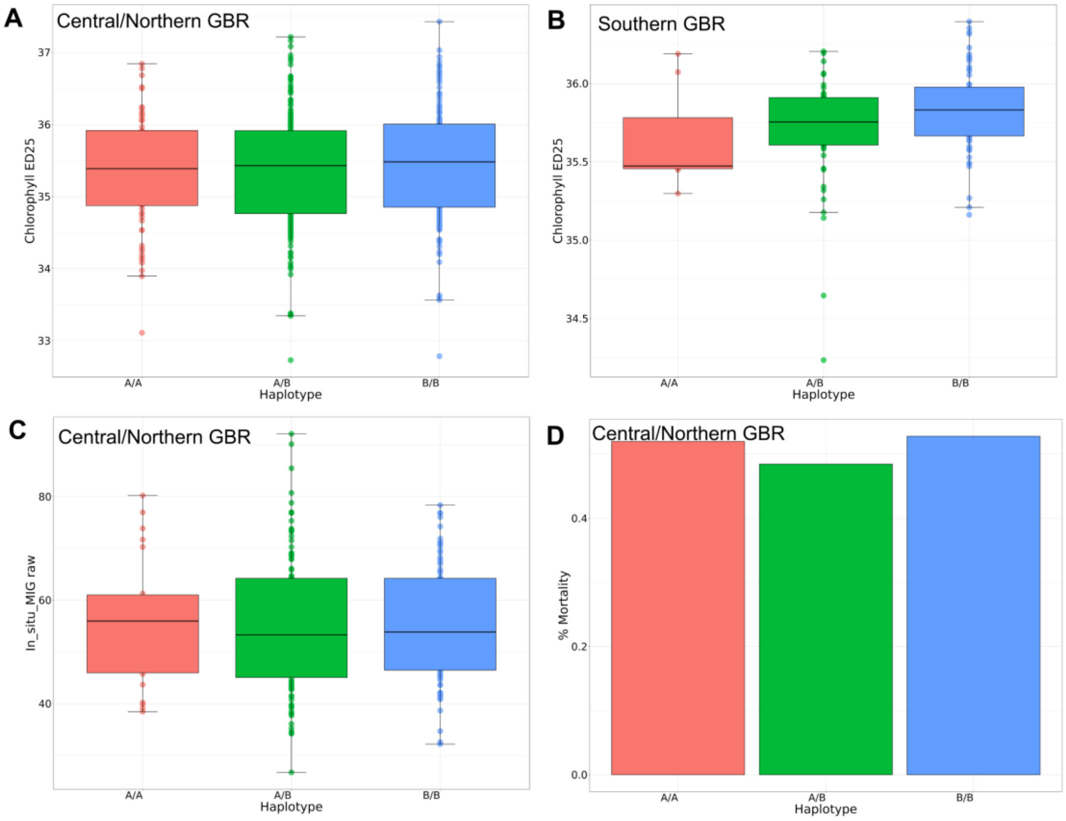


**Supplementary Fig. 9.** Distribution of heat tolerance traits across haplotypes of the putative inversion region R9. (A) Colony-level chlorophyll ED25 estimates from acute heat-stress assays for each haplotype in the central/northern GBR population. (B) Same for the southern GBR population. (C) Distribution of in situ bleaching (MIG) across haplotypes in the central/northern GBR population. (D) Mortality prevalence across haplotypes in the same population. In boxplots, the central line indicates the median and boxes represent the interquartile range. No significant differences among haplotypes were detected for any heat tolerance trait.

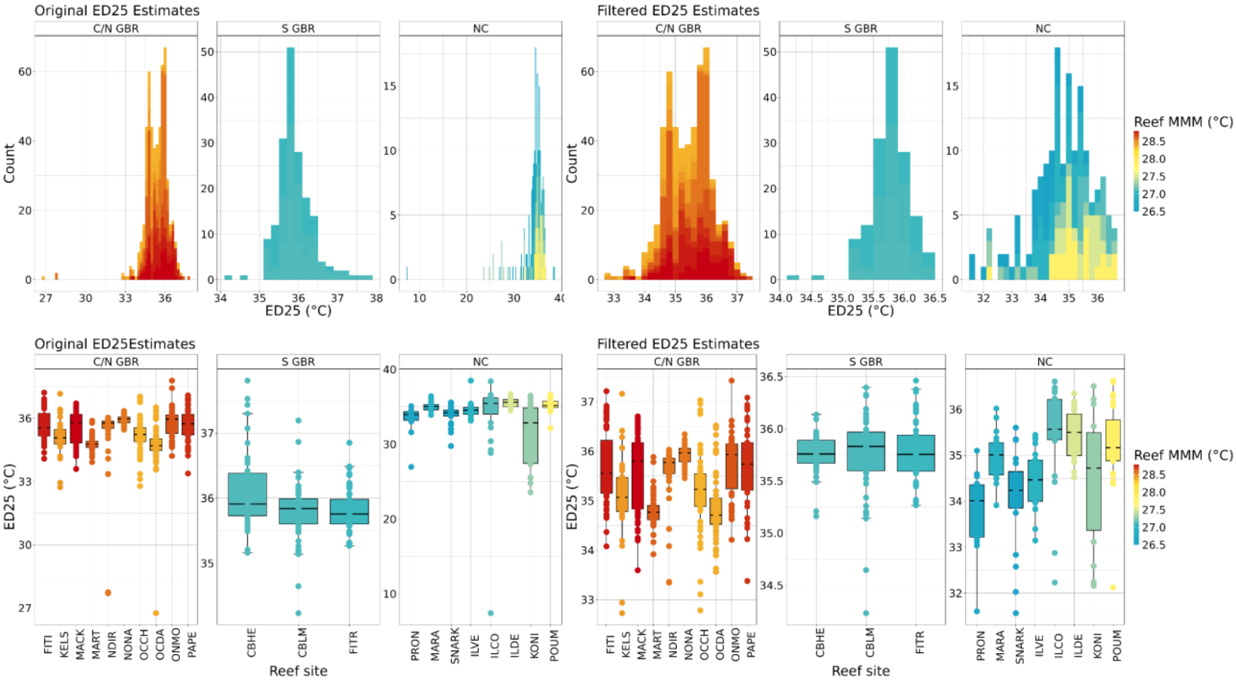



**Supplementary Fig. 10.** Distribution of acute heat stress tolerance estimated as the effective dose 25 (ED25) of chlorophyll content in *Acropora cf. spathulata* populations. For each population (facets: C/N GBR = central/northern Great Barrier Reef, S GBR = southern Great Barrier Reef, NC = New Caledonia), the top row shows the global distribution of colony-level ED25 estimates before (left) and after (right) filtering to remove extrapolated values outside experimental temperature treatments and extreme outliers. Histogram bins are coloured according to the Maximum Monthly Mean sea surface temperature (MMM) of the reef of origin for each colony. The bottom row shows ED25 distributions across individual reef sites, with boxplots indicating the median (solid line), first and third quartiles (box), and 1.5 × interquartile range (whiskers). Each point represents a single colony-level ED25 estimate.

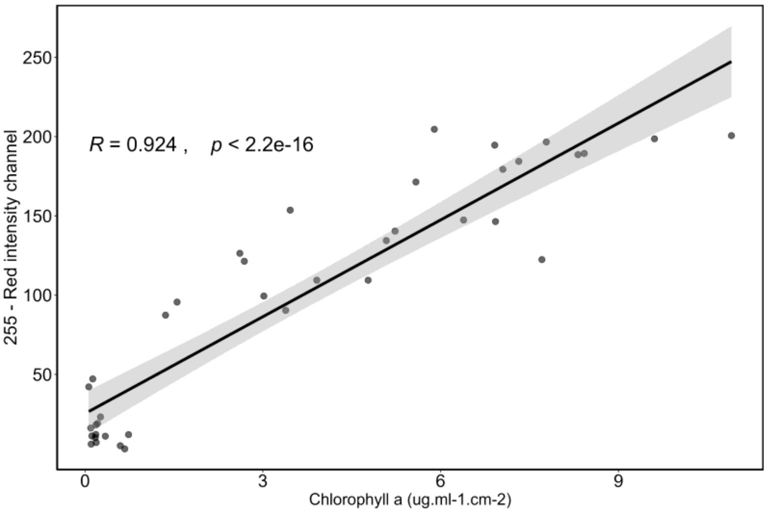



**Supplementary Fig. 11.** Validation of chlorophyll-a quantification using red channel intensity on coral fragments at the end of the NC acute heat stress assay. Correlation between chlorophyll a and the inverted red channel intensity ($255\text{-median}_{\text{Red}}$) for a subset of *A.*cf. *spathulata* samples ($n = 60$). Each point represents a single coral fragment. The Pearson’s correlation coefficient $R$ and $p$ value are shown.

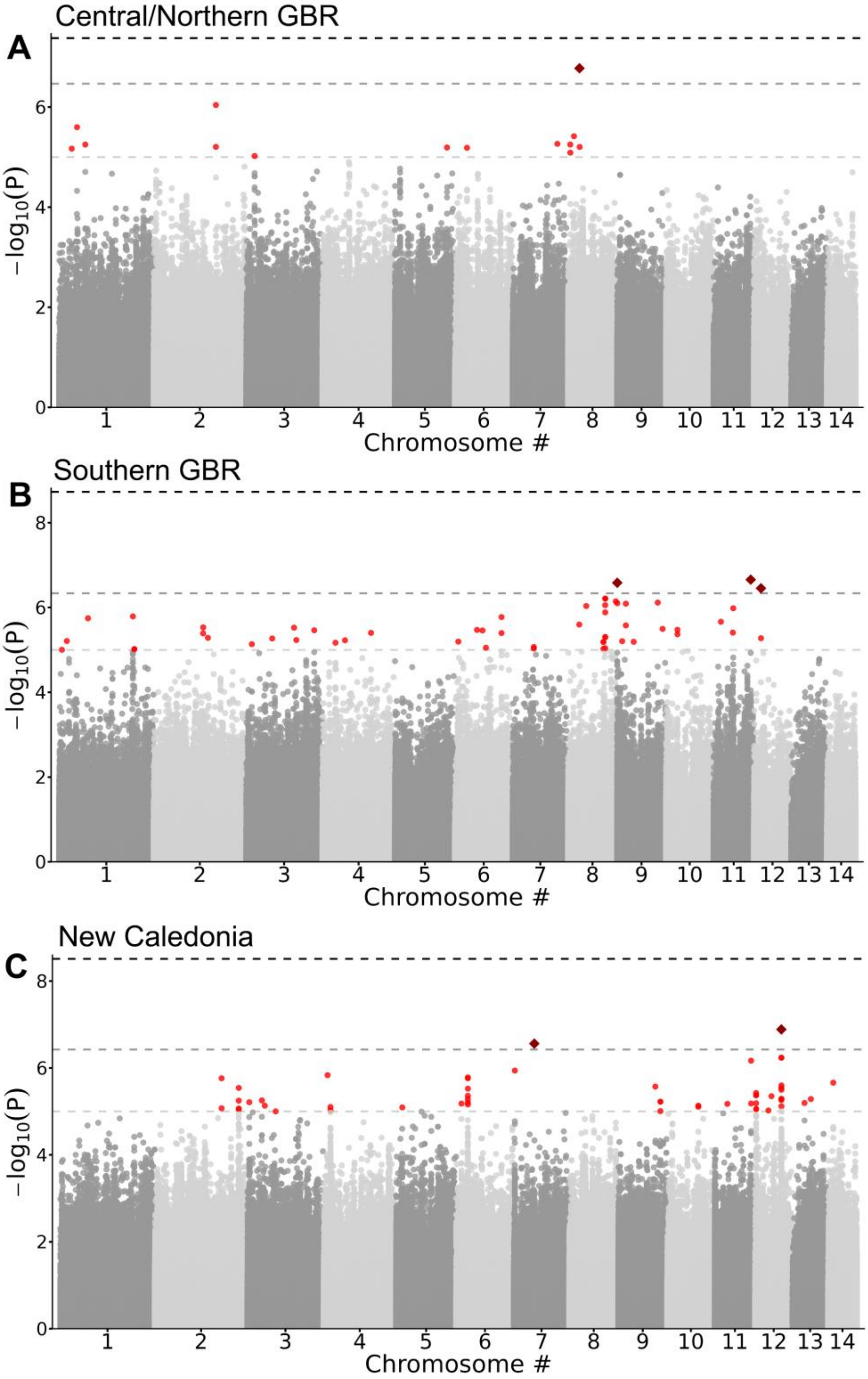


**Supplementary Fig. 12.** Manhattan plots of *P* values obtained from testing associations between genotypes and acute Chlorophyll ED25 at each SNP using linear mixed models for (A) the Central/North GBR population, (B) the southern GBR population and (C) the New Caledonia population. GWAS model included symbiont PCs and Degree Heating Weeks at the time of sampling (instead of Reef site as reported in the main text) as covariates. The horizontal light grey line corresponds to a $P$ value $< 1 \times 10^{-5}$ suggesting associations, the grey line corresponds to a Bonferroni correction for the number of independent SNPs (SNPs with $r^2 < 0.1$, $\alpha = 0.05$) and the black line corresponds to the permutation-based genome-wide significance threshold. SNPs above the suggestive threshold and Bonferroni threshold are shown in red and dark red respectively.

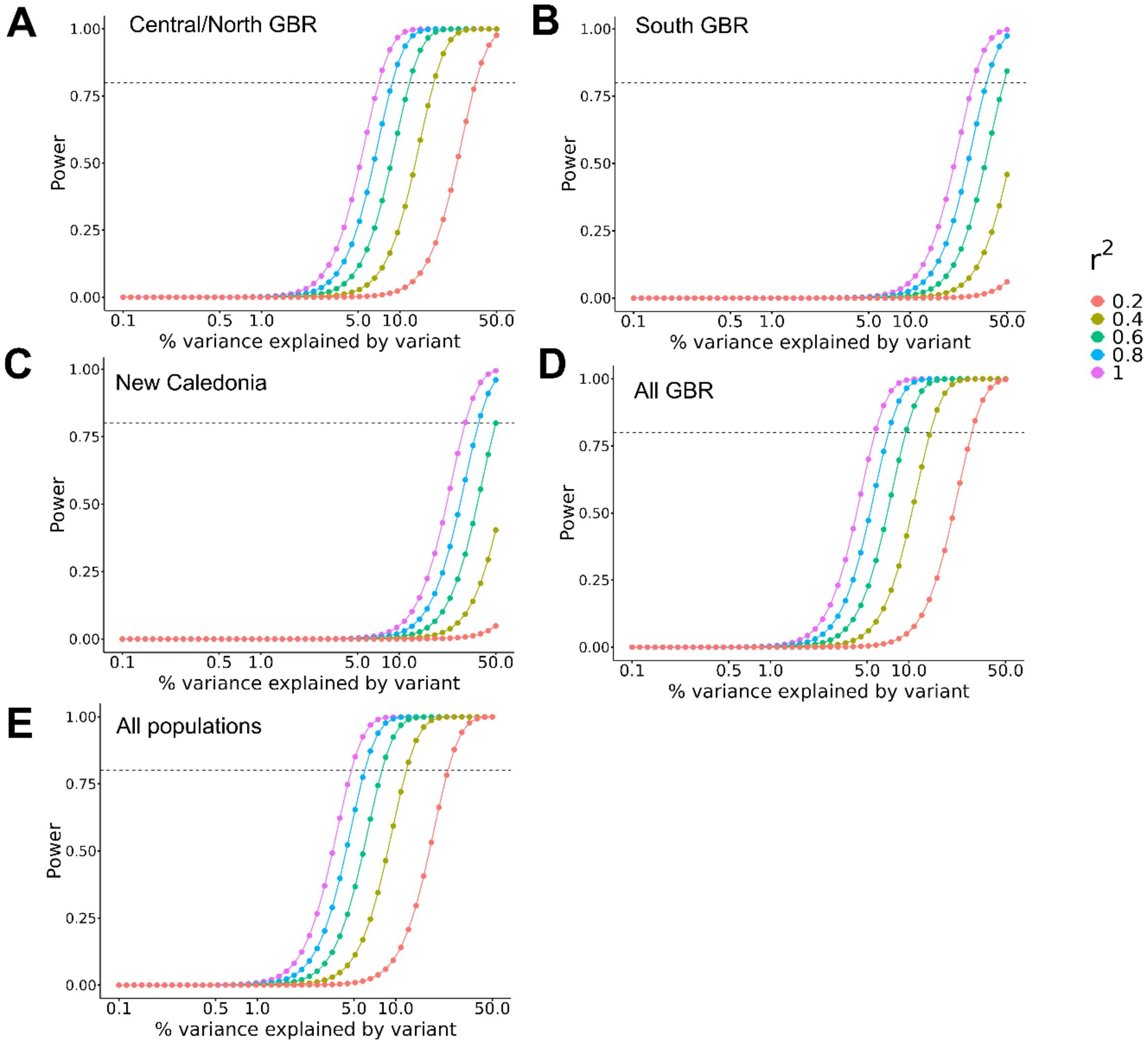


**Supplementary Fig. 13.** GWAS power analysis for Chlorophyll ED25 across *A.* cf. *spathulata* population datasets: (A) Central/North GBR ($n = 502$), (B) South GBR ($n = 120$), (C) New Caledonia ($n = 117$), (D) Both GBR populations combined ($n = 622$), (E) All populations combined ($n = 739$). For each dataset, statistical power to detect a variant explaining a given percentage of phenotypic variance was estimated using the corresponding sample size and a family-wise error rate of $\alpha = 0.05$, with Bonferroni correction based on the number of approximately independent SNPs (defined as SNPs with pairwise $r^2 < 0.1$). Different colours indicate different levels of LD between the genotyped marker and the hypothetical causal variant.

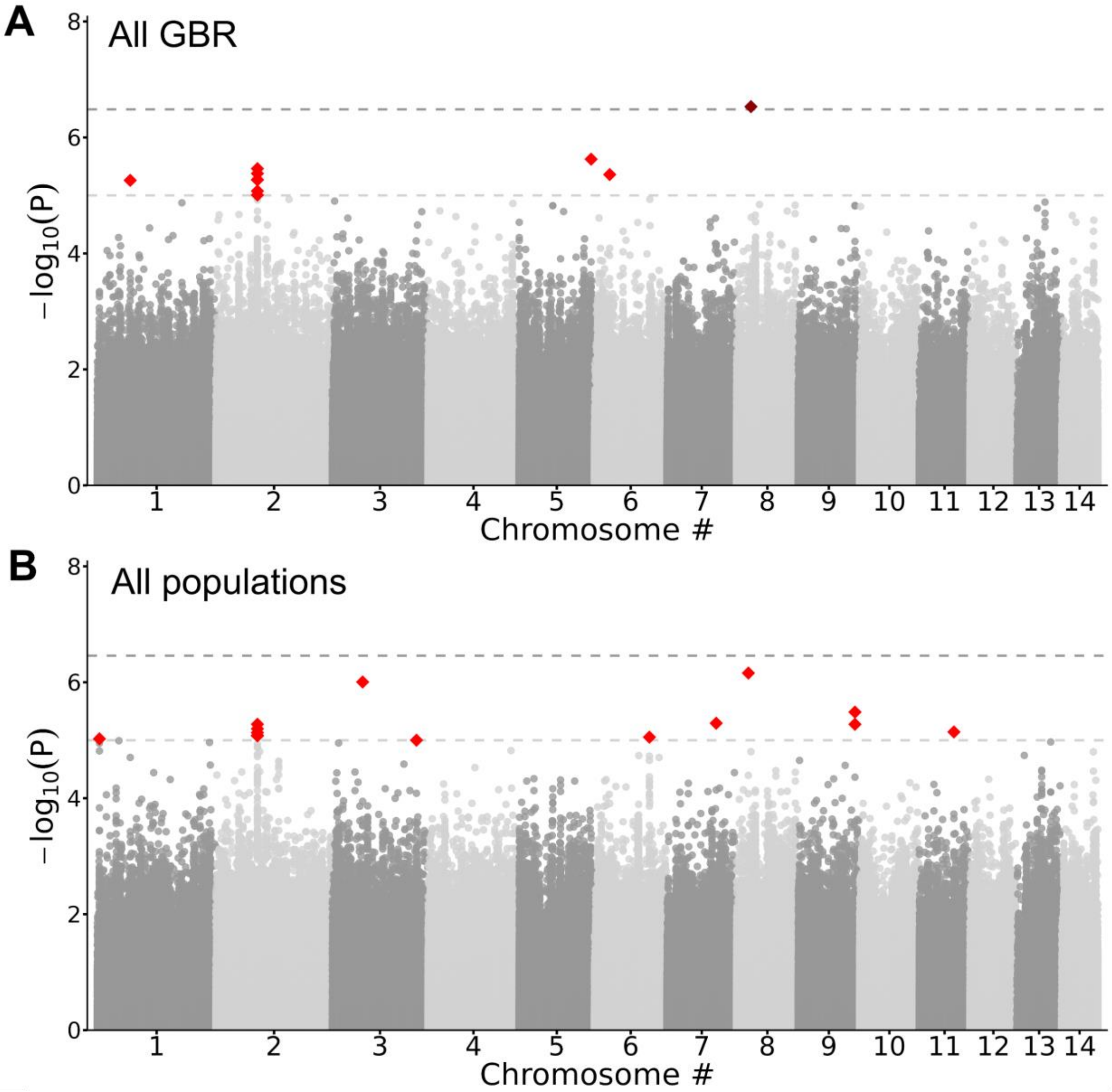


**Supplementary Fig. 14.** Manhattan plots of $P$ values obtained from testing associations between genotypes and acute Chlorophyll ED25 at each SNP using linear mixed models for (A) All GBR populations and (B) All populations. Models included reef site and symbiont PCs as fixed-effect covariates. The horizontal light grey line corresponds to a $P$ value $< 1 \times 10^{-5}$ suggesting associations and the grey line corresponds to a Bonferroni correction for the number of independent SNPs (SNPs with $r^2 < 0.1$, $\alpha = 0.05$). SNPs above the suggestive threshold and Bonferroni threshold are shown in red and dark red respectively.

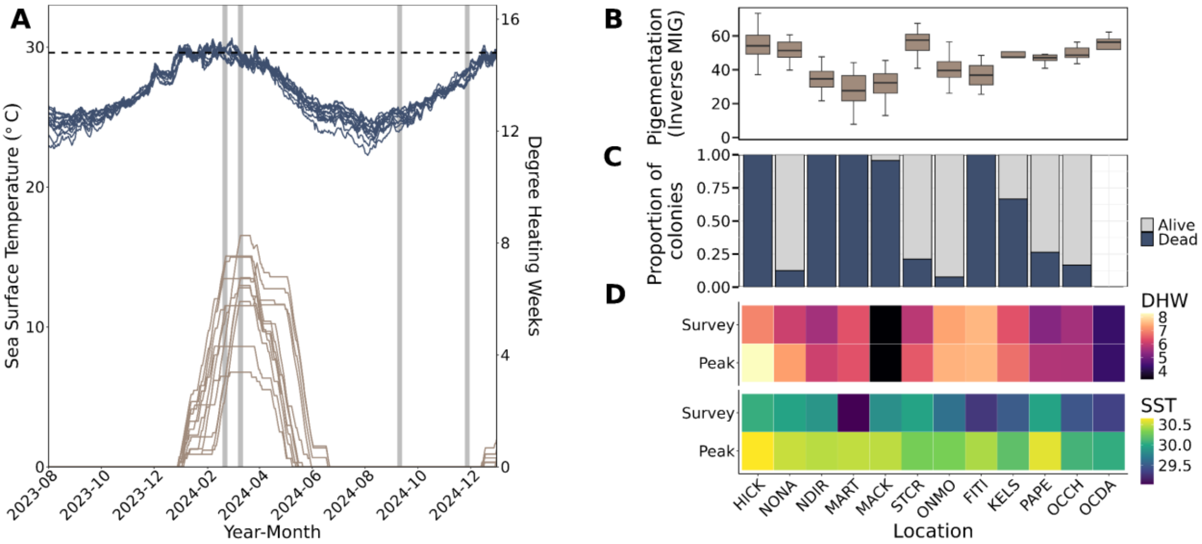


**Supplementary Fig. 15.** Bleaching and Mortality of *Acropora* cf. *spathulata* during the 2023–2024 marine heatwave in the central/northern GBR population. (A) Sea surface temperature (SST, blue) and Degree Heating Weeks (DHW, brown) at twelve survey reef sites (NOAA Coral Reef Watch, daily resolution). The horizontal lines indicate the temperature corresponding to 1 °C above the average Maximum Monthly Mean (MMM) across sites. Grey vertical bars mark the timing of surveys conducted during the bleaching event (the first two bars) and after the bleaching event (the last two bars). (B) Pigmentation across surveyed colonies during the bleaching event measured as the inverse mean intensity grey (MIG). Lower MIG values indicate increased bleaching intensity. Boxplots show the median MIG (solid line) and the first and third quartiles (box) for each reef site. (C) Mortality across surveyed colonies 6 months after the bleaching event. Bar plots show the proportion of colonies categorized as dead (>95% mortality) or alive (<5% mortality).

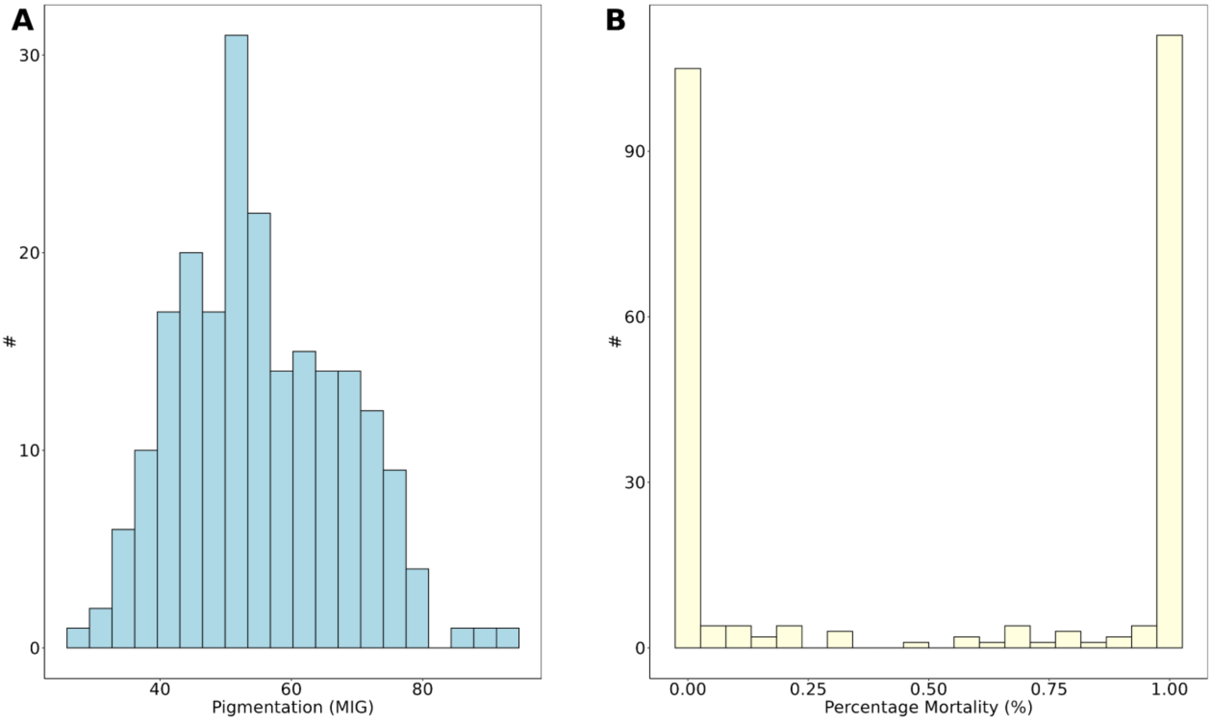


**Supplementary Fig. 16.** Global distribution of *in situ* heat tolerance traits measured during a natural marine heatwave in the central/northern GBR. (A) Colony pigmentation measured during the bleaching event as the inverse of mean intensity of greyscale (MIG). Raw MIG measurements were used directly as a quantitative trait for GWAS analyses. (B) Percentage colony mortality (%) recorded across surveyed colonies six months after the end of the marine heatwave. MACK and FITI locations from Supplementary Fig. 15 are excluded as bleaching and mortality were primarily caused by freshwater plumes. Mortality measurements were converted into a binary trait prior to GWAS analyses, with colonies classified as dead when mortality exceeded 95% and alive when mortality was below 5%.

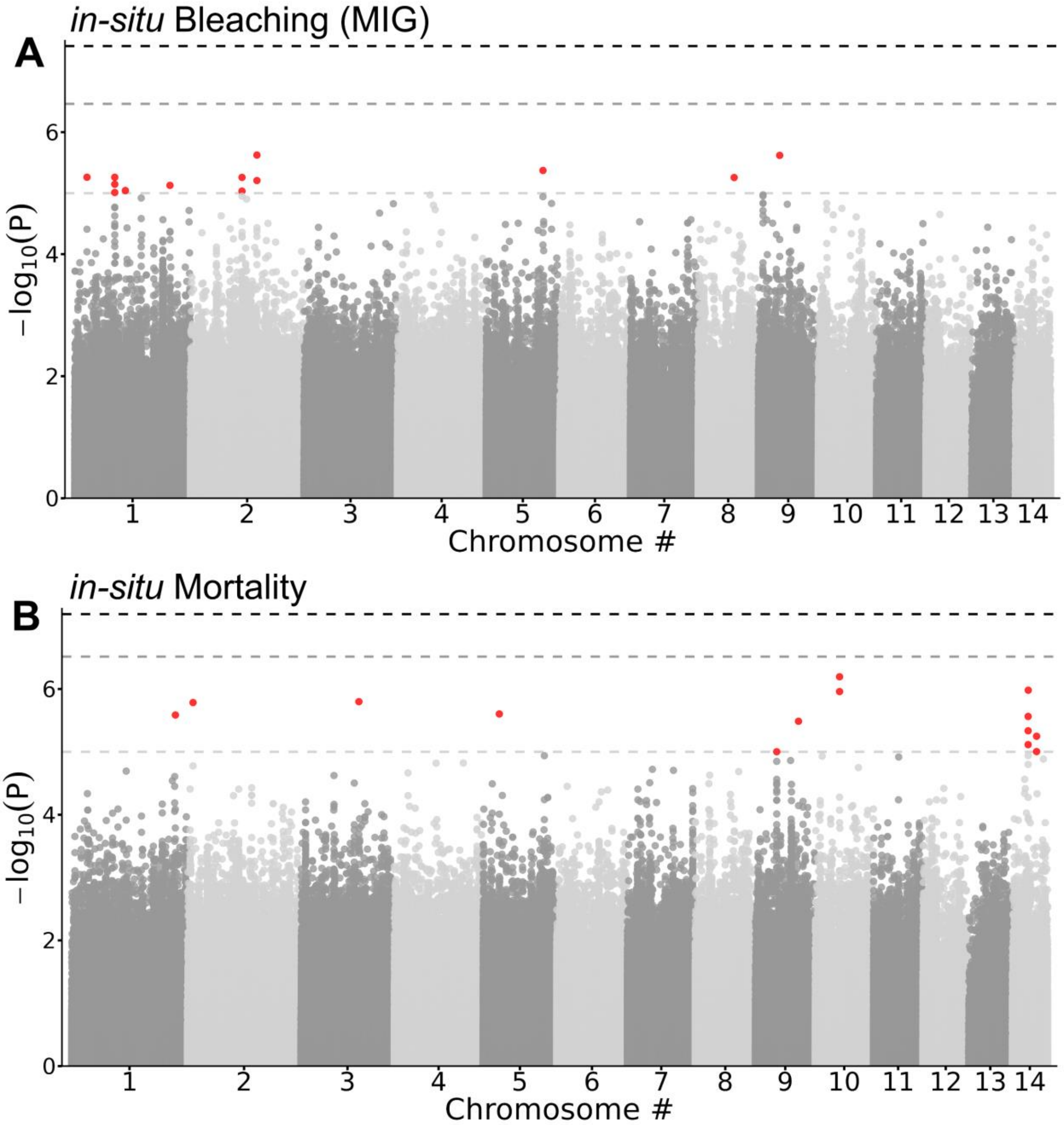



**Supplementary Fig. 17.** Manhattan plots of $P$ values obtained from testing associations between genotypes and in situ heat tolerance traits at each SNP using linear mixed models for the Central/North GBR population. (A) GWAS model for *in situ* bleaching (MIG) included colony depth and symbiont PCs as covariates. (B) GWAS model for *in situ* mortality included colony depth, symbiont PCs and maximum SST during the marine heatwave as covariates. The horizontal light grey line corresponds to a $P$ value $< 1 \times 10^{-5}$ suggesting associations, the grey line corresponds to a Bonferroni correction for the number of independent SNPs (SNPs with $r^2 < 0.1$, $\alpha = 0.05$) and the black line corresponds to the permutation-based genome-wide significance threshold. SNPs above the suggestive threshold are shown in red.

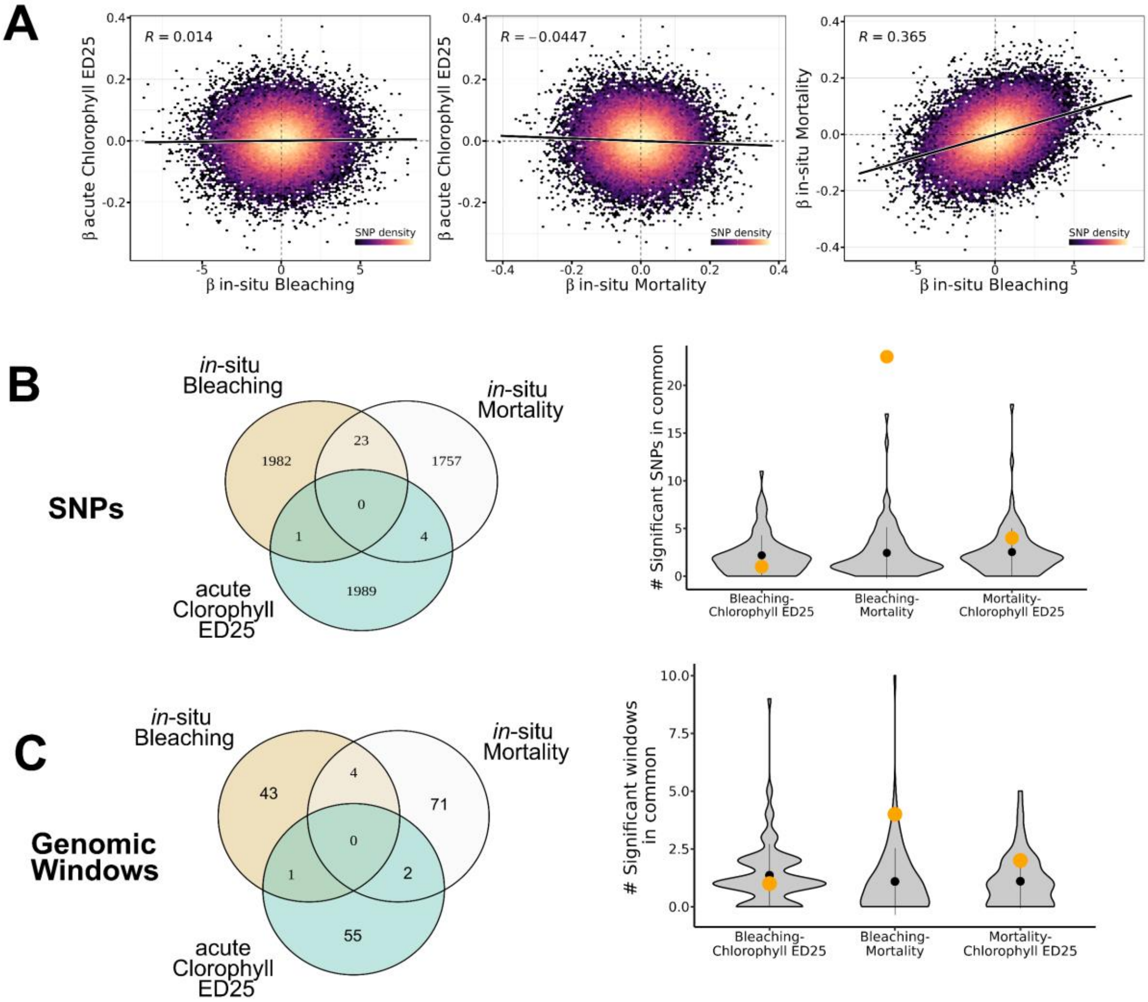



**Supplementary Fig. 18.** Comparison of the genetic architecture of heat tolerance traits. (A) Correlations between independent SNPs ($r^2 < 0.1$) effect sizes ($\beta$) in GWAS for acute (Chlorophyll ED25) and *in situ* (bleaching and mortality) heat tolerance traits. Hex bins are coloured by SNP density and Pearson’s $R$ correlation are shown. (B) Left: Venn diagram showing the overlap of most significant SNPs ($P$ values $< 0.001$) among GWAS for the different heat tolerance traits. Right: The number of overlaps in the real data between each pair of heat tolerance traits (orange) is compared to the null distribution derived from GWAS with randomly permuted phenotypes (grey). (C) The same results are shown when comparing most significantly associated genomic windows after aggregation of SNP $P$ values using the weighted-Z analysis (10-kb windows, FDR $< 0.01$). Similar results were obtained using windows of 5 and 20 kb.

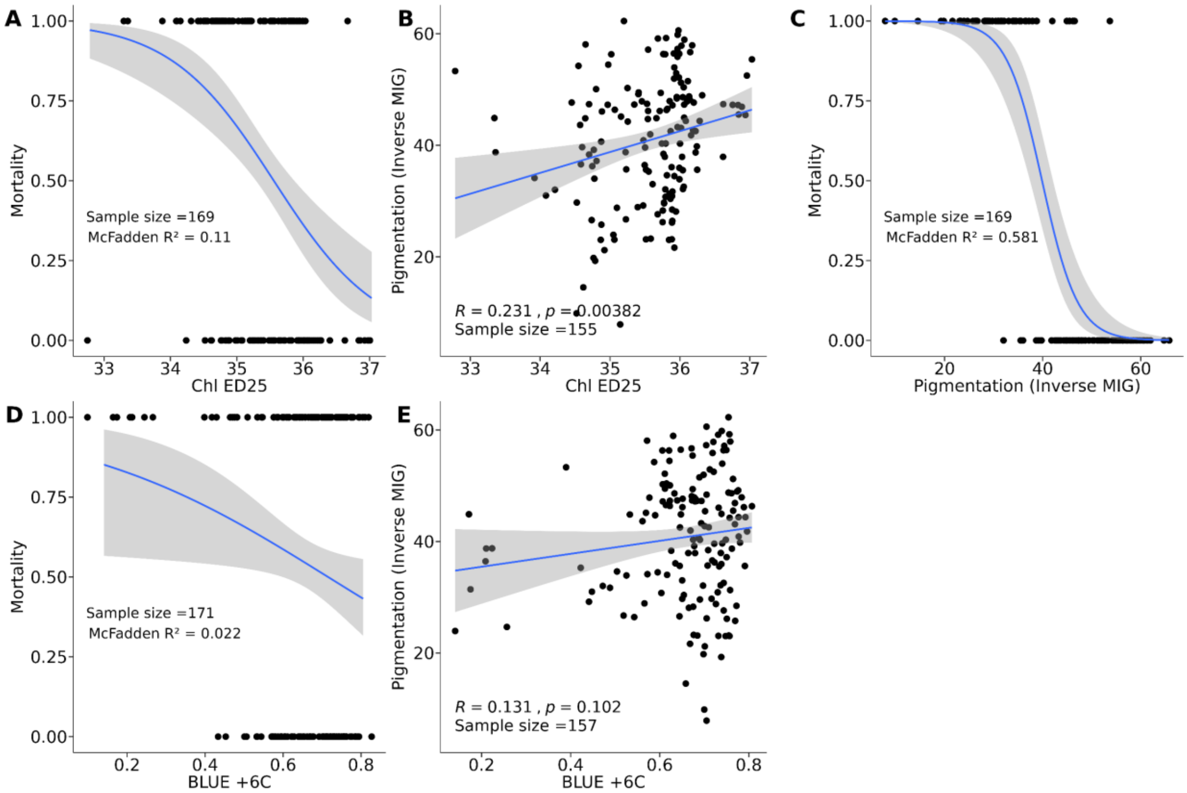



**Supplementary Fig. 19.** Correlation between acute heat tolerance traits (top row: Chlorophyll effective dose 25, bottom row best linear unbiased estimate of Chlorophyll content in the MMM+6 °C treatment) and in situ traits (Pigmentation = inverse MIG, Mortality) measured in the central/northern GBR population during a natural marine heatwave. (A) Logistic regression between Mortality scored as binary trait (1: dead, 0: alive; $n = 169$ colonies across 7 reefs) and Chlorophyll ED25. The solid line represents the fitted logistic regression curve and the shaded ribbon represents the 95% confidence interval of the fitted estimate. Pseudo-$R^2$ is shown (B) Correlation between inverse MIG and Chlorophyll ED25 ($n = 155$ across 8 reefs). Lower MIG indicates more intense bleaching. Proportion of variance explained and best linear regression fit are shown. (C) Same for the logistic regression between Mortality and MIG ($n = 169$ colonies across 8 reefs). (D) Logistic regression between Mortality and Chlorophyll $BLUE_{+6\,°C}$. (E) Correlation between inverse MIG and Chlorophyll $BLUE_{+6\,°C}$.

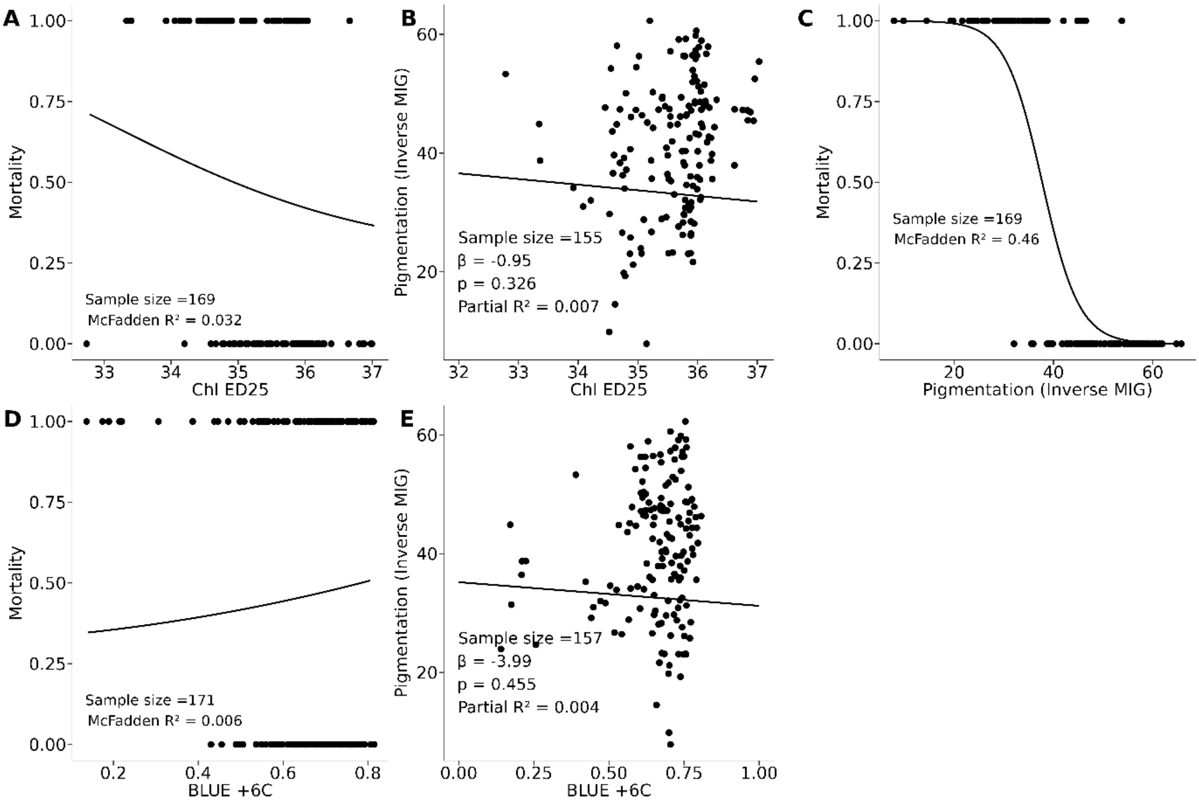


**Supplementary Fig. 20.** Marginal correlations between acute heat tolerance traits and in situ traits after accounting for reef site effects. Points in each panel represent the observed data, as shown in Supplementary Fig. 10. The solid line represents the model-predicted response as a function of the predictor variable, averaged across reef sites after accounting for the fixed effect of reef site.

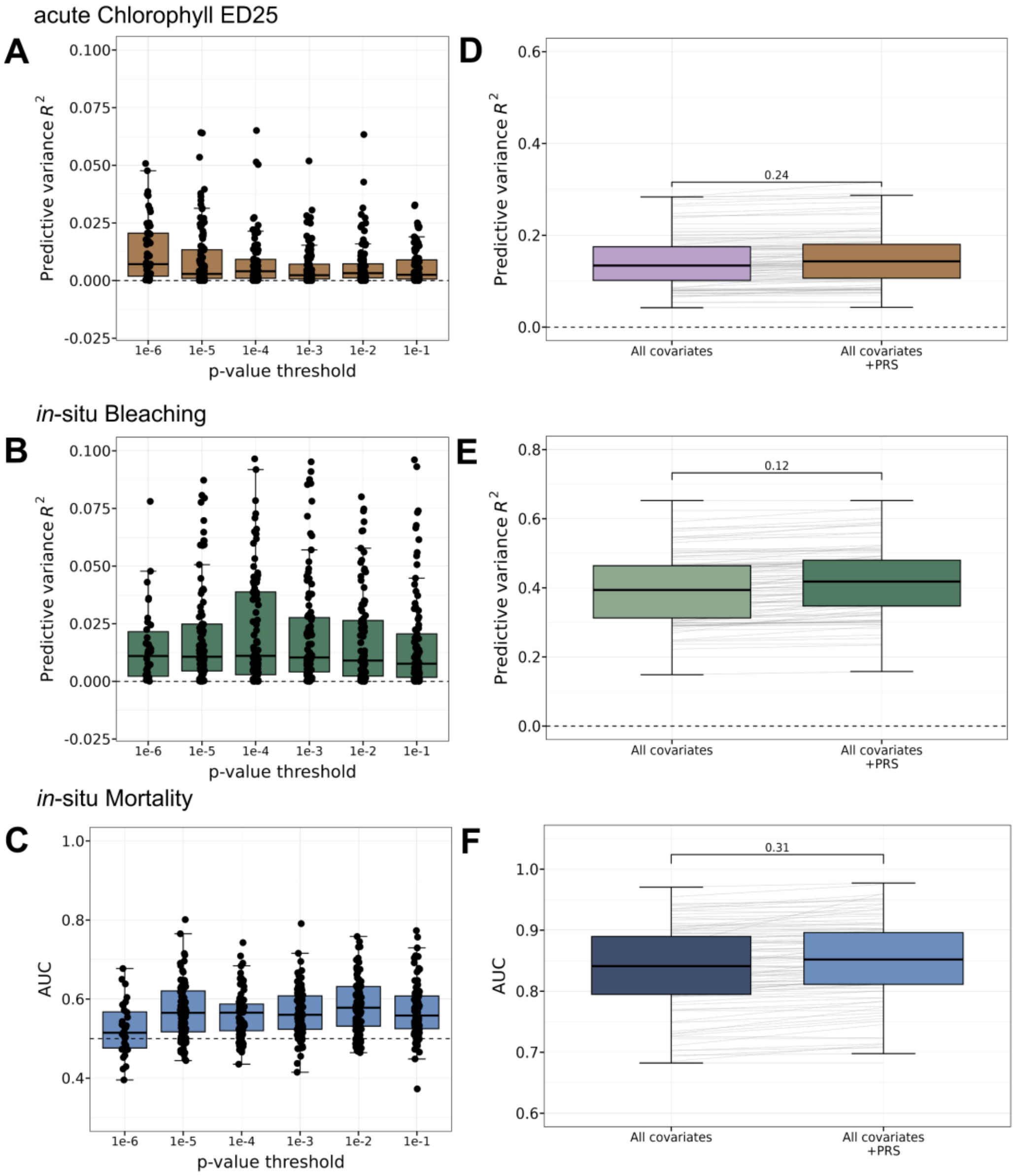


**Supplementary Fig. 21.** Genomic prediction accuracy of coral heat tolerance using polygenic risk scores (PRS). Additive PRS were computed from GWAS effect sizes for (A) acute Chlorophyll ED25, (B) *in situ* Bleaching (MIG), (C) *in situ* Mortality, following LD clumping and selection of index SNPs with *P* value below decreasing thresholds (x-axis). Boxplots show the predictive performance, measured as predictive variance ($R^2$) for continuous traits and area under the curve (AUC) for the binary trait, across 20 × 5-fold cross-validation iterations. The thick horizontal line indicates the median, boxes indicate the first and third quartile, and whiskers extend to 1.5 × IQR. The predictive performance of multivariate models with covariates alone or covariates + PRS were then compared, using the optimal *P* value threshold for the PRS computation. Horizontal lines indicate Wilcoxon signed-rank tests *P* values. For (D) acute Chlorophyll ED25, covariates were the first two environmental PCs, symbiont PCs, colony depth and degree heating weeks at the time of sampling. For *in situ* Bleaching (E) covariates were the first two environmental PCs, symbiont PCs, colony depth and maximum degree heating weeks (DHW) and sea surface temperatures (SST) reached at each reef site before the survey. For *in situ* Mortality (F) covariates were the first two environmental PCs, symbiont PCs, colony depth and maximum degree heating weeks (DHW) and sea surface temperatures (SST) reached at each reef site during the marine heatwave.

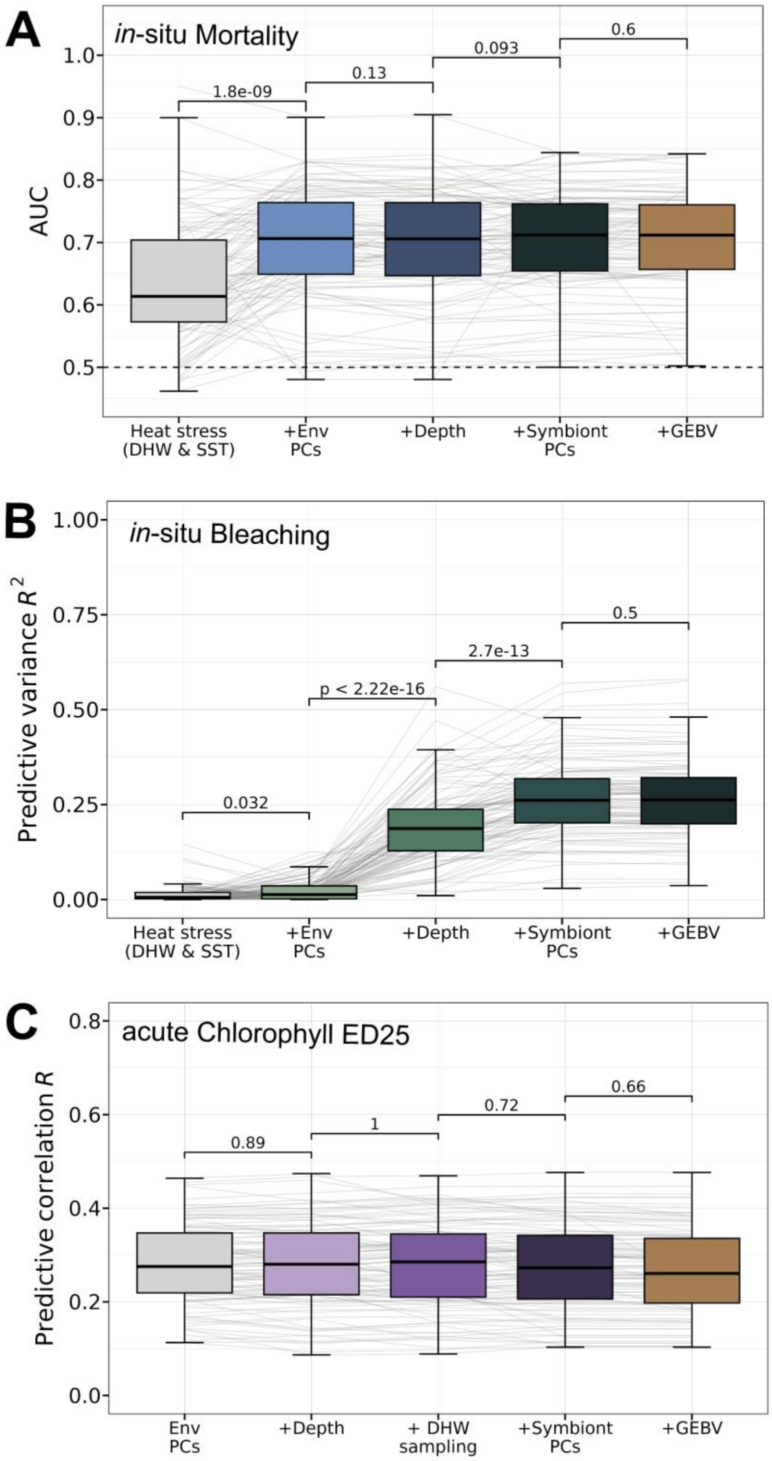


**Supplementary Fig. 22.** Genomic prediction accuracy of coral heat tolerance using environmental and symbiont covariates and Genomic Estimated Breeding Values (GEBV). (A) *in situ* Mortality, (B) *in situ* Bleaching, (C) Chlorophyll ED25. Boxplots show the predictive performance, measured as predictive variance ($R^2$) for continuous traits and area under the curve (AUC) for the binary trait, across 20 × 5-fold cross-validation iterations for nested models including increasing number of predictors. The thick horizontal line indicates the median, boxes indicate the first and third quartile, and whiskers extend to 1.5 × IQR. Increase in predictive performance across nested models was compared using Wilcoxon signed-rank tests and $P$ values are reported above comparisons.

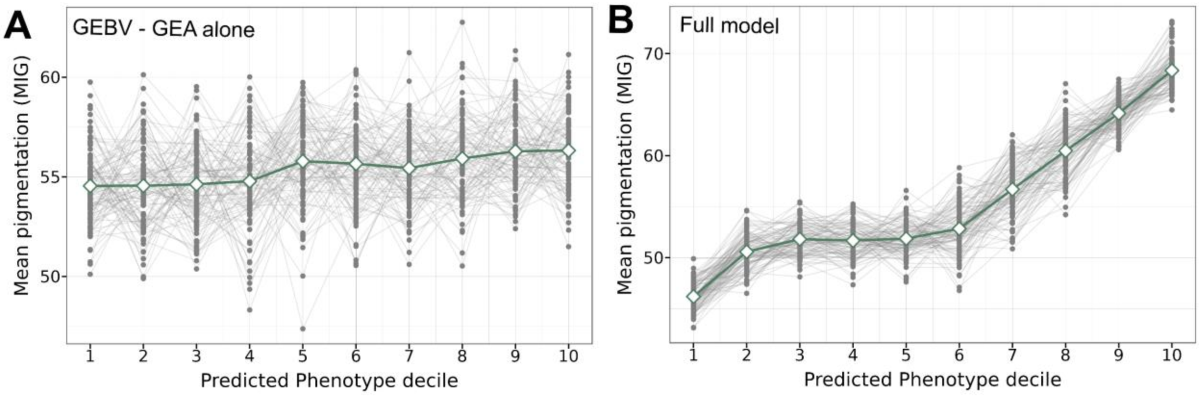


**Supplementary Fig. 23.** Comparison of observed in situ bleaching (MIG) across deciles of predicted phenotypes from genomic prediction models using prioritised variants identified in genotype by environment analyses (GEBV-GEA). (A) Model including genotype random effects only. (B) Full model including environmental and symbiont fixed-effect covariates. Grey dots show observed MIG values within each predicted-phenotype decile across the 20 × 5-fold cross-validation iterations. Diamonds and solid lines indicate the mean observed MIG for each decile across cross-validation iterations.

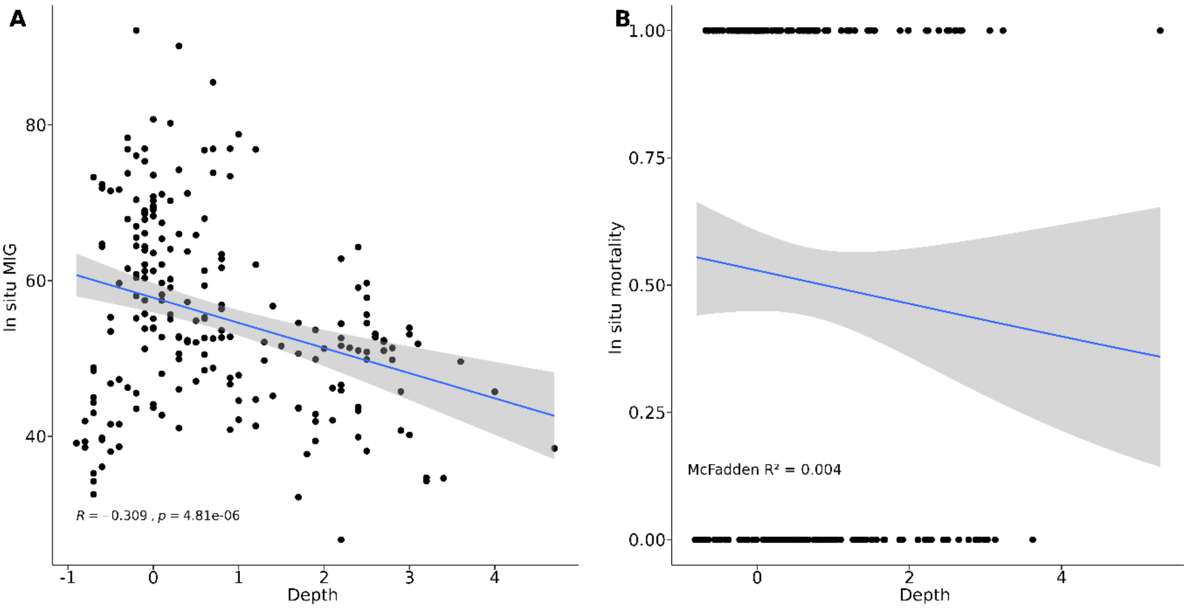



**Supplementary Fig. 24.** Bleaching and mortality of *Acropora* cf. *spathulata* in the central/northern GBR as a function of colony depth during the 2023–2024 marine heatwave. (A) Linear regression between colony pigmentation (MIG) and tide-corrected colony depth relative to the lowest astronomical tide (LAT). Negative values indicate shallow colonies above the LAT. (B) Logistic regression between Mortality scored as binary trait (1: dead, 0: alive; $n = 169$ colonies across 7 reefs) and tide-corrected colony depth. The solid line represents the fitted logistic regression curve and the shaded ribbon represents the 95% confidence interval of the fitted estimate. Pseudo-$R^2$ is shown.

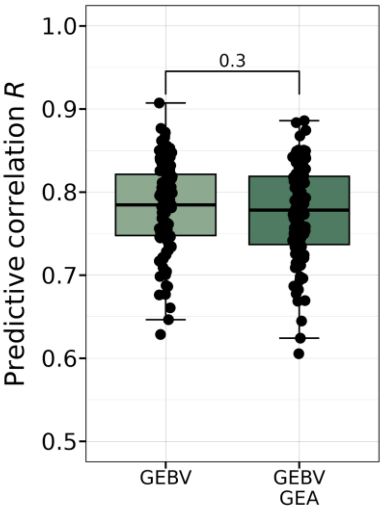


**Supplementary Fig. 25.** Comparison of genomic prediction model accuracy within sites. Genomic prediction models based on genome-wide SNPs (GEBV) and models using GEA-prioritised SNPs (GEBV–GEA) were fitted with reef site included as a fixed-effect. Boxplots show the predictive performance measured as predictive correlation for continuous traits and area under the curve (AUC) for the binary trait across 20 × 5-fold cross-validation iterations. The thick horizontal line indicates the median, boxes indicate the first and third quartile, and whiskers extend to 1.5 × IQR. The predictive correlation of models was compared based on using Wilcoxon rank-sum tests, with corresponding $P$ values reported above.

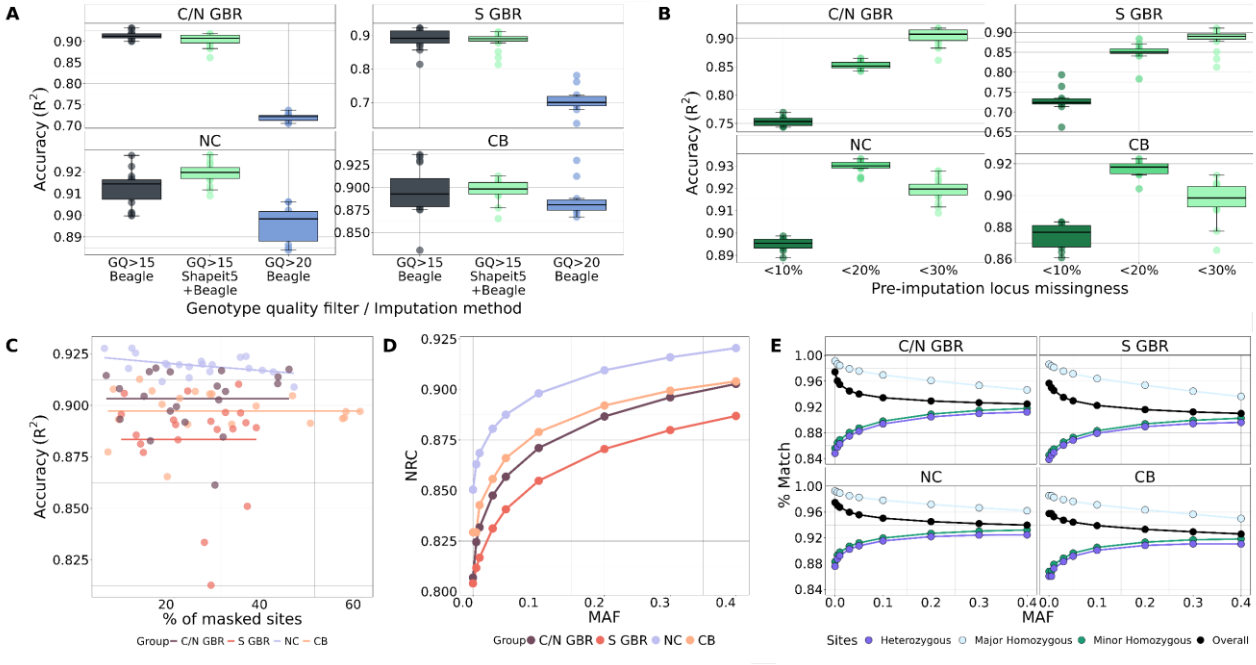


**Supplementary Fig. 26.** Assessment of missing genotype imputation accuracy across *Acropora* cf. *spathulata* populations. Accuracy across filtration thresholds and imputation methods was quantified by comparing hard called genotypes to imputed genotypes following down-sampling of high coverage individuals. (A) SNP dosage $R^2$ for each population and dataset. Boxplots show the median (solid line), first and third quartiles (box) and 1.5 × IQR (whiskers). Panels (B–E) use the GQ > 15, Shapeit5+Beagle method showing overall best performances. (B) Same showing the impact of pre-imputation SNP missingness threshold. (C) Correlation between SNP dosage $R^2$ and the percentage of masked sites in down sampled individuals. (D) Relationship of NRC with minor allele frequency (MAF) threshold for each population. (E) Changes in concordance for each genotype type across with MAF threshold.

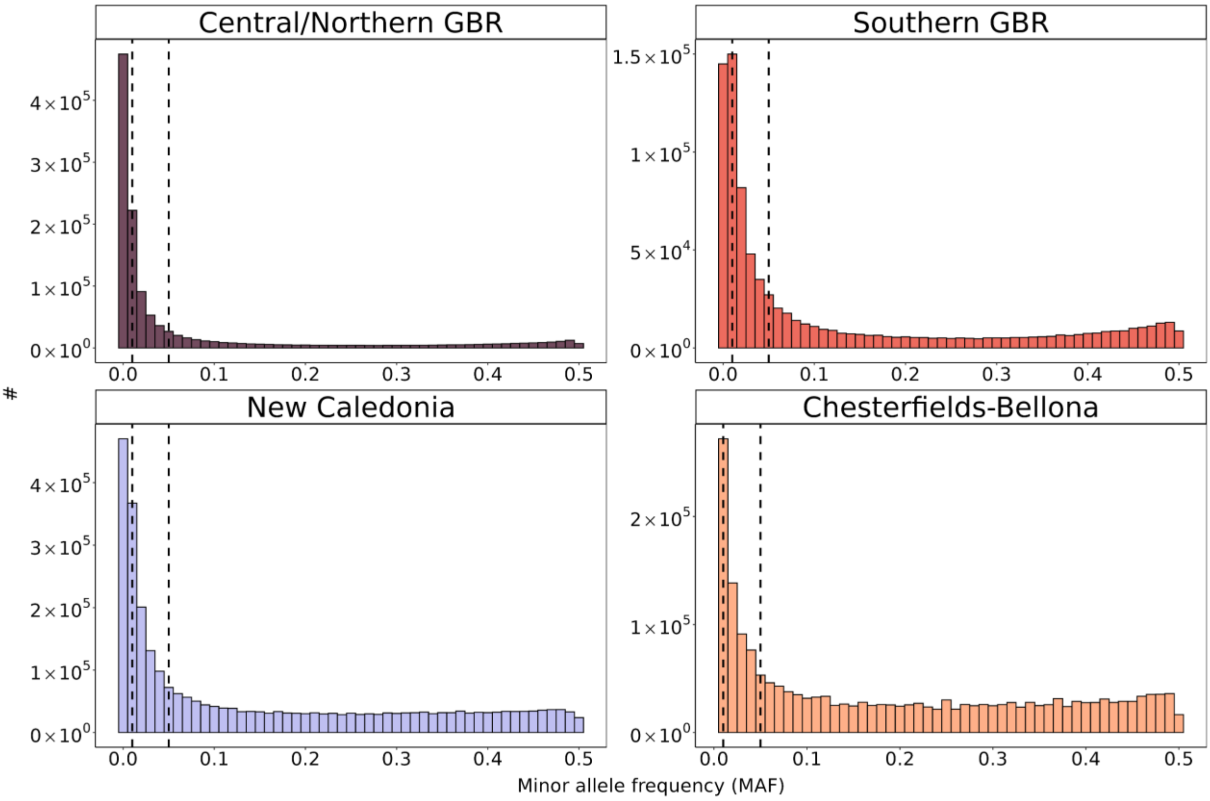


**Supplementary Fig. 27.** Distribution of minor allele frequency (MAF) within each *Acropora* cf. *spathulata* population using pre-imputation datasets with stringent genotype quality filters (GQ > 20). Minor and major alleles were defined based on their frequency within each population. Vertical dashed lines indicate MAF thresholds of 0.01 and 0.05.

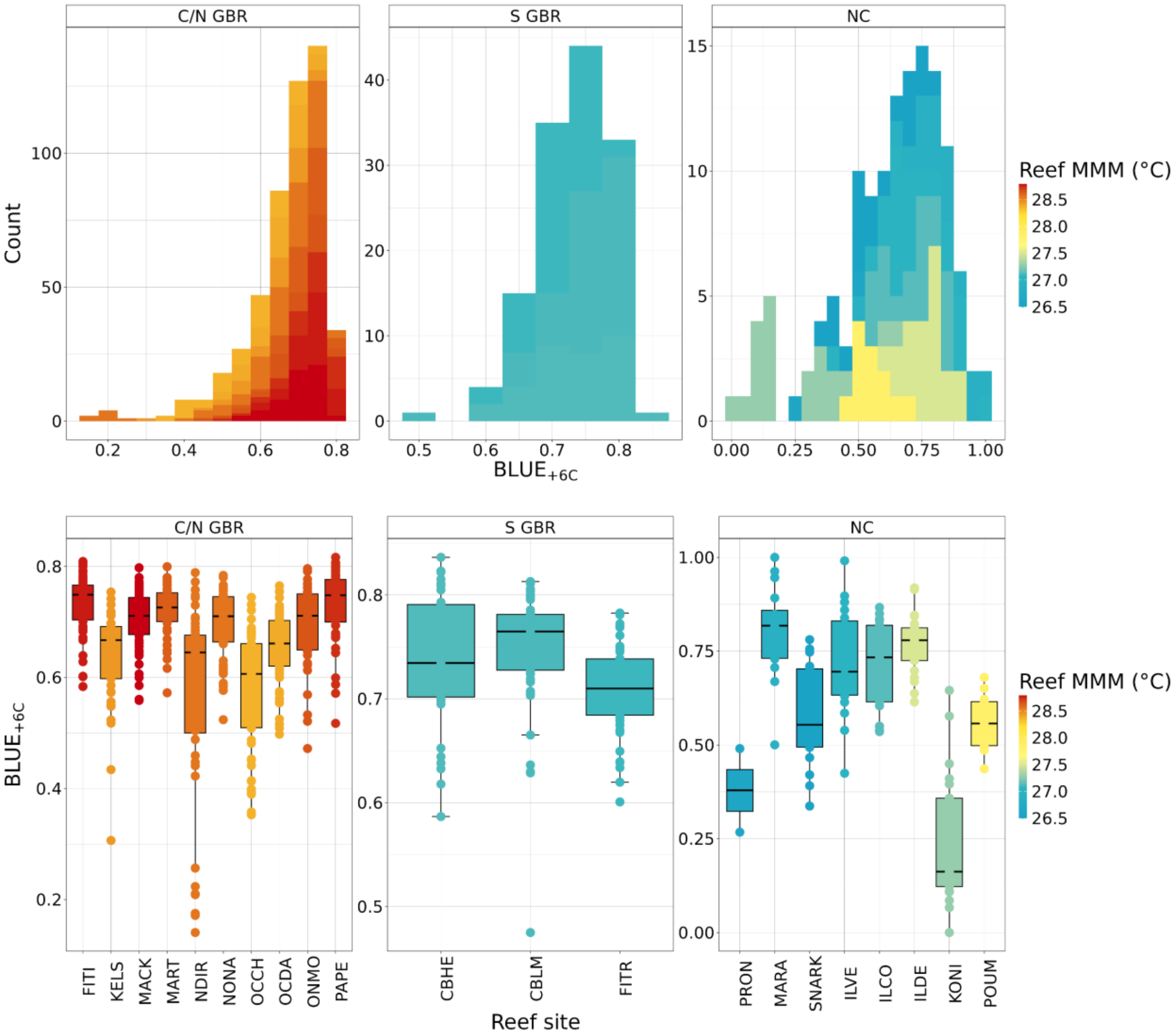


**Supplementary Fig. 28.** Distribution of acute heat stress tolerance estimated as the best linear unbiased estimates (BLUE) of chlorophyll content in the high temperature treatment (MMM+6°C) in *Acropora* cf. *spathulata* populations. For each population (facets: C/N GBR = central/northern Great Barrier Reef, S GBR = southern Great Barrier Reef, NC = New Caledonia), the top row shows the global distribution of colony-level $BLUE_{+6\,°C}$ estimates. Histogram bins are coloured according to the Maximum Monthly Mean sea surface temperature (MMM) of the reef of origin for each colony. The bottom row shows $BLUE_{+6\,°C}$ distributions across individual reef sites, with boxplots indicating the median (solid line), first and third quartiles (box), and 1.5 × interquartile range (whiskers). Each point represents a single colony-level ED25 estimate.

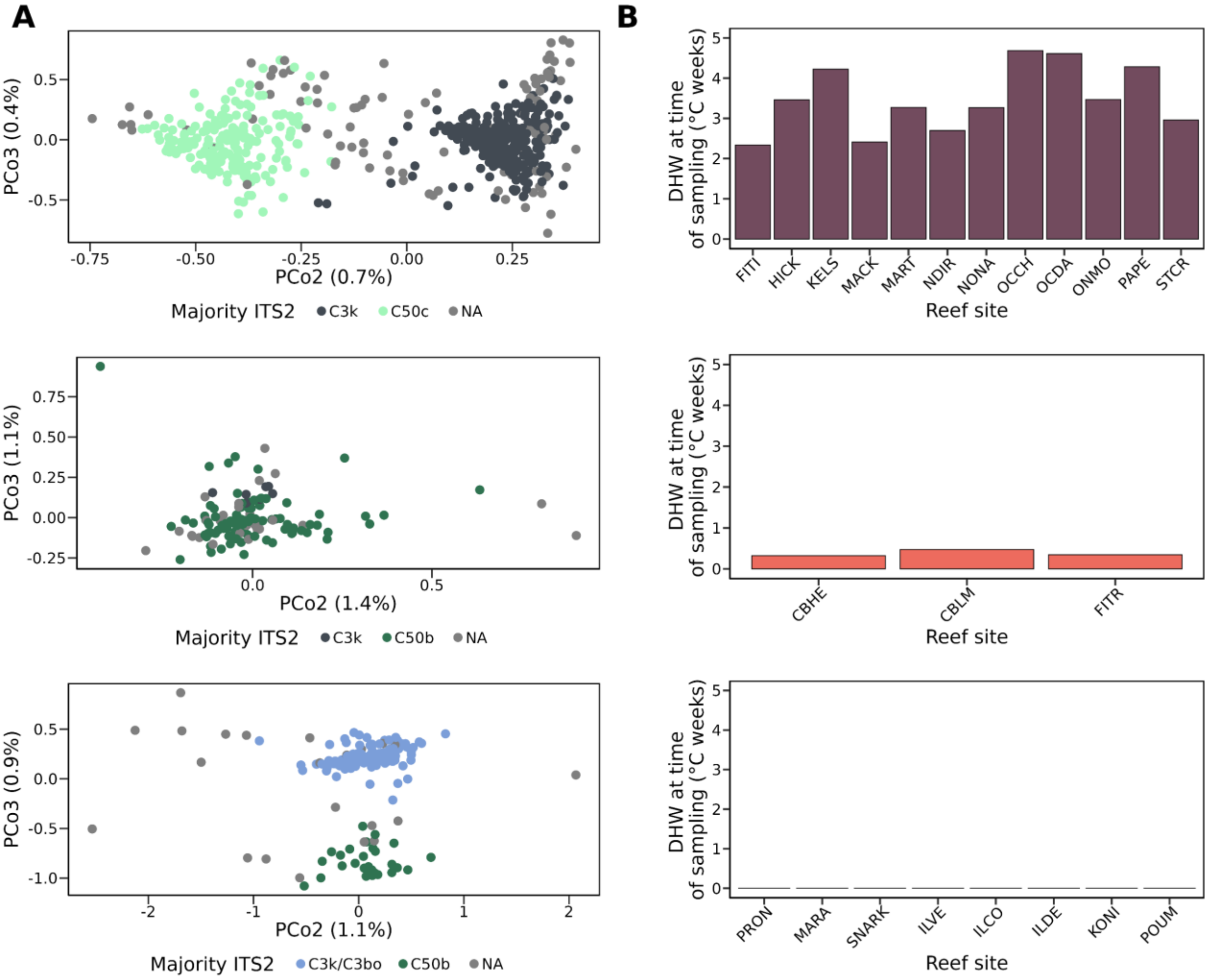


**Supplementary Fig. 29.** Distribution of covariates considered in association studies with acute heat stress phenotypes (Chlorophyll ED25 and $BLUE_{+6\,°C}$) for each population (top = central/northern GBR, middle = southern GBR, bottom = NC). (A) Principal coordinate analysis (PCoA) ordination of $\boldsymbol{D_2^S}$-derived distance computed from Symbiodiniaceae k-mer profiles[25]. The second and third axis providing the best separation among major symbiont taxa are shown. (B) Distribution of accumulated heat stress measured as Degree Heating Weeks (DHW) at the time of sampling shown to affect acute heat tolerance traits in a prior publication[8].

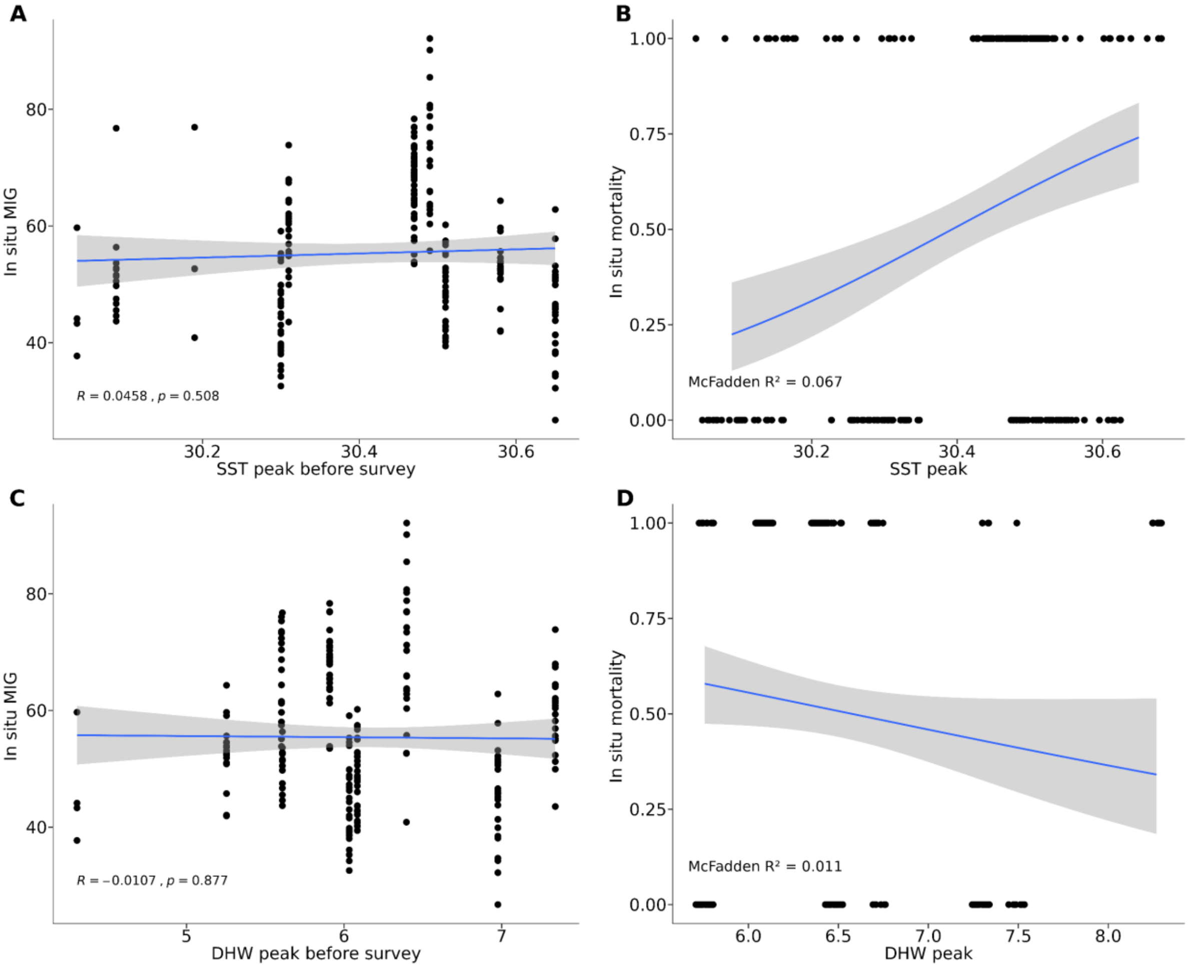


**Supplementary Fig. 30.** Bleaching and mortality of *Acropora* cf. *spathulata* in the central/northern GBR as a function of heat stress during the 2023–2024 marine heatwave. (A) Linear regression between colony pigmentation (MIG) and maximum sea surface temperatures (peak SST) experienced in the previous two months before the survey. Higher MIG indicates more intense bleaching. (C) Same for the regression with maximum degree heating weeks (DHW) before the survey. (B) Logistic regression between Mortality scored as binary trait (1: dead, 0: alive; $n$ = 169 colonies across 7 reefs) and peak SST. The solid line represents the fitted logistic regression curve and the shaded ribbon represents the 95% confidence interval of the fitted estimate. Pseudo-$R^2$ is shown. (D) Same for the regression with peak DHW.

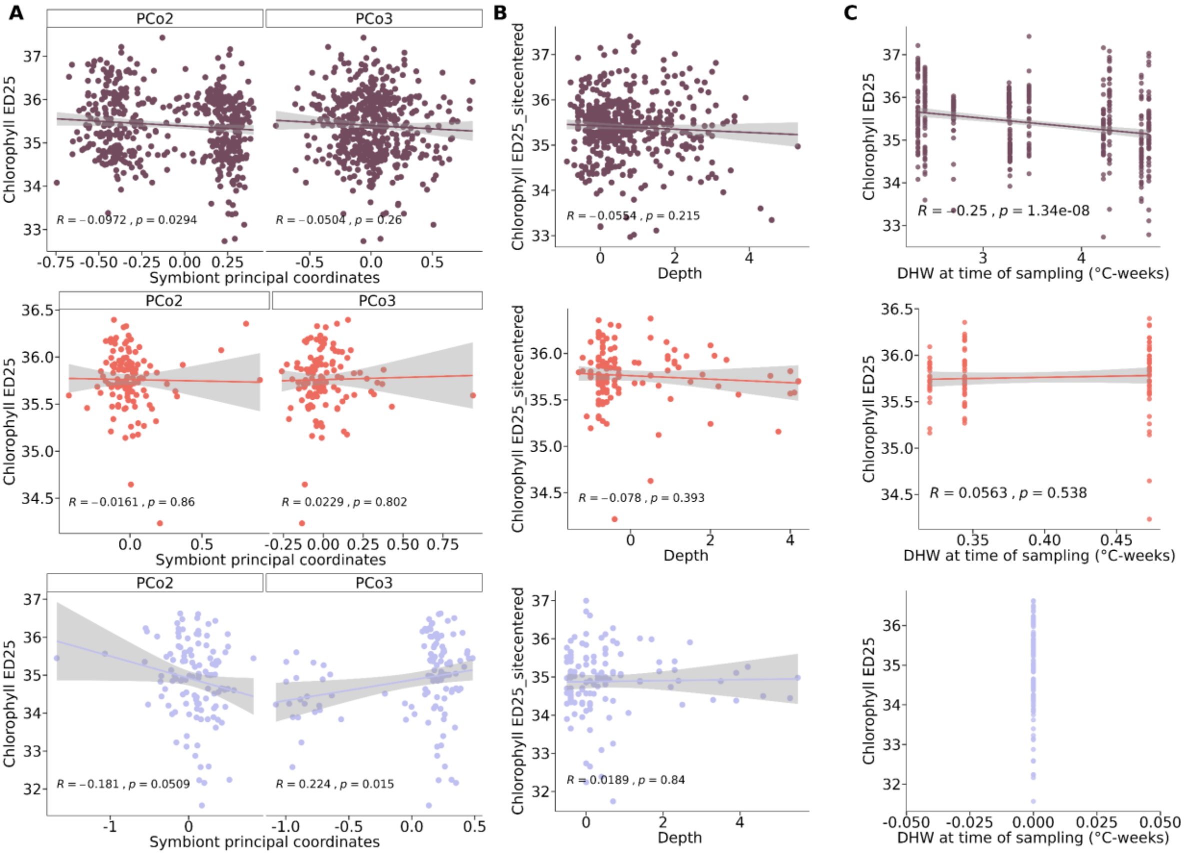


**Supplementary Fig. 31.** Correlation of covariates with Chlorophyll ED25 measured under acute heat stress. (A) Correlation of Chlorophyll ED25 with symbiont PCs showing the best discrimination of symbiont taxa. (B) Same with colony depth. Chlorophyll ED25 estimates were adjusted for site effects to account for small differences average sampling depth across reef sites. (C) Same with DHW at the time of sampling.

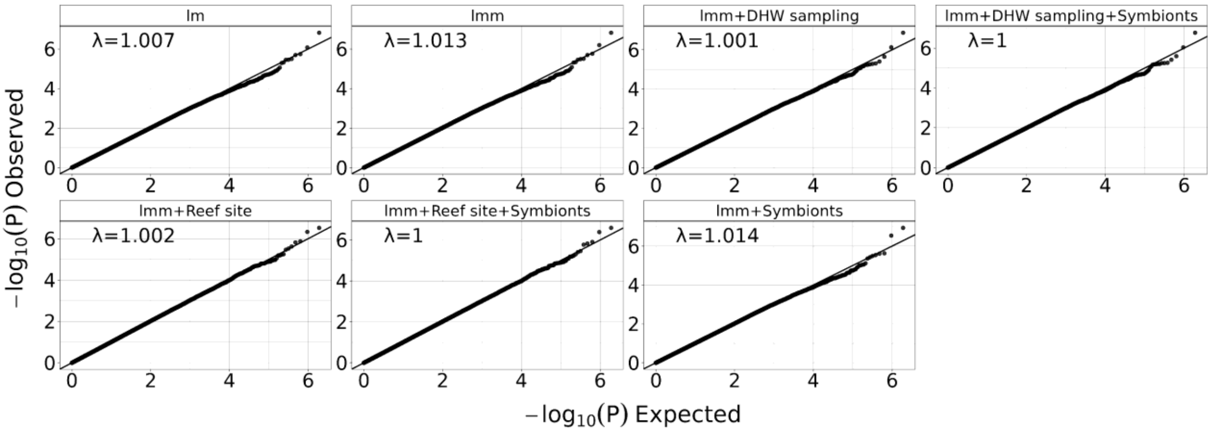


**Supplementary Fig. 32.** Quantile–quantile (QQ) plots of GWAS results for Chlorophyll ED25 in the central/northern GBR population for each model (facets). Observed $-\log_{10}(P$ values) are plotted against those expected under the null hypothesis of no association. Genomic inflation factors (λ) are reported for each model. *lm*: linear model, *lmm*: linear mixed-effect model (controlling for population structure), *lmm+*: linear mixed-effect model and including additional covariates as fixed effects.

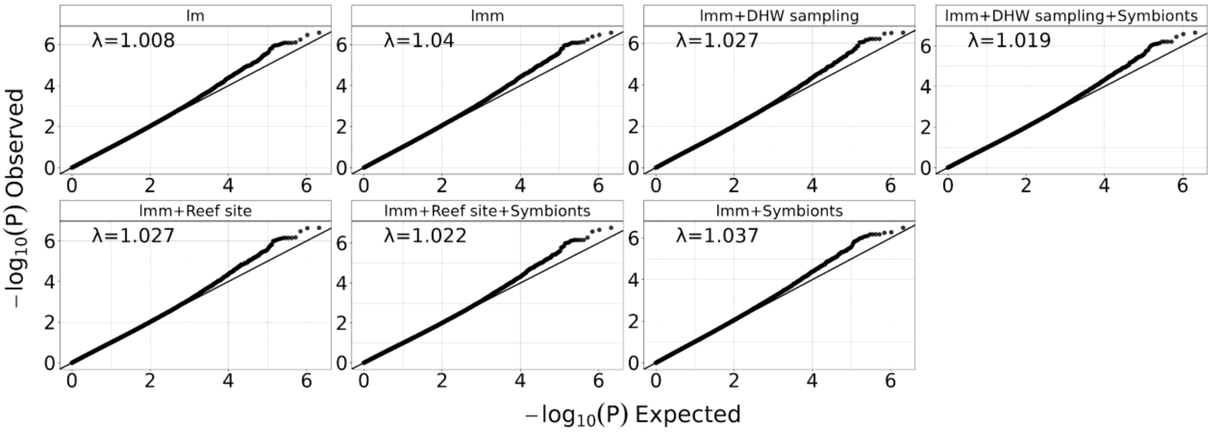


**Supplementary Fig. 33.** Quantile–quantile (QQ) plots of GWAS results for Chlorophyll ED25 in the southern GBR population for each model (facets). Observed $-\log_{10}(P$ values) are plotted against those expected under the null hypothesis of no association. Genomic inflation factors (λ) are reported for each model. *lm*: linear model, *lmm*: linear mixed-effect model (controlling for population structure), *lmm+*: linear mixed-effect model and including additional covariates as fixed effects.

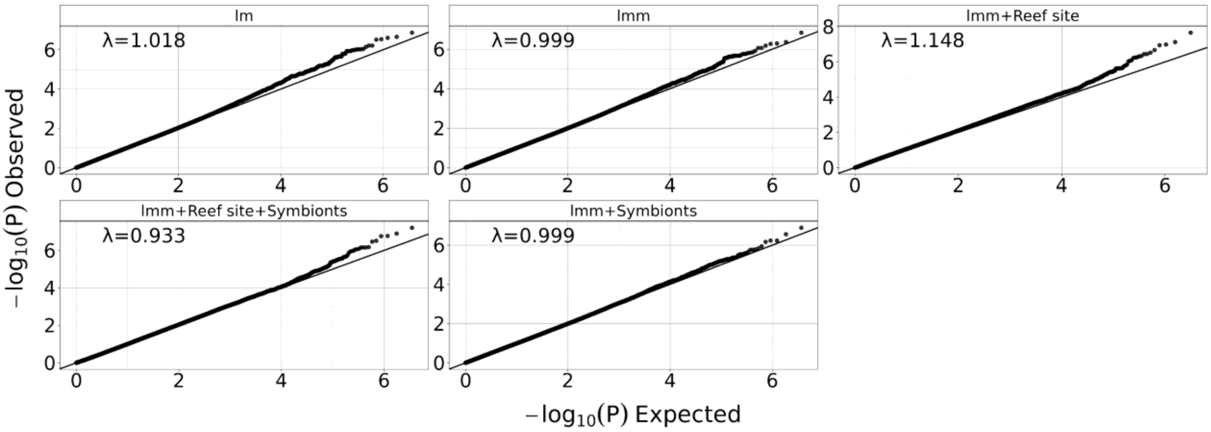


**Supplementary Fig. 34.** Quantile–quantile (QQ) plots of GWAS results for Chlorophyll ED25 in the New Caledonia population for each model (facets). Observed $-\log_{10}(P$ values) are plotted against those expected under the null hypothesis of no association. Genomic inflation factors (λ) are reported for each model. *lm*: linear model, *lmm*: linear mixed-effect model (controlling for population structure), *lmm+*: linear mixed-effect model and including additional covariates as fixed effects.

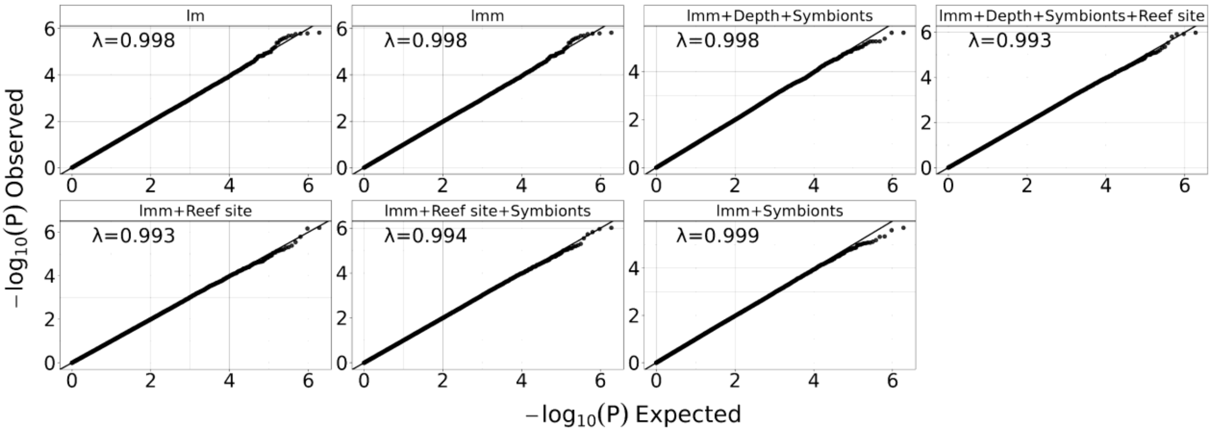


**Supplementary Fig. 35.** Quantile–quantile (QQ) plots of GWAS results for *in situ* bleaching (MIG) in the central/northern GBR population for each model (facets). Observed $-\log_{10}(P$ values) are plotted against those expected under the null hypothesis of no association. Genomic inflation factors (λ) are reported for each model. *lm*: linear model, *lmm*: linear mixed-effect model (controlling for population structure), *lmm+*: linear mixed-effect model and including additional covariates as fixed effects.

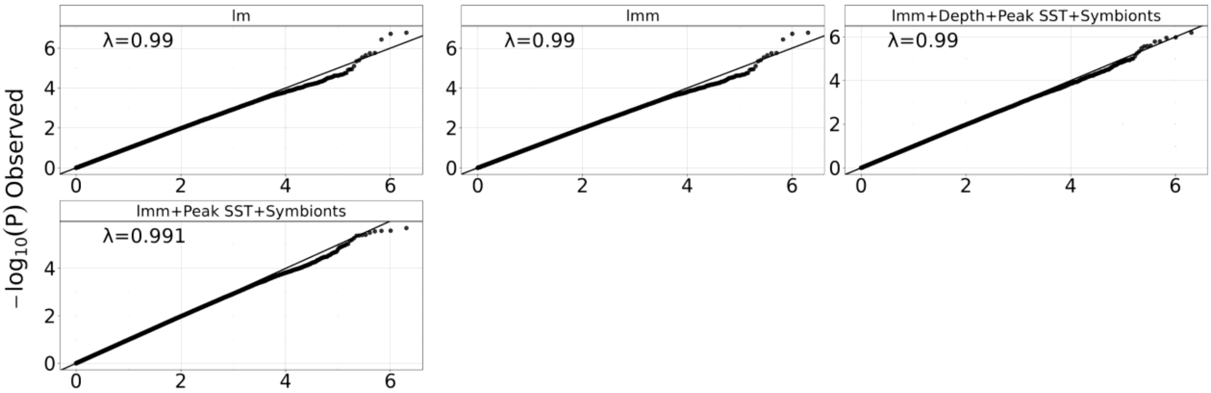


**Supplementary Fig. 36.** Quantile–quantile (QQ) plots of GWAS results for *in situ* mortality in the central/northern GBR population for each model (facets). Observed $-\log_{10}(P$ values) are plotted against those expected under the null hypothesis of no association. Genomic inflation factors ($\lambda$) are reported for each model. *lm*: linear model, *lmm*: linear mixed-effect model (controlling for population structure), *lmm*+: linear mixed-effect model and including additional covariates as fixed effects.

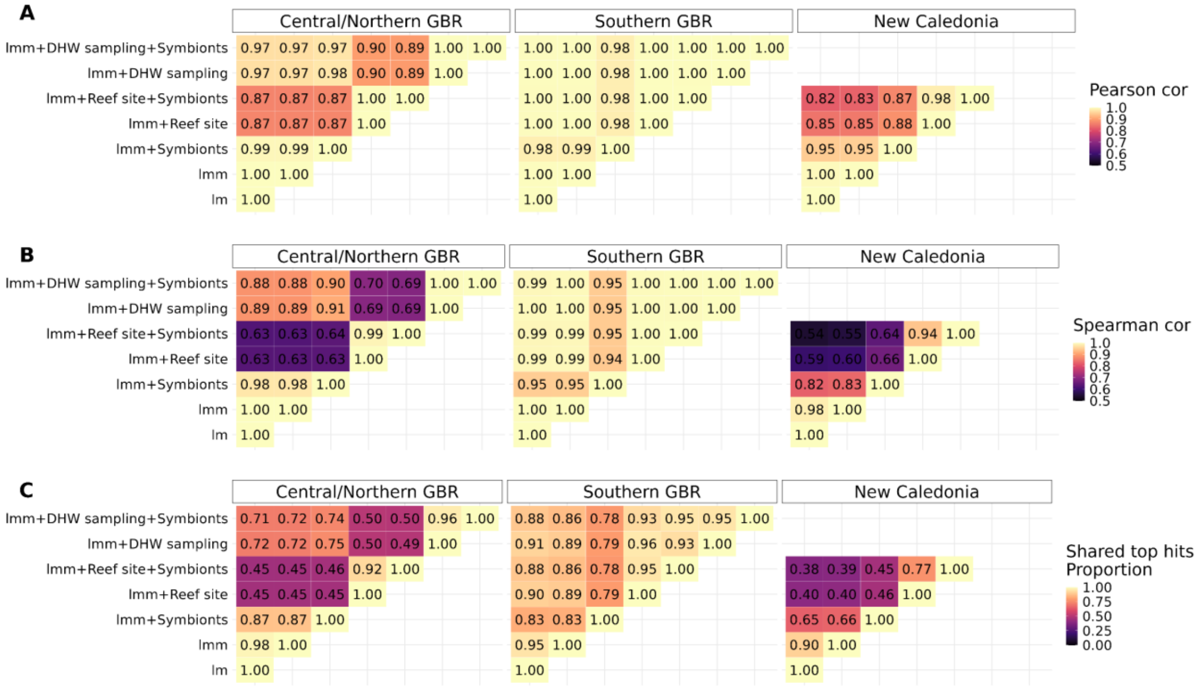


**Supplementary Fig. 37.** Correlation of GWAS results for acute Chlorophyll ED25 across GWAS models (rows and columns) and populations (facets). *lm*: linear model, *lmm*: linear mixed-effect model (controlling for population structure), *lmm+*: linear mixed-effect model and including additional covariates as fixed effects. (A) Pearson’s correlation of GWAS effect sizes ($\beta$), (B) Spearman’s correlation of GWAS $-\log_{10}(P \text{ values})$, (C) Proportion of shared top 1% SNP hits.

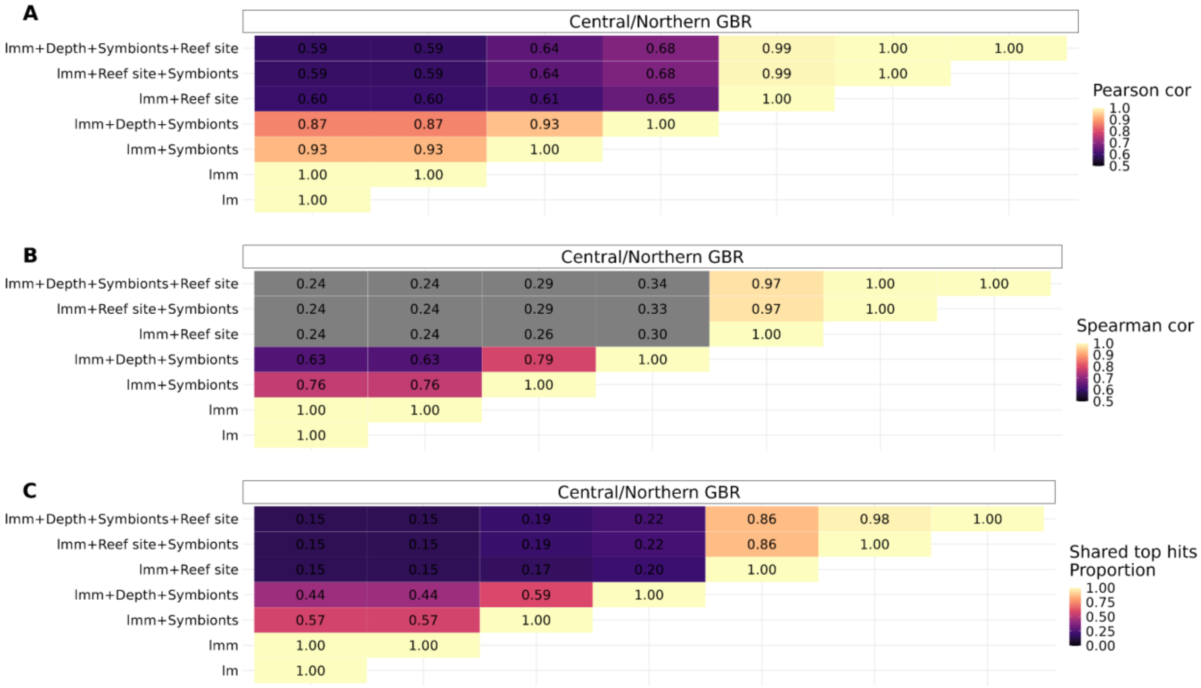


**Supplementary Fig. 38.** Correlation of GWAS results for *in situ* Bleaching (MIG) across GWAS models (rows and columns) for the central/northern GBR population. *lm*: linear model, *lmm*: linear mixed-effect model (controlling for population structure), *lmm*+: linear mixed-effect model and including additional covariates as fixed effects. (A) Pearson’s correlation of GWAS effect sizes ($\beta$), (B) Spearman’s correlation of GWAS $-\log_{10}(P \text{ values})$, (C) Proportion of shared top 1% SNP hits.

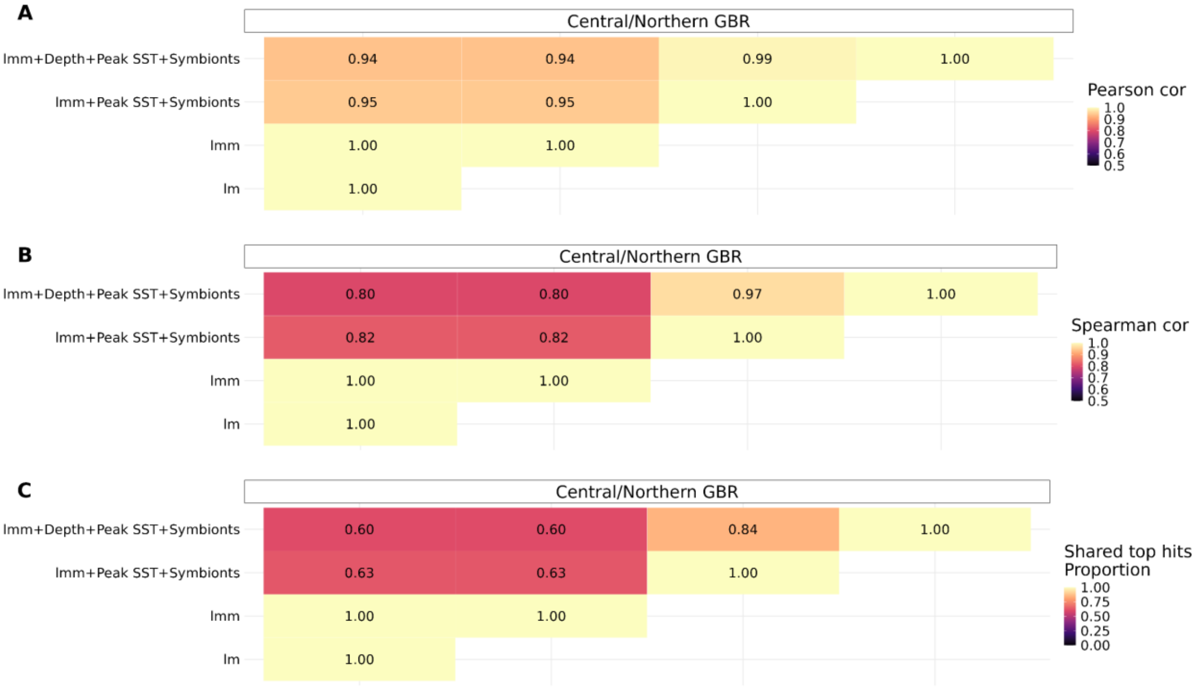


**Supplementary Fig. 39.** Correlation of GWAS results for *in situ* Mortality across GWAS models (rows and columns) for the central/northern GBR population. *lm*: linear model, *lmm*: linear mixed-effect model (controlling for population structure), *lmm*+: linear mixed-effect model and including additional covariates as fixed effects. (A) Pearson’s correlation of GWAS effect sizes ($\beta$), (B) Spearman’s correlation of GWAS $-\log_{10}(P$ values), (C) Proportion of shared top 1% SNP hits.

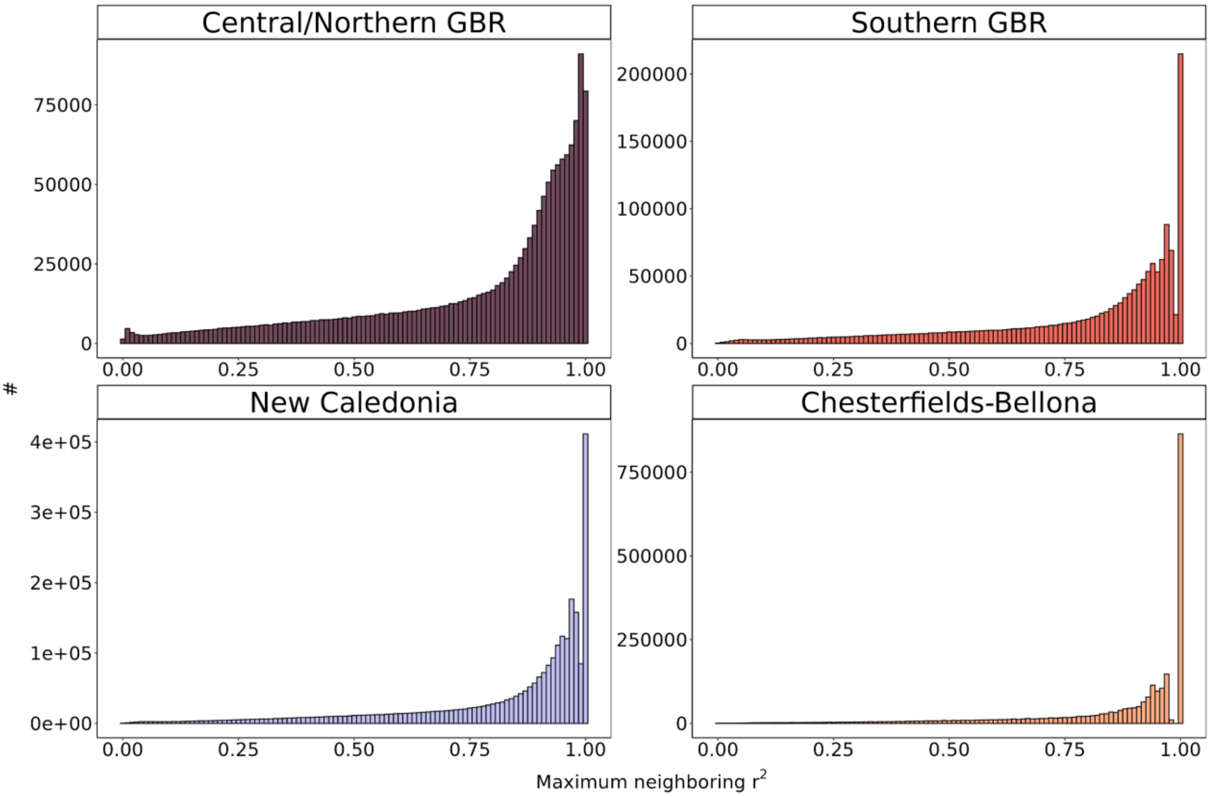


**Supplementary Fig. 40.** Distribution of the maximum pairwise correlation ($r^2$) between each genotyped SNP and neighbouring SNPs within a 10 kb window for each *Acropora* cf. *spathulata* population (facets).

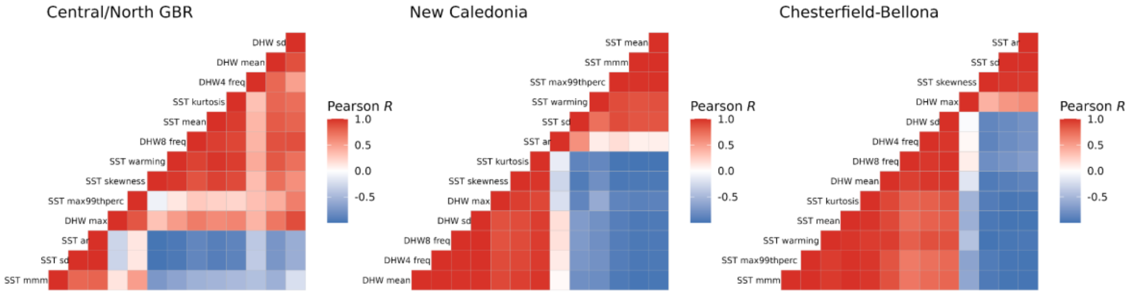


**Supplementary Fig. 41.** Collinearity among the thermal predictors considered for genotype–environment association analyses within each population. The heatmap shows pairwise Pearson's correlation coefficients among all predictor variables. SST = Sea Surface Temperature; DHW = Degree Heating Weeks.

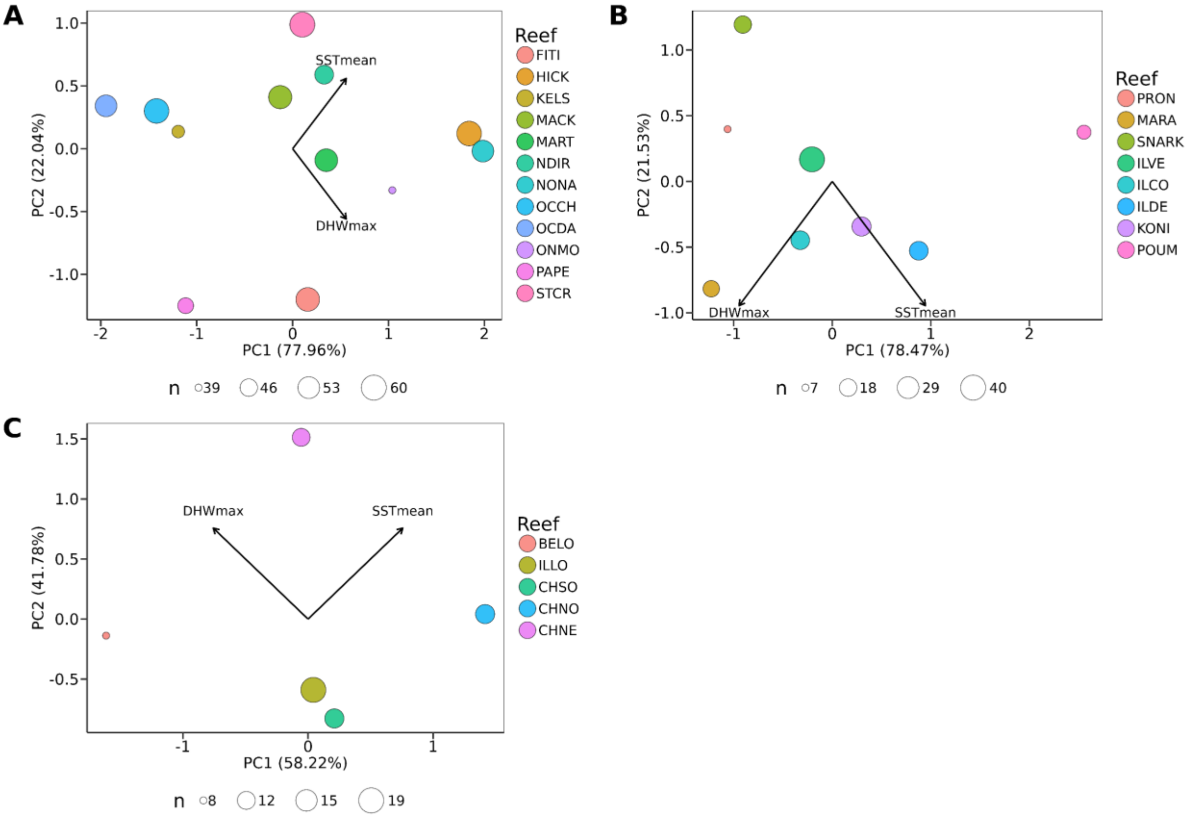


.

**Supplementary Fig. 42.** Principal component analysis of reef sites within each *Acropora* cf. *spathulata* population based on environmental variables used in GEAs. Arrows depict environmental variables loadings and dots reef sites with size proportional to the number of samples from each site. PC1and PC2 are shown with the proportion of variance explained by each component indicated in percentages.

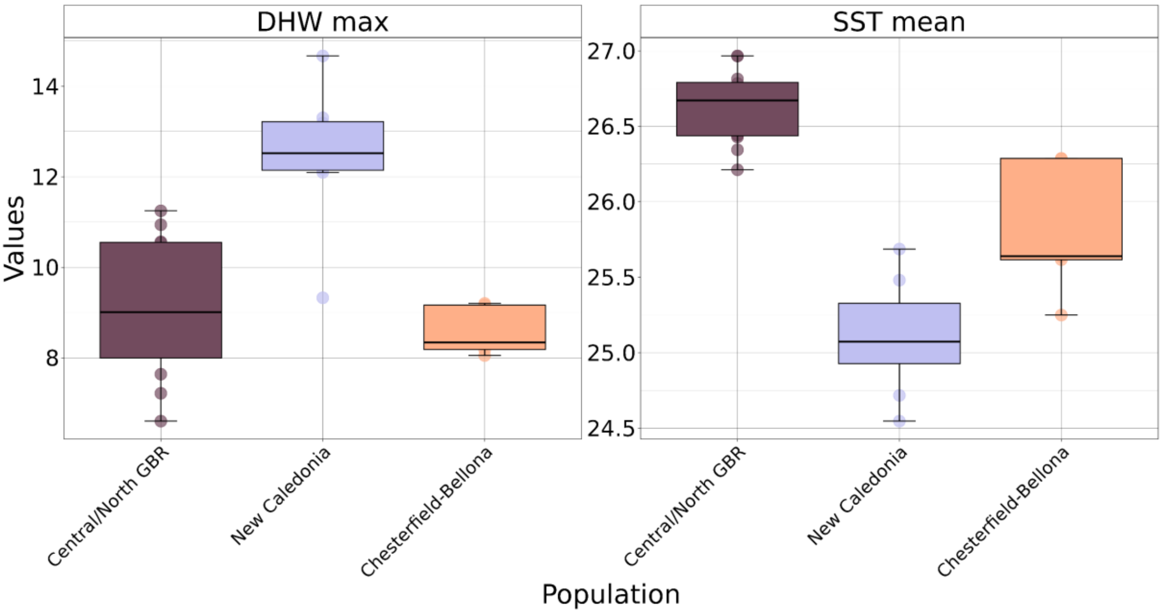


**Supplementary Fig. 43.** Distribution of environmental variables used in genotype by environment (GEA) analyses within each *Acropora* cf. *spathulata* population. Boxplots indicate the median (solid line), first and third quartiles (box), and 1.5 × interquartile range (whiskers) for each variable (facets).

### 3. Supplementary Tables

**Supplementary Table 1.** Summary of genomic variants and samples filtration steps. For each step and dataset, number of retained samples and single nucleotide polymorphisms (SNPs) are reported along filtration parameters. Numbers in bold indicate the number of samples in each dataset and numbers regular font the number of SNPs. Only filtration parameters specific to each dataset are reported. Other filtration parameters applied to all datasets are indicated in the methods section of the manuscript. C/N GBR: central/northern GBR population, S GBR: southern GBR population, NC: New Caledonia population, CB: Chesterfields-Bellona Coral Sea plateau population.

| | Filtration parameters | C/N GBR | S GBR | NC | CB |
|---|---|---|---|---|---|
| Pre-imputation filtration | MISS < 30%<br>GQ > 15 | **634**<br>7,786,775 | **170**<br>5,030,552 | **160**<br>10,050,181 | **79**<br>6,471,738 |
| Pop structure (PCA) | MISS < 20%<br>GQ > 20<br>MAF > 0.05<br>LD < 0.2 | **624**<br>46,652 | **133**<br>43,278 | **157**<br>68,283 | **67**<br>44,485 |
| Local genomic structure | MISS < 20%<br>GQ > 20<br>MAF > 0.05 | **624**<br>150,054 | **133**<br>134,253 | **157**<br>388,564 | **67**<br>456,795 |
| $h^2_{SNP}$ | MISS < 5,10,20%<br>GQ > 15, 20<br>MAF > 0.05<br>HWE > 1e-10 | See Supplementary Table 5 | | | |
| Post-imputation filtration | MAF > 0.05<br>GF < 95% | **624**<br>2,070,076 | **133**<br>2,164,409 | **157**<br>3,784,696 | **67**<br>3,460,858 |
| LD decay | MAF > 0.1 | **624**<br>1,508,082 | **133**<br>1,585,964 | **157**<br>2,651,415 | **67**<br>2,468,657 |
| GWAS | HWE > 1e-10 | **624**<br>2,027,852 | **133**<br>2,103,034 | **157**<br>3,707,542 | |
| GEAs | LD < 0.9<br>Nsamples/reef > 5 | **624**<br>1,555,085 | | **157**<br>2,368,099 | **67**<br>1,868,721 |

**Supplementary Table 2.** Variance decomposition of acute heat tolerance traits using linear mixed effect models. For each trait and treatment, variance components were estimated using linear mixed-effect models. SD values are the standard deviation of the random effect distributions. Percentages indicate the proportion of total variance explained by each component. tColony represents colony-level repeatability, defined as Colony% / (Colony% + Residual%) and quantifies consistency among replicate fragments within colonies.

<table>
<tr><td colspan="8">GBR $F_vF_m$ model: $F_vF_m$ ~1 +(1|Reef site)+(1|Reef site:Colony)</td></tr>
<tr><th>Treatment</th><th>$SD_{Site}$</th><th>$SD_{Colony}$</th><th>$SD_{Residual}$</th><th>$Site_{\%}$</th><th>$Colony_{\%}$</th><th>$Residual_{\%}$</th><th>$t_{Colony}$</th></tr>
<tr><td>MMM</td><td>0.04</td><td>0.04</td><td>0.05</td><td>29.17</td><td>24.44</td><td>46.39</td><td>0.35</td></tr>
<tr><td>+3C</td><td>0.05</td><td>0.04</td><td>0.05</td><td>30.75</td><td>26.50</td><td>42.75</td><td>0.38</td></tr>
<tr><td>+6C</td><td>0.05</td><td>0.04</td><td>0.05</td><td>39.23</td><td>21.41</td><td>39.35</td><td>0.35</td></tr>
<tr><td>+9C</td><td>0.07</td><td>0.04</td><td>0.10</td><td>30.55</td><td>8.86</td><td>60.59</td><td>0.13</td></tr>
<tr><td colspan="8">GBR NDVI model: NDVI ~1 +(1|Reef site)+(1|Reef site:Colony)</td></tr>
<tr><th>Treatment</th><th>$SD_{Site}$</th><th>$SD_{Colony}$</th><th>$SD_{Residual}$</th><th>$Site_{\%}$</th><th>$Colony_{\%}$</th><th>$Residual_{\%}$</th><th>$t_{Colony}$</th></tr>
<tr><td>MMM</td><td>0.05</td><td>0.06</td><td>0.06</td><td>28.62</td><td>40.87</td><td>30.51</td><td>0.57</td></tr>
<tr><td>+3C</td><td>0.05</td><td>0.06</td><td>0.06</td><td>29.93</td><td>36.20</td><td>33.87</td><td>0.52</td></tr>
<tr><td>+6C</td><td>0.06</td><td>0.07</td><td>0.06</td><td>27.67</td><td>44.68</td><td>27.65</td><td>0.62</td></tr>
<tr><td>+9C</td><td>0.11</td><td>0.07</td><td>0.10</td><td>44.29</td><td>19.93</td><td>35.78</td><td>0.36</td></tr>
<tr><td colspan="8">NC RedInt model: RedInt ~1+(1|Reef site)+(1|Reef site:Colony)</td></tr>
<tr><th>Treatment</th><th>$SD_{Site}$</th><th>$SD_{Colony}$</th><th>$SD_{Residual}$</th><th>$Site_{\%}$</th><th>$Colony_{\%}$</th><th>$Residual_{\%}$</th><th>$t_{Colony}$</th></tr>
<tr><td>MMM</td><td>19.23</td><td>18.05</td><td>18.06</td><td>36.20</td><td>31.88</td><td>31.92</td><td>0.50</td></tr>
<tr><td>+3C</td><td>21.68</td><td>18.69</td><td>17.90</td><td>41.24</td><td>30.65</td><td>28.11</td><td>0.52</td></tr>
<tr><td>+6C</td><td>26.93</td><td>20.94</td><td>17.92</td><td>48.85</td><td>29.53</td><td>21.62</td><td>0.58</td></tr>
<tr><td>+9C</td><td>19.67</td><td>18.73</td><td>27.29</td><td>26.11</td><td>23.65</td><td>50.24</td><td>0.32</td></tr>
</table>

**Supplementary Table 3.** Estimation of SNP-based heritability ($h^2_{SNP}$) for the different populations and traits. For each dataset, estimates and standard errors of $h^2_{SNP}$ are indicated for genomic relationship matrices computed from different missingness levels and fitted covariates. “–” indicates unreliable heritability estimates, characterized by large standard errors (SE > 1) and $h^2_{SNP}$ estimates at the parameter boundaries (0 or 1). Given large uncertainties in estimates for *in situ* traits and chlorophyll ED25 for southern GBR and NC when using sufficiently large number of SNPs to tag most causal variants, only results for chlorophyll ED25 in the central/northern GBR are reported in the main text.

| Population | Trait | Metric | *n* | Covariates | GQ filter | MISS filter | N SNPs | $h^2_{SNP}$ (SE) |
|---|---|---|---|---|---|---|---|---|
| central/northern GBR | Chlorophyll | $BLUE_{+6\ °C}$ | 505 | Reef site | 20 | 5% | 1,259 | 0.12 (0.08) |
| | | | | | 20 | 10% | 11,360 | 0.19 (0.16) |
| | | | | | 20 | 20% | 58,218 | 0.11 (0.25) |
| | | | | | 15 | 30% | 1,877,778 | - |
| central/northern GBR | Chlorophyll | ED25 | 502 | Reef site | 20 | 5% | 1,259 | 0.21 (0.09) |
| | | | | | 20 | 10% | 11,360 | 0.31 (0.17) |
| | | | | | 20 | 20% | 58,218 | 0.56 (0.24) |
| | | | | | 15 | 30% | 1,877,778 | 0.13 (0.46) |
| southern GBR | Chlorophyll | $BLUE_{+6\ °C}$ | 133 | Reef site | 20 | 5% | 2,605 | 0.09 (0.08) |
| | | | | | 20 | 10% | 18,751 | - |
| | | | | | 20 | 20% | 93,944 | - |
| | | | | | 15 | 30% | 2,096,903 | - |
| southern GBR | Chlorophyll | ED25 | 122 | Reef site | 20 | 5% | 2,605 | 0.05 (0.38) |
| | | | | | 20 | 10% | 18,751 | 0.16 (0.63) |
| | | | | | 20 | 20% | 93,944 | - |
| | | | | | 15 | 30% | 2,096,903 | - |
| NC | Chlorophyll | $BLUE_{+6\ °C}$ | 132 | Reef site | 20 | 5% | 6,469 | 0.02 (0.32) |
| | | | | | 20 | 10% | 38,902 | 0.005 (0.48) |
| | | | | | 20 | 20% | 305,409 | - |
| | | | | | 15 | 30% | 3,705,878 | - |
| NC | Chlorophyll | ED25 | 117 | Reef site | 20 | 5% | 6,469 | 0.24 (0.45) |
| | | | | | 20 | 10% | 38,902 | 0.47 (0.80) |
| | | | | | 20 | 20% | 305,409 | - |
| | | | | | 15 | 30% | 3,705,878 | 0.32 (1.97) |
| central/northern GBR | *in situ* bleaching | MIG | 211 | Reef site | 20 | 5% | 1,225 | - |
| | | | | | 20 | 10% | 11,349 | 0.74 (0.32) |
| | | | | | 20 | 20% | 58,130 | - |
| | | | | | 15 | 30% | 1,877,819 | |
| central/northern GBR | *in situ* mortality | Mortality | 211 | Peak SST | 20 | 5% | 1,225 | 0.04 (0.17) |
| | | | | | 20 | 10% | 11,349 | 0.25 (0.38) |
| | | | | | 20 | 20% | 58,130 | - |
| | | | | | 15 | 30% | 1,877,819 | - |

**Supplementary Table 4.** Summary of number of significant signals identified through association studies with phenotypes (GWAS) and environmental gradients (GEAs) for different significance threshold at the SNP level (number of clusters) and 10-kb genomic window level. C/N GBR: central/northern GBR, S GBR: southern GBR, NC: New Caledonia, Chl ED25: acute Chlorophyll ED25, MIG: *in situ* bleaching.

| Dataset | Method | Associated variables | #SNPs (FWER < 0.05) | #SNPs Permutation-based threshold | #Windows (WZA FDR < 0.05) |
| --- | --- | --- | --- | --- | --- |
| C/N GBR | GEA | SSTmean; DHWmax | 81 | - | 48 |
| NC | GEA | SSTmean; DHWmax | 86 | - | 24 |
| CB | GEA | SSTmean; DHWmax | 38 | - | 26 |
| C/N GBR | GWAS | Chl ED25 | 1 | 0 | 105 |
| S GBR | GWAS | Chl ED25 | 2 | 0 | 114 |
| NC | GWAS | Chl ED25 | 3 | 0 | 142 |
| C/N GBR | GWAS | MIG | 0 | 0 | 100 |
| C/N GBR | GWAS | Mortality | 0 | 0 | 146 |

**Supplementary Table 5.** Top GWAS associations across *Acropora* cf. *spathulata* populations and heat tolerance traits. For each population and trait, the five most significant SNP clusters are shown with the number of SNPS (#) and the minimum $P$ value across the LD-block. For intragenic SNPs, the location and annotated protein function of the corresponding gene is shown, along known differential gene expression (DGE) from Dixon et al. [26] (+: up-regulation, -: down-regulation, ns: non-significant, ?:unknown). For intergenic SNPs, the location and annotation of genes located ± 10 kb from its position are shown, along the relative SNP position (AFE: After end, BFD: before start). C/N GBR: central/northern GBR, S GBR: southern GBR, NC: New Caledonia, Chl ED25: acute Chlorophyll ED25, MIG: *in situ* bleaching.

| SNPs | | | | | | Genes | | | | | | |
|---|---|---|---|---|---|---|---|---|---|---|---|---|
| **Pop** | **Trait** | **#** | **Chr** | **Pos** | ***P*** | **LocusID** | **Ortholog name** | **Start** | **End** | **Distance** | **Annotation** | **DGE** |
| C/N GBR | Chl ED25 | 1 | 8 | 4648396 | $2.6 \times 10^{-07}$ | LOC122960238 | - | 4645800 | 4648217 | 179 AFE | - | ? |
| C/N GBR | Chl ED25 | 2 | 1 | 10574211 | $4.1 \times 10^{-07}$ | LOC114967968 | TM129 | 10573770 | 10578850 | Intragenic | transmembrane protein 129, E3 ubiquitin ligase | - |
| | | | | | | LOC114967969 | RABEK | 10564467 | 10573763 | 448 AFE | rab9 effector protein with kelch motifs-like | + |
| C/N GBR | Chl ED25 | 12 | 2 | 25194529 | $1.3 \times 10^{-06}$ | LOC114947776 | HMCN1 | 25138187 | 25207584 | intragenic | scavenger receptor cysteine-rich domain superfamily protein-like | ? |
| C/N GBR | Chl ED25 | 1 | 8 | 923836 | $1.5 \times 10^{-06}$ | LOC114965549 | FD3 | 927095 | 929084 | 3259 BFS | - | - |
| C/N GBR | Chl ED25 | 2 | 4 | 15161329 | $3.9 \times 10^{-06}$ | LOC114958378 | NUP62 | 15160563 | 15175040 | intragenic | - | ? |
| S GBR | Chl ED25 | 12 | 9 | 60745 | $1.7 \times 10^{-07}$ | LOC114961250 | WDFY3 | 56676 | 104745 | intragenic | WD repeat and FYVE domain containing 3 | ? |
| S GBR | Chl ED25 | 11 | 9 | 60745 | $1.7 \times 10^{-07}$ | LOC114961251 | VKGC | 51254 | 57210 | 3535 AFE | gamma-glutamyl carboxylase | ? |
| S GBR | Chl ED25 | 13 | 11 | 15041734 | $2.2 \times 10^{-07}$ | LOC114961679 | MPP7 | 15030467 | 15043010 | intragenic | MAGUK p55 subfamily member 4-like | + |
| S GBR | Chl ED25 | 1 | 11 | 15041734 | $2.2 \times 10^{-07}$ | LOC114961686 | SLX9 | 15043110 | 15048325 | 1376 BFS | SLX9 ribosome biogenesis factor | ? |
| S GBR | Chl ED25 | 3 | 12 | 2882402 | $2.7 \times 10^{-07}$ | LOC114953610 | NPTX2 | 2860745 | 2902452 | intragenic | - | ? |
| NC | Chl ED25 | 26 | 6 | 4741401 | $6.2 \times 10^{-08}$ | LOC114974991 | ATG13 | 4740866 | 4753273 | intragenic | autophagy related 13 | ? |
| NC | Chl ED25 | 9 | 6 | 4762442 | $1.3 \times 10^{-07}$ | LOC114974860 | AP2A2 | 4753440 | 4771748 | intragenic | AP-2 complex subunit alpha-2-like | ? |
| NC | Chl ED25 | 13 | 6 | 4704610 | $3.1 \times 10^{-07}$ | LOC114975023 | API5 | 4698997 | 4713288 | intragenic | apoptosis inhibitor 5 | - |
| NC | Chl ED25 | 6 | 9 | 14925108 | $3.4 \times 10^{-07}$ | LOC114965949 | - | 14919000 | 14934511 | intragenic | - | ? |
| NC | Chl ED25 | 3 | 13 | 4903915 | $1.7 \times 10^{-06}$ | LOC114971017 | TUTLB | 4880743 | 4912672 | intragenic | - | ? |
| C/N GBR | MIG | 9 | 2 | 21917112 | $2.4 \times 10^{-06}$ | LOC114963828 | ADRB2 | 21907100 | 21923115 | intragenic | beta-2 adrenergic receptor-like | + |

| | | | | | | | | | | | | |
|---|---|---|---|---|---|---|---|---|---|---|---|---|
| C/N GBR | MIG | 3 | 9 | 7017096 | $2.4 \times 10^{-06}$ | LOC114960565 | PYRD1 | 7015207 | 7017839 | intragenic | putative NADH dehydrogenase | ? |
| C/N GBR | MIG | 7 | 5 | 18731073 | $4.2 \times 10^{-06}$ | LOC114971694 | KCP | 18722864 | 18731823 | intragenic | cysteine-rich motor neuron 1 protein-like | ? |
| C/N GBR | MIG | 5 | 1 | 4039795 | $5.5 \times 10^{-06}$ | LOC114950403 | PRM1A | 4019585 | 4049374 | intragenic | prominin-1-A-like | ? |
| C/N GBR | MIG | 15 | 1 | 13196876 | $5.5 \times 10^{-06}$ | LOC114964825 | PIAS3 | 13195528 | 13208359 | intragenic | E3 SUMO-protein ligase PIAS3-like | ns |
| C/N GBR | Mortality | 4 | 10 | 8051044 | $6.4 \times 10^{-07}$ | LOC114968981 | TENR | 8048930 | 8051670 | intragenic | ryncolin-1-like | ? |
| C/N GBR | Mortality | 10 | 14 | 5333996 | $1.0 \times 10^{-06}$ | LOC114970780 | DYHC1 | 5291798 | 5364415 | intragenic | dynein cytoplasmic 1 heavy chain 1 | ? |
| C/N GBR | Mortality | 4 | 3 | 19129284 | $1.6 \times 10^{-06}$ | LOC114971851 | RBM26 | 19126524 | 19145608 | intragenic | RNA-binding protein 26-like | ? |
| C/N GBR | Mortality | 2 | 2 | 1856136 | $1.6 \times 10^{-06}$ | LOC114958466 | MFS12 | 1852317 | 1868857 | intragenic | - | - |
| C/N GBR | Mortality | 4 | 5 | 5340181 | $2.5 \times 10^{-06}$ | LOC114965252 | VIAAT | 5336537<br>5316923 | 5341150<br>5335915 | Intragenic<br>4266 AFE | vesicular inhibitory amino acid transporter-like<br>nitric oxide synthase trafficking | ?<br>? |

**Supplementary Table 6.** Top GEAs associations across *Acropora* cf. *spathulata* populations. For each population, the top 10 10-kb genomic windows showing the strongest associations with thermal predictors ($SST_{mean}$ and $DHW_{max}$) are shown along their $Z_{WZA}$ $P$ value. The location and annotated protein function of genes overlapping with the windows are shown, along known differential gene expression (DGE) from Dixon et al. [26] (+: up-regulation, -: down-regulation, ns: non-significant, ?:unknown). C/N GBR: central/northern GBR, NC: New Caledonia, CB: Chesterfields-Bellona.

| | **Genomic windows** | | | | **Genes** | | | | | |
|---|---|---|---|---|---|---|---|---|---|---|
| **Pop** | **Chr** | **Window Start** | **Window end** | ***P*** | **LocusID** | **Ortholog name** | **Start** | **End** | **Annotation** | **DGE** |
| C/N GBR | 4 | 18710000 | 18720000 | $1.1 \times 10^{-13}$ | LOC114971618 | RHG05 | 18707227 | 18741031 | rho GTPase-activating protein 5-like | ? |
| C/N GBR | 3 | 7140000 | 7150000 | $4.7 \times 10^{-12}$ | LOC114963922 | | 7141725 | 7145082 | - | ? |
| C/N GBR | 4 | 16880000 | 16890000 | $5.0 \times 10^{-08}$ | LOC114967733 | TATD3 | 16886155 | 16898619 | putative deoxyribonuclease TATDN3 | ns |
| C/N GBR | 11 | 7660000 | 7670000 | $2.8 \times 10^{-07}$ | LOC114975607<br>LOC114975622 | BTBD7<br>- | 7644691<br>7669454 | 7662467<br>7671211 | BTB/POZ domain-containing protein 7-like<br>- | ?<br>? |
| C/N GBR | 10 | 2010000 | 2020000 | $4.9 \times 10^{-07}$ | | | | | - | ? |
| C/N GBR | 2 | 37220000 | 37230000 | $3.4 \times 10^{-06}$ | LOC114961712<br>LOC114961714<br>LOC114975996 | IDE<br>CP26A<br>MEG11 | 37229271<br>37215793<br>4180980 | 37253587<br>37228205<br>4206015 | insulin degrading enzyme<br>-<br>- | ?<br>ns<br>? |
| C/N GBR | 13 | 6140000 | 6150000 | $4.3 \times 10^{-06}$ | LOC114969651 | 5HT1B | 6144701 | 6152696 | lysophosphatidic acid receptor 1-like | ? |
| C/N GBR | 10 | 16940000 | 16950000 | $4.5 \times 10^{-06}$ | LOC114960933 | | 16949743 | 16951982 | - | ns |
| C/N GBR | 8 | 150000 | 160000 | $4.6 \times 10^{-06}$ | LOC114961923 | AGRIN | 115464 | 231617 | - | + |
| NC | 7 | 16510000 | 16520000 | $9.9 \times 10^{-10}$ | LOC114962828<br>LOC114962857 | -<br>S39A9 | 16513740<br>16501551 | 16525662<br>16536323 | -<br>solute carrier family 39 member 9 | +<br>? |
| NC | 8 | 5830000 | 5840000 | $3.7 \times 10^{-08}$ | LOC114957554 | GR101 | 5829572 | 5880797 | - | - |
| NC | 9 | 7320000 | 7330000 | $5.2 \times 10^{-07}$ | LOC122962626 | PIDD1 | 7319023 | 7332293 | - | ns |
| NC | 3 | 30000 | 40000 | $8.0 \times 10^{-07}$ | LOC122959018 | S18B1 | 24826 | 38518 | MFS-type transporter SLC18B1-like | - |
| NC | 2 | 13340000 | 13350000 | $1.1 \times 10^{-06}$ | LOC114960245 | SYCP1 | 13331601 | 13343951 | - | ? |
| NC | 6 | 320000 | 330000 | $2.1 \times 10^{-06}$ | LOC114964633 | ECE1 | 312200 | 340279 | endothelin-converting enzyme homolog | ? |
| NC | 3 | 17680000 | 17690000 | $2.9 \times 10^{-06}$ | LOC114971281<br>LOC122959706 | TENA<br>BARK | 17626069<br>17626069 | 17799974<br>17799974 | -<br>- | +<br>? |
| NC | 5 | 13800000 | 13810000 | $4.4 \times 10^{-06}$ | LOC122960976 | | 13805563 | 13807827 | - | ? |
| NC | 2 | 17190000 | 17200000 | $4.4 \times 10^{-06}$ | LOC114976535 | CFA46 | 17191250 | 17235118 | cilia and flagella associated protein 46 | ? |
| NC | 3 | 2110000 | 2120000 | $5.3 \times 10^{-06}$ | LOC114950862<br>LOC114950864 | LIPR2<br>LIPR1 | 2085035<br>2119851 | 2154693<br>2131336 | pancreatic lipas× 10-related protein 2-like<br>inactive pancreatic lipas× 10-related protein 1-like | ?<br>+ |

| | | | | | | | | | | |
|---|---|---|---|---|---|---|---|---|---|---|
| CB | 10 | 13020000 | 13030000 | $7.7 \times 10^{-13}$ | LOC114976847 | MOXD1 | 13009143 | 13024262 | - | - |
| CB | 9 | 8360000 | 8370000 | $2.4 \times 10^{-11}$ | LOC114969816<br>LOC122962603 | SAM9L<br>CASP8 | 8366358<br>8366358 | 8390888<br>8390888 | -<br>- | ?<br>? |
| CB | 7 | 15650000 | 15660000 | $1.2 \times 10^{-10}$ | LOC114960731 | ETV6 | 15635634 | 15667132 | - | ? |
| CB | 5 | 16460000 | 16470000 | $8.6 \times 10^{-10}$ | LOC114960676<br>LOC114960677<br>LOC114960678 | OIT3<br>CNPY4<br>CNPY4 | 16457436<br>16467660<br>16464593 | 16464676<br>16470732<br>16467186 | -<br>protein canopy 4-like<br>protein canopy 4-like | ns<br>ns<br>- |
| CB | 7 | 16510000 | 16520000 | $7.9 \times 10^{-08}$ | LOC114962828<br>LOC114962857 | -<br>S39A9 | 16513740<br>16501551 | 16525662<br>16536323 | -<br>solute carrier family 39 member 9 | +<br>? |
| CB | 8 | 11840000 | 11850000 | $9.9 \times 10^{-08}$ | LOC114961241<br>LOC114962642 | M3K7<br>KATL1 | 11829134<br>11844812 | 11844799<br>11853718 | -<br>katanin p60 ATPas× 10-containing subunit A-like 1 | ?<br>+ |
| CB | 1 | 490000 | 500000 | $4.9 \times 10^{-07}$ | LOC114953063 | BRD2 | 488243 | 507891 | bromodomain-containing protein 3-like | ? |
| CB | 3 | 16760000 | 16770000 | $1.6 \times 10^{-06}$ | LOC114947479<br>LOC114966986 | MED9<br>SACS | 16759988<br>16763641 | 16763554<br>16813094 | mediator complex subunit 9<br>sacsin-like | ?<br>ns |
| CB | 1 | 13450000 | 13460000 | $3.9 \times 10^{-06}$ | LOC114964832 | ABCA2 | 13449644 | 13489806 | ATP binding cassette subfamily A member 2 | ? |
| C/N GBR | 4 | 18710000 | 18720000 | $1.1 \times 10^{-13}$ | LOC114971618 | RHG05 | 18707227 | 18741031 | rho GTPas× 10-activating protein 5-like | ? |
| C/N GBR | 3 | 7140000 | 7150000 | $4.7 \times 10^{-12}$ | LOC114963922 | | 7141725 | 7145082 | - | ns |
| C/N GBR | 4 | 16880000 | 16890000 | $5.0 \times 10^{-08}$ | LOC114967733 | TATD3 | 16886155 | 16898619 | putative deoxyribonuclease TATDN3 | + |

**Supplementary Table 7.** Comparison of experimental conditions and chlorophyll proxies between acute stress assays conducted on the GBR and NC populations. Experimental conditions in NC were closely matched to those in the GBR, including comparable temperature treatments, water flow, and light intensity.

| | **GBR** | **NC** |
|---|---|---|
| Target temperature treatments | MMM (control)<br>MMM+3 °C<br>MMM+6 °C<br>MMM+9 °C | MMM (control)<br>MMM+3 °C<br>MMM+6 °C<br>MMM+9 °C |
| Mean $\Delta T = \lvert \text{Target} - \text{Measured T°C} \rvert$ | 0.36 | 0.26 |
| Number of replicate tanks / treatments | | |
| Number of nubbins / L | 1.2 | 0.8 |
| Tank seawater daily turnover | 19.2× | 22× |
| Light intensity ($\mu mol$ photons $m^{-2}$. $s^{-1}$) | 300 | 250 |
| Light regime (day:night) | 11:13 | 11:13 |
| Water filtration | none | none |
| Chlorophyll proxy measurements | NDVI,[8] hyperspectral camera (Resonon, Pika XC2) | Red channel intensity,[9] RGB camera (Canon EOS700D with EF-S 18-200 mm f/3.5-5.6 IS lens) |

**Supplementary Table 8.** Summary of sample sizes and numbered of retained SNPs used for Genome Wide Association studies (GWAS) in *A*. cf. *spathulata*. The number of successfully genotyped and retained individuals after filtration of related individuals are shown. Phenotypes = number of individuals originally phenotyped, GWAS = number of individuals retained after removal of low-quality phenotypes.

| Dataset | Individuals ($r < 0.2$) | SNPs | Trait | Phenotypes | GWAS | N reefs |
| --- | --- | --- | --- | --- | --- | --- |
| C/N GBR | 624 | 2,027,852 | Chl ED25 | 530 | 502 | 10 |
| S GBR | 133 | 2,103,034 | Chl ED25 | 179 | 120 | 3 |
| NC | 157 | 3,707,542 | Chl ED25 | 182 | 117 | 8 |
| C/N GBR | 624 | 2,027,852 | MIG | 221 | 211 | 10 |
| C/N GBR | 624 | 2,027,852 | Mortality | 218 | 211 | 9 |
| All GBR | 757 | 1,741,053 | Chl ED25 | 709 | 622 | 13 |
| All populations | 914 | 1,699,912 | Chl ED25 | 891 | 739 | 21 |

**Supplementary Table 9.** Thermal predictors considered for genotype-environment association analyses. All thermal predictors were derived from satellite Sea Surface Temperature (SST) measurements obtained from CoralWatch v3.1 (daily, 5-km resolution, 1985 to collection date)[27]. mmm: maximum monthly mean, DHW: Degree Heating Weeks. Predictors in bold were retained in final analyses.

| Metric | Description | Rationale and references |
| --- | --- | --- |
| ***SSTmean*** | Average SST | Chronic temperature influences most aspects of coral fitness components including growth, survival and reproduction. |
| *SSTmmm* | Average SST of the warmer calendar month (1985-1990+1993 climatology) | Upper historical baseline used in routine bleaching alerts (MMM+1 °C) [27] |
| *SSTar* | Annual range of SST | Thermal variability can affect heat tolerance [28] |
| *SSTsd* | Standard devation of SST | Thermal variability can affect heat tolerance [28] |
| *SSTmax99*$^{th}$ | 99$^{th}$ percentile of monthly maximum SST | Extreme temperatures select for heat tolerance through bleaching and mortality |
| *SSTkurtosis* | Kurtosis of SST distribution | Thermal variability can affect coral heat tolerance [29] |
| *SSTskewness* | Skewness of SST distribution | Thermal variability can affect coral heat tolerance [29] |
| *SSTwarming* | Nonparametric effect size between the distribution of monthly temperature between decade 1985–1995 and 2013–2023 | Selective pressure may be higher at reefs experiencing higher warming rates[30] |
| *DHWmean* | Average DHW | Recurrent marine heatwaves select for coral heat tolerance [31] |
| *DHWsd* | Standard deviation of DHW | Recurrent marine heatwaves select for coral heat tolerance [31] |
| *DHW4freq* | Frequency of DHW > 4 | Level 1 alert of Coralwatch (widespread bleaching) |
| *DHW8freq* | Frequency of DHW > 8 | Level 2 alert of Coralwatch (widespread mortality) |
| ***DHWmax*** | Maximum DHW ever experienced | Extreme marine heatwaves induce coral bleaching and mortality [32] |

**Supplementary Table 10.** Summary of sample sizes and numbered of retained SNPs used for Genotype by environment association studies (GEAs) in *A*. cf. *spathulata*. The number of successfully genotyped and retained individuals after filtration of related individuals are shown as well as the number of genotypes used in the final models after exclusion of reefs with < 5 individuals. C/N GBR: central/northern GBR, S GBR: southern GBR, NC: New Caledonia.

| Dataset | Individuals ($r < 0.2$) | SNPs | Env variables | Genotypes GEA | N reefs |
| --- | --- | --- | --- | --- | --- |
| C/N GBR | 624 | 1,555,085 | SSTmean; DHWmax | 530 | 12 |
| CB | 133 | 1,868,721 | SSTmean; DHWmax | 179 | 5 |
| NC | 157 | 2,368,099 | SSTmean; DHWmax | 182 | 8 |

**Supplementary Table 11.** Correlation of heat tolerance traits with covariates considered in GWAS. For each covariate, its type (continuous, categorical) and range or levels are reported. For each population and heat tolerance trait, the percentage of variance ($R^2$) and associated $P$ value are reported for single-predictor models, together with the $P$ value for each covariate in a full model including all covariates simultaneously. Linear regression was used for continuous traits and logistic regression for the binary trait (Mortality), for which McFadden’s pseuro- $R^2$ is reported. The final column indicates whether each covariate was retained in the final GWAS model based on the significance of its association with the corresponding heat tolerance trait. C/N GBR: central/northern GBR, S GBR: southern GBR, NC: New Caledonia, Chl ED25: acute Chlorophyll ED25, MIG: *in situ* bleaching.

| Population | Trait | Covariate | Type | Range/Levels | $R^2$ | Single pred model $P$ value | Full model $P$ value | Retained in GWAS model ? |
|---|---|---|---|---|---|---|---|---|
| C/N GBR | Chl ED25 | Reef Site | Categorical | 12 | 0.247 | $< 1 \times 10^{-24}$ | $< 2 \times 10^{-16}$ | Y |
| C/N GBR | Chl ED25 | Symbiont PCs | Continuous | Unitless | 0.01 | 0.03 | 0.137 | Y |
| C/N GBR | Chl ED25 | DHW at time of sampling | Continuous | 2.3–4.7 | 0.06 | $1.3 \times 10^{-7}$ | - | N |
| C/N GBR | Chl ED25 | Colony depth | 0.5m interval | −0.9–5.3 | 0.008 | 0.05 | 0.104 | N |
| S GBR | Chl ED25 | Reef Site | Categorical | 3 | 0.004 | 0.79 | 0.8 | Y |
| S GBR | Chl ED25 | Symbiont PCs | Continuous | Unitless | 0.001 | 0.86 | 0.8 | Y |
| S GBR | Chl ED25 | DHW at time of sampling | Continuous | 0.3–0.47 | 0.003 | 0.538 | - | N |
| S GBR | Chl ED25 | Colony depth | 0.5m interval | −1.3–4.2 | 0.002 | 0.601 | 0.3 | N |
| NC | Chl ED25 | Reef Site | Categorical | 8 | 0.29 | $2.5 \times 10^{-6}$ | $2.6 \times 10^{-6}$ | Y |
| NC | Chl ED25 | Symbiont PCs | Continuous | Unitless | 0.09 | 0.006 | 0.21 | Y |
| NC | Chl ED25 | DHW at time of sampling | Continuous | 0 | - | - | - | N |
| NC | Chl ED25 | Colony depth | 0.5m interval | −0.5–5.5 | 0.007 | 0.37 | 0.62 | N |
| C/N GBR | MIG | Symbiont PCs | Continuous | Unitless | 0.14 | $1.5 \times 10^{-7}$ | $1.5 \times 10^{-8}$ | Y |
| C/N GBR | MIG | Depth | 0.5m interval | −0.9–4.7 | 0.09 | $4.8 \times 10^{-6}$ | $3.9 \times 10^{-8}$ | Y |
| C/N GBR | MIG | Maximum SST | Continuous | 30.04–30.65 | 0.002 | 0.5 | 0.09 | N |
| C/N GBR | MIG | Maximum DHW | Continuous | 4.3–7.3 | $<0.0001$ | 0.87 | 0.90 | N |
| C/N GBR | Mortality | Symbiont PCs | Continuous | Unitless | 0.04 | 0.003 | 0.20 | Y |
| C/N GBR | Mortality | Depth | 0.5m interval | −0.8–5.3 | 0.004 | 0.31 | 0.16 | Y |
| C/N GBR | Mortality | Maximum SST | Continuous | 30.09–30.65 | 0.06 | $9.5 \times 10^{-6}$ | $2.3 \times 10^{-5}$ | Y |
| C/N GBR | Mortality | Maximum DHW | Continuous | 5.75–8.3 | 0.01 | 0.08 | 0.009 | N |

### Supplementary References


1 Wray, N. R., Kemper, K. E., Hayes, B. J., Goddard, M. E. & Visscher, P. M. Complex trait prediction from genome data: contrasting EBV in livestock to PRS in humans: genomic prediction. *Genetics* **211**, 1131-1141 (2019).

2 Bulik-Sullivan, B. K. *et al.* LD Score regression distinguishes confounding from polygenicity in genome-wide association studies. *Nature genetics* **47**, 291-295 (2015).

3 Van der Auwera, G. A. & O'Connor, B. D. *Genomics in the cloud: using Docker, GATK, and WDL in Terra*. (O'Reilly Media, 2020).

4 Browning, B. L., Zhou, Y. & Browning, S. R. A one-penny imputed genome from next-generation reference panels. *The American Journal of Human Genetics* **103**, 338-348 (2018).

5 Hofmeister, R. J., Ribeiro, D. M., Rubinacci, S. & Delaneau, O. Accurate rare variant phasing of whole-genome and whole-exome sequencing data in the UK Biobank. *Nature genetics* **55**, 1243-1249 (2023).

6 Davies, R. W., Flint, J., Myers, S. & Mott, R. Rapid genotype imputation from sequence without reference panels. *Nature genetics* **48**, 965-969 (2016).

7 Topaloudis, A. *et al.* Benchmarking imputation accuracy in the presence or absence of a reference panel. *Molecular Biology and Evolution*, msag094 (2026).

8 Denis, H. *et al.* Thermal tolerance traits of individual corals are widely distributed across the Great Barrier Reef. *Proceedings B* **291**, 20240587 (2024).

9 Winters, G., Holzman, R., Blekhman, A., Beer, S. & Loya, Y. Photographic assessment of coral chlorophyll contents: Implications for ecophysiological studies and coral monitoring. *Journal of Experimental Marine Biology and Ecology* **380**, 25-35 (2009).

10 Ferrier-Pagès, C. *et al.* Summer autotrophy and winter heterotrophy in the temperate symbiotic coral *Cladocora caespitosa*. *Limnology and Oceanography* **56**, 1429-1438 (2011).

11 Jeffrey, S. t. & Humphrey, G. New spectrophotometric equations for determining chlorophylls a, b, c1 and c2 in higher plants, algae and natural phytoplankton. *Biochemie und physiologie der pflanzen* **167**, 191-194 (1975).

12 Naumann, M. S., Niggl, W., Laforsch, C., Glaser, C. & Wild, C. Coral surface area quantification–evaluation of established techniques by comparison with computer tomography. *Coral reefs* **28**, 109-117 (2009).

13 Voolstra, C. R. *et al.* Standardized short-term acute heat stress assays resolve historical differences in coral thermotolerance across microhabitat reef sites. *Global Change Biology* **26**, 4328-4343 (2020).

14 Evensen, N. R., Fine, M., Perna, G., Voolstra, C. R. & Barshis, D. J. Remarkably high and consistent tolerance of a Red Sea coral to acute and chronic thermal stress exposures. *Limnology and Oceanography* **66**, 1718-1729 (2021).

15 Evensen, N. R. *et al.* Empirically derived thermal thresholds of four coral species along the Red Sea using a portable and standardized experimental approach. *Coral Reefs* **41**, 239-252 (2022).

16 Lachs, L. *et al.* Choice of traits defines the scope for assisted evolution of corals under climate change. *Current Biology* (2026). https://doi.org/10.1016/j.cub.2026.03.055

17 Naugle, M. *et al.* Rapid heat stress assays predict survivors of coral bleaching. *Research Square*, Preprint at https://doi.org/10.21203/rs.21203.rs-7863661/v7863661 (2025).

18 Bates, D., Mächler, M., Bolker, B. & Walker, S. Fitting linear mixed-effects models using lme4. *ArXiv* Preprint at https://doi.org/10.48550/arXiv.41406.45823 (2014).

19 van Oppen, M. J., Palstra, F. P., Piquet, A. M.-T. & Miller, D. J. Patterns of coral–dinoflagellate associations in *Acropora*: significance of local availability and physiology of *Symbiodinium* strains and host–symbiont selectivity. *Proceedings of the Royal Society of London. Series B: Biological Sciences* **268**, 1759-1767 (2001).

20 Gomez-Campo, K. & Baums, I. B. Fitted $F_v/F_m$ temperature response curves: applying lessons from plant ecophysiology to acute thermal stress experiments in coral holobionts. *Coral Reefs*, 1-8 (2024).

21 Booker, T. R., Yeaman, S., Whiting, J. R. & Whitlock, M. C. The WZA: A window-based method for characterizing genotype–environment associations. *Molecular Ecology Resources* **24**, e13768 (2024).

22 Fuller, Z. L. *et al.* Population genetics of the coral *Acropora millepora*: Toward genomic prediction of bleaching. *Science* **369** (2020).

23 Fifer, J. E. *et al.* Rapid Evolution in a Coral Population Following a Mass Mortality Event. *Evolutionary Applications* **19**, e70198 (2026).

24 Xiao, R. & Boehnke, M. Quantifying and correcting for the winner's curse in genetic association studies. *Genetic Epidemiology: The Official Publication of the International Genetic Epidemiology Society* **33**, 453-462 (2009).

25 Denis, H. *et al.* Contrasting population structures of reef-building corals and their algal symbionts inform adaptive potential across the western Pacific. *Current Biology* (2026).

26 Dixon, G., Abbott, E. & Matz, M. Meta-analysis of the coral environmental stress response: *Acropora* corals show opposing responses depending on stress intensity. *Molecular Ecology* **29**, 2855-2870 (2020).

27 Liu, G., Strong, A. E. & Skirving, W. Remote sensing of sea surface temperatures during 2002 Barrier Reef coral bleaching. *Eos, Transactions American Geophysical Union* **84**, 137-141 (2003).

28 Schoepf, V., Sanderson, H. & Larcombe, E. Coral heat tolerance under variable temperatures: Effects of different variability regimes and past environmental history vs. current exposure. *Limnology and Oceanography* **67**, 404-418 (2021).

29 Zinke, J. *et al.* Gradients of disturbance and environmental conditions shape coral community structure for south-eastern Indian Ocean reefs. *Diversity and Distributions* **24**, 605-620 (2018).

30 Whiting, J. R. *et al.* The genetic architecture of repeated local adaptation to climate in distantly related plants. *Nature ecology & evolution*, 1-15 (2024).

31 Selmoni, O., Cleves, P. A. & Exposito-Alonso, M. Global coral genomic vulnerability explains recent reef losses. *Nature Communications* (2025).

32 McClanahan, T. R. *et al.* Temperature patterns and mechanisms influencing coral bleaching during the 2016 El Niño. *Nature Climate Change* **9**, 845-851 (2019).
